# SPACE to Grow: Introducing a Class Series for Biomedical PhD Students to Explore the Social Side of Science

**DOI:** 10.64898/2026.12.29.777317

**Authors:** Micah R. Hysong, Dana S. Lim, Andrea Suria, Athena Owirodu, Miara Bailey-Hall, J.P. Flores, Margaret Palmer, David A. McDonald, Nikea Pittman

**Affiliations:** Department of Genetics, University of North Carolina at Chapel Hill, Chapel Hill, NC, USA; Department of Biochemistry and Biophysics, University of North Carolina at Chapel Hill, Chapel Hill, NC, USA; Department of Biological Sciences, Ohio Wesleyan University, Delaware, OH; Department of Sociology, University of North Carolina at Chapel Hill, Chapel Hill, NC, USA; Department of Sociology and Anthropology, North Carolina State University, Raleigh, NC, USA; Curriculum in Bioinformatics and Computational Biology, University of North Carolina at Chapel Hill, Chapel Hill, NC, USA; Office of Biomedical Science Training & Research, School of Medicine, University of North Carolina at Chapel Hill, Chapel Hill, NC, USA; Currently at Department of Biology, University of North Carolina at Chapel Hill, Chapel Hill, NC, USA

## Abstract

**Purpose:** In biomedical and biochemistry PhD education, scientists are reenvisioning training to build student-centered classrooms that integrate humanities. Within a seminar course for first-year PhD students, we introduced new topics on intersections between social identity, disparities in health, and disparities in STEM training. Using the Design-Based Research framework, two class sessions were developed between 2020 – 2026. The class, Scientists Practicing Awareness, Conversation, and Engagement (SPACE), is a literature-focused curriculum for graduate students to analyze data from publications related to racial inequities in STEM research and careers.

**Methods:** First-year graduate students (n= 448) enrolled at an R1 institution in the southeastern U.S. participated over six cohorts. Student learning outcomes were measured using Likert-scale survey questions that self-assessed changes in knowledge, interests, and practice, as well as a three-question quiz. Likert-scale survey responses were evaluated using ordinal mixed-effects models. Interactions between changes in learning outcomes and demographic variables were also evaluated. Thematic analysis was applied to interpret open-ended survey questions.

**Results:** We developed a new set of learning materials that were iteratively revised and updated to integrate student voices in the design process. Students’ self-reported significant improvement in understanding the definition of race as a social construct, and increased awareness about how identities and backgrounds can shape experiences in STEM. Students also reported greater confidence in their ability to facilitate STEM training and work environments where everyone can thrive. No differences were found between demographic groups, suggesting significant learning regardless of students’ identities or backgrounds.

**Conclusion:** This is a novel contribution that provides multiple approaches to help PhD students learn about how topics of identity are relevant to their research and development as scientists. We describe guiding principles for practitioners to consider when designing similar learning modules adapted to their local context.

**Teaser text:** To prepare for future roles as scientific leaders, STEM PhD students should understand the social systems shaping how research is conducted and translated to human lives. We created class sessions for first-year PhD students on these topics that emphasize active learning and examining peer-reviewed research papers. Here, we share multiple approaches used, all of which resulted in significant learning.

---

Biomedical PhD students are among the next generation of researchers, educators, and leaders who will shape the future of science, technology, engineering, math, and medicine (STEMM). However, trainees can have highly divergent experiences and outcomes in academia in ways connected to their backgrounds and social demographic groups, such as socioeconomic status^1^, gender identity and sexual orientation^2,3^, citizenship status^4,5^, religion/spirituality ^6,7^, race/ethnicity ^8,9^, and many others. Trainees are strongly interested in discussing their identities with faculty mentors, but their mentors may be more reluctant^10^. Indeed, avoiding (potentially uncomfortable) discussions about social identity can reinforce the status quo, such as colorblind racial ideologies^11,12^.

Graduate curricula rarely include content about the social systems that shape how biomedical research is conducted, such as its impact in study design and data interpretation. As highlighted by recent consensus reports from the National Academies of Sciences, Engineering, and Medicine (NASEM)^13,14^, the improper or uncritical use of race as a proxy for genetic variables can lead to flawed scientific conclusions and perpetuate systemic health disparities ^13^. However, most science classrooms at the undergraduate and graduate levels do not discuss these intersections between science and society, including how they impact career outcomes for students enrolled in STEMM training programs ^15,16^. Recent federal, state, and institutional policy changes have further stifled opportunities for learning and dialogue around these topics^17^.

To respond to this educational need, we developed SPACE (Scientists Practicing Awareness, Conversation, and Engagement), a short series embedded in a first-year seminar for biomedical PhD students. The curriculum alternates between didactic and active learning to engage students in critical reading, discussion, and reflection to examine best practices in biomedical research and STEMM training programs. In the first module of the current version, students explore the use of race and genetic ancestry in biomedical research following the recently established NASEM recommendations^13^. The second module expands these principles by exploring scientific literature regarding professional development outcomes, disparities in training programs, and effective mentorship structures across diverse demographic identities.

After launching this curriculum in 2020, we have adapted it to the ever-changing intersection of institutional settings, student feedback, and the sociopolitical climate. We followed a Design-Based Research (DBR) framework, which utilizes four main phases: problem identification, design of instructional tools, classroom testing with iterative revision, and reflection to develop broad design principles (reviewed in ^18^). Through this framework, we addressed the following questions: 1) How can a graduate-level course increase awareness of how social identities shape biomedical research practices and STEMM training? 2) How can a curriculum evolve over time while still achieving educational goals? To this end, we continuously refined our curriculum over 6 years and 6 cohorts, while incorporating observational feedback with each iteration. For example, through student input and co-design, an additional module called Research By All For All (RBAFA), was added to expand the social identities discussed. While many DBR studies in STEM settings follow a small number of iterations and focus on K-12 or undergraduate level education^19^, we documented iterative course design and learning outcomes over a longer period of time, and at the graduate level.

In this report, we document the design process, share our course materials, and demonstrate its effectiveness using student surveys. Across all six iterations, students reported significant gains in their understanding of race as a social construct, the appropriate use of race and genetic ancestry in biomedical research, and the ways social identities influence experiences in STEMM training. We further discuss the programmatic and logistical differences between iterative approaches, so that practitioners can select which method may be most successful in their local context.

## Methods

### I. Educational context

Participants were first-year graduate students enrolled in an umbrella biomedical sciences PhD program at a public, research-intensive (R1), predominantly white institution (PWI) in the Southern United States. The new classes were implemented during 2-3 class meetings in the year-long First Year Group (FYG) seminar course. FYG was required for all incoming PhD students entering the umbrella program and was designed to support students as they developed mentoring relationships, navigated academic research environments, and built skills in research ethics (Responsible Conduct of Research, RCR) and science communication. Each FYG was composed of approximately 16 students with each section supported by about 6 peer mentors (PhD students beyond their first year) and 4 faculty. FYG was graded on a modified pass-fail scale based on attendance; students were permitted up to two absences per semester, and only the RCR classes were required. Except for the first implementation, class sessions were held in person during the second semester in combined groups of 30-60 students. The first implementation in 2020 occurred in individual FYGs across both semesters via online meetings. This study was deemed exempt by the institutional review board at the University of North Carolina at Chapel Hill (protocol #20-2138).

### II. Design Based Research

Our research approach followed the four phases of the design-based research framework^18,20^: problem identification, solution design, iterative testing, and reflection.

#### Problem identification

A self-organized group of postdoctoral fellows in biomedical sciences examined their experiences as recent PhD graduates in cell biology, genetics, microbiology, biochemistry, biology, and immunology training programs. After a literature search, they identified a lack of curricular materials for PhD-level science courses to teach about race and disparities related to basic science training. This gap was also observed by directors in the umbrella PhD program’s graduate education office.

#### Design of solutions

Biomedical postdoctoral fellows with 1-3 years of pedagogical training collaborated to design three class sessions. They applied backwards design^21^ to define learning objectives, select reading material, and develop a facilitation guide to support in-class discussion. The curriculum was designed using a student-centered approach^22^ emphasizing active learning^23^, which has been shown to be effective in other related learning environments^24^. Materials were prepared in a way for students to interact with and evaluate evidence from empirical studies.

Newly developed course materials were reviewed and approved by the graduate program director, who also recruited internal and external facilitators to deliver course content (Supplementary Table 1). In later years, the course materials were adapted to vary between two or three class sessions and adjusted to fit evolving administrative needs.

#### Iterative testing and course revisions

Course design began during the summer of 2020 and continued in the fall semester, leading up to delivery of the first two class sessions. Student feedback was collected in several forms. 1) The graduate program director encouraged students to share their insights through email. 2) After completion of Module 2, enrolled students organized a student-led focus group. 3) Free-text survey responses were collected from faculty facilitators and student peer mentors who also participated in class. Together, these qualitative data were reviewed to guide course revisions. In later years, student experiences were additionally assessed through classroom observations (by course designers or biomedical trainees), focus groups guided by research questions from course designers, and a cursory review of self-reflection responses submitted by students after class (Supplementary Table 2). Although analysis of qualitative data is ongoing, preliminary results were reviewed each fall and summer to guide curricular updates for the upcoming spring semester. This is separate from the learning evaluation tools developed (pre- / post-surveys), the results of which are presented in this study.

#### Reflection and production of design principles

Iterative course design was completed over six years (Figure 1A). Yearly survey data were collected to evaluate the impact on student learning. Over time, the curriculum was refined through collaboration with student co-designers, invited speakers or discussion facilitators, and updates to the learning activities. In the fourth iteration, the program director was approached by PhD students who completed the SPACE modules and proposed an additional student-led module, Research By All For All (RBAFA), to extend the discussions from race/ethnicity to additional social identities. The current course consists of two 90-minute modules, which integrates previous SPACE and RBAFA content.

**Figure 1.**
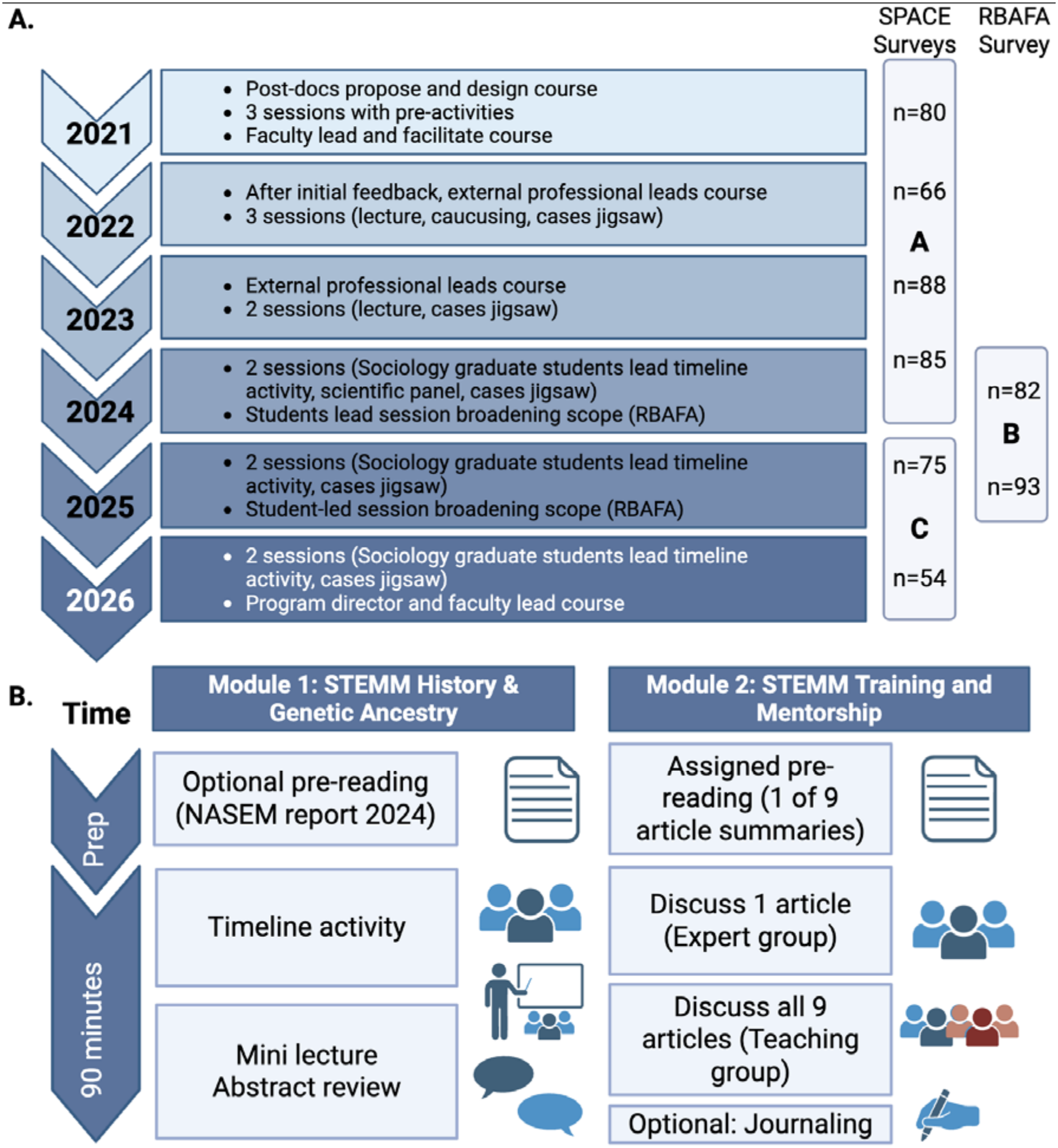
Development of a Short Course on Race in Biology and Biomedical Science. **A) Summary of SPACE iterative course design.** From left to right: SPACE modules were iteratively revised each year following student and facilitator feedback, summaries of major changes and activities each year, including the final curriculum that integrates SPACE and RBAFA learning activities. Indication of corresponding survey and n = sample size of matched pre- and post-pairs for each year. **B) Depiction of the most recent iteration of SPACE module design.** Module 1 focused on the use of race, ethnicity, and genetic ancestry in biomedical research, first through a timeline activity of relevant historical events, and then through a mini-lecture and analysis of published abstracts. Module 2 built on that foundation by asking students to read articles about how social identities and structural inequalities can impact academic environments or career outcomes and then engage in a jigsaw discussion of the articles with two different groups. **Alt text:** Part A is a concept map showing each year (2021-2026) of course design. Next to each year is a section listing 2-3 bullet points describing actions completed that year. 2021: postdocs propose and design course; 3 sessions with pre-activities; faculty lead and facilitate course. 2022: after initial feedback, external professional leads course; 3 sessions (lecture, caucusing, cases jigsaw). 2023: External professional leads course; 2 sessions (lecture, cases jigsaw). 2024: 2 sessions (Sociology graduate students lead timeline activity, scientific panel, cases jigsaw); students lead session broadening scope (RBAFA). 2025: 2 sessions (Sociology graduate students lead timeline activity, cases jigsaw; student-led session broadening scope (RBAFA). 2026: 2 sessions (Sociology graduate students lead timeline activity, cases jigsaw); program director and faculty lead course. The right side is labeled to show which survey tool was implemented and number of participants (n) for each year. Survey A: 2021 (n=80), 2022 (n=66), 2023 (n=88), 2024 (n =85). Survey B: 2024 (n=82), 2025 (n=93). Survey C: 2025 (n=75), 2026 (n=54). Part B is a concept map summarizing the course structure. Module 1: STEMM History & Genetic Ancestry includes the following: Prep = optional pre-reading (NASEM report 2024). 90 minutes = timeline activity + mini lecture + abstract review. Module 2: STEMM Training and Mentorship includes the following: Prep = assigned pre-reading (1 of 9 article summaries). 90 minutes = discuss 1 article (expert group) + discuss all 9 articles (teaching group) + Optional journaling activity.

### III. Assessment Design

An invitation to complete each survey was distributed via email and responses were collected using the online Qualtrics survey tool. Surveys contained 9 to 12 Likert-scale questions and a limited number of open-ended questions. PhD students enrolled in the FYG seminar course completed surveys at strategic points in the semester: up to 1 week before attending SPACE Module 1 (pre-survey), up to 1 week after attending the final SPACE module offered (post-survey), or an independent post-survey assessing RBAFA only. All Likert-scale questions are listed in Supplementary Table 3, along with a description of how each survey varied by year, response options, and whether statistical analysis required reverse coding. Overall, there were three surveys utilized (A, B, or C, described below).

#### Survey A: Initial four years of SPACE (2021 – 2024)

Using a 5-point Likert-scale (strongly agree to strongly disagree), survey items were designed to measure change in knowledge as a result of course participation. Following the first year, minor revisions were applied to update language in 8 out of 12 Likert-scale questions.

#### Survey B: Independent RBAFA assessment (2024-2025)

It used a retrospective design to minimize sample size loss during follow-up and to avoid response-shift bias^25,26^. Students completed a single post-module survey directly after class to compare their knowledge/skills before and after participating in RBAFA. Questions assessed learning outcomes related to knowledge and competency, with responses recorded on a 5-point Likert scale (not knowledgeable at all to extremely knowledgeable; or none to very high).

#### Survey C: Revised version of Survey A (2025-2026)

To assess recently revised learning objectives, an updated survey was developed. At this time, Survey A was no longer used. Questions were designed to measure students’ interest level, change in knowledge, and change in practice. Multiple-choice quiz questions were included at the end of each survey to assess students’ understanding of the definition of race in biology and representation in STEM. In 2026, 5 out of 11 questions were revised for language.

#### Qualitative measurements

This project evaluated one open-ended question from each survey. This included “*What, if anything, have you taken away from this mini-course on [course name]?*” in Survey A (2022-24) or a slightly different version in 2021 that asked for “top three takeaways.” In Survey B, the question was “What was the most useful or interesting part of today’s class for you?” Alternatively, Survey C included one free-text response opportunity, where students could explain their choice to a previous multiple-choice question: “Do you feel that topics on race in biology should be discussed during STEM graduate training? Please explain more.”

### IV. Cohort demographics

Demographic data were collected at matriculation and connected to completed SPACE surveys before being de-identified for analysis. Although these data do not perfectly align with RBAFA participants who completed Survey B, both samples were drawn from the same classes for 2024 and 2025 and are therefore broadly comparable, with differences reflecting variation in survey completion. Demographic variables included citizenship status (Non-Resident Alien, U.S. citizen, U.S. permanent resident); Latinx ethnicity (yes/no); race (American Indian or Alaska Native, Asian (AIAN), Black or African American, Middle Eastern or North African (MENA), Two or more races, White); underrepresented racial/ethnic minority (URM) status; gender (male/female); Sexual Orientation, Gender Identity, and Expression Minority status (SOGIE minority; yes/no). MENA was added to the race variable beginning in the 2025 data collection and therefore was not available as an option in Survey A. URM was defined in the context of biomedical PhD programs as any race other than White or Asian for US citizen or permanent resident students, in accordance with historic definitions from the National Institutes of Health. While the gender variable was restricted to a binary male/female classification, the SOGIE minority measure captured individuals who identified outside of binary gender.

### V. Statistical Analyses

#### Likert-Scale Responses

Cumulative link mixed models (ordinal mixed-effects models) were used to evaluate changes in students’ self-evaluated achievement of learning objectives, as reported in pre- and post-surveys^27^. For Survey A, models included random intercepts for student and year. For Surveys B and C, year was included as a fixed effect due to the limited number of time points. Under this framework, each student was included twice, once for either pre- or post-survey response.

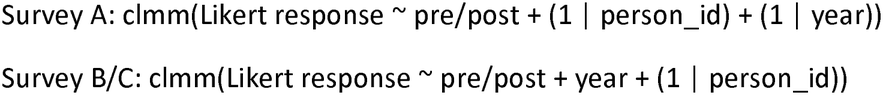

Model coefficients were exponentiated to present effect sizes as odds ratios, where odds indicate the likelihood a student would be in a higher response group after the class. Multiple testing was addressed using the Benjamini–Hochberg false discovery rate (FDR) procedure. For Survey A, heterogeneity in responses across years was evaluated using an interaction term with FDR correction for multiple testing. A comparable analysis was not performed for the other surveys due to the limited number of years available.

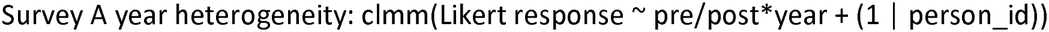

#### Demographic differences in Likert-Scale Responses

Ordinal mixed-effects models were also used to evaluate demographic differences in changes in learning objective outcomes for Survey A and Survey C; however, demographic data were not available for Survey B. Random intercepts were included for student and year, with a fixed effect for year for Survey C. Interaction terms were added for the following demographic variables: citizenship, self-identified race, Latinx identity, URM status, gender, and SOGIE minority status. For self-identified race, AIAN and MENA categories were excluded due to insufficient sample sizes leading to model convergence issues. The largest groups were used as reference categories (citizenship: U.S. citizens; self-identified race: White; Latinx: No; URM: No; gender: Female; SOGIE minority: No). FDR correction was again applied to account for multiple testing across demographic variable and question pairs (108 pairs for Survey A; 81 for Survey C). For demographic variables, main effects indicate group differences while interaction terms indicate differences in group response to the class.

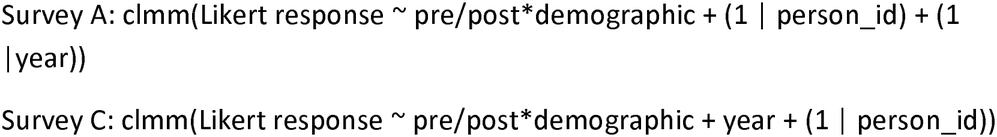

#### Quiz responses

McNemar’s test was used to assess changes in Survey C quiz responses before and after class. The paired test compares the number of students who changed from an incorrect response to a correct response with the number who changed from a correct response to an incorrect response. Students whose responses did not change do not provide any information about the intervention.

### VI. Thematic Analysis

#### Codebook Development and Coding

Surveys A and B also included anonymous free-text responses, which were analyzed for each survey individually. An existing codebook built from previous inductive analysis of 2023 focus group data was used as a starting point. From here, deductive codes were added based on literature review of frameworks in Student Motivation and Fink’s Taxonomy of Significant Learning^28,29,30,31^. This adapted codebook was used to code a subset representing 10% of all free-text responses from SPACE 2021-2024 and RBAFA 2024-2025 post-surveys or student journaling responses (self-reflection) after Modules 1 and 2 in 2021-2024. As a result, a draft codebook was developed that included new inductive codes inspired by initial coding. This draft codebook was applied to code all submitted free-text responses from Surveys A and B.

At each stage, coding was completed by one researcher, using MAXQDA data analysis software. Final codebook development (i.e. addition or removal of codes, revision of definitions) utilized incorporation of feedback from a team of 3 additional researchers. This led to the development of a final codebook that was then applied during a second (final) round of coding across all student responses from Surveys A and B. The final codebook is available in Table 1. It contains 9 parent codes (General, Experience, Social, STEM Environment, Course Impact, Motivation, Task Value, Fink’s Taxonomy, and Miscellaneous). These are organized into a code system where each parent code contains up to 10 additional subcodes.

**Table 1.** Final codebook developed from Thematic Analysis.

| **Parent code** | **Subcode** | **Code Definition** |
|---|---|---|
| **General** | Positive | Student expresses favorable or pleasing sentiments about the course or their learning experience |
| *These codes detail any overarching feedback or expectations related to the function, or summative experiences one’s had because of participation in the course.* | Negative | Student expresses adverse or disagreeable sentiments about the course or their learning experience |
|  | Recommend | Student expresses sentiments about suggested changes or updates that they would like to see in future versions of the course. |
|  | Course goal | Student attempts to explain the goals of SPACE or RBAFA (i.e. what they believe the course was designed to accomplish) |
|  | Expectation | Any comments of student's hopes or beliefs about what they might learn in the course |
|  | Memorable | Comments where the student recalls a specific memory from their time in class or while completing any related assignments. These experiences may range from positive, neutral, or negative. |
|  | Limitations | Comments on the limitations of the curriculum due to external factors. |
| **Personal Experience** | Learning env | Any comments related to procedures or guidelines during SPACE/RBAFA program that influenced an inclusive and safe learning environment. This can include explanations of their physical or emotional state during the course, any effects of the material's content on the student or the class environment in a positive, neutral, or negative way. |
| *These codes describe or detail any feedback about the participant's observations in the classroom setting.* | Peers | References to their feelings or emotional well-being due to interactions between the student and their peers on campus at UNC-Chapel Hill or elsewhere. This can include references in a positive (comforting), neutral, or negative (distress) way. |
|  | Facilitator | References to the student’s evaluation of individuals in charge of lecturing or leading class during the SPACE or RBAFA modules. |
|  | Article | Any mention of the case studies or articles that were utilized in class. Student may refer to the titles of a specific article or give a short summary that they can recall. |
|  | Activity | Any mention of the group activities used during class. |
|  | Competency | Student references a specific analogy, example, or skill they gained from the curriculum. |
| **Social** | Define race | Student shows ability to distinguish between race, ethnicity, and genetic similarity in biology. This may include recognition of race as a social construct. |
| *This group of codes may reflect the ways students make sense of or see the world through the lens of identity, social impact, or equality.* | Racism | Student defines racism and/or its impacts in their own words. This may include distinguishing between individual and systemic racism; for example, how it manifests in individual behavior (microaggressions, stereotyping, tokenizing) versus institutional mechanisms that produce racial inequality. |
|  | Race in science | Student describes how race may be incorporated as a variable or interpretive lens in scientific studies, historically or currently. This may include potential consequences of this practice and analysis of contexts in which considering race is or is not appropriate. |
|  | Resource | Any comments on where to locally find available materials, organizations, or persons equipped with necessary information regarding practices that help support individuals with social differences. |
|  | Origins | Any comments related to the legacies of the complex historical practices, beliefs, or policies that facilitate present-day inequalities related to social identity. |
|  | Diversity | Any comments that reflect an opinion on having people from diverse identities (e.g. racial, ethnic, gender, socioeconomic, ability, etc.) present in STEM or other spaces in society. |
|  | Miscellaneous | Any comments pertaining to social frameworks that do not fit directly into the above definitions. |
| **STEM Environment** | Sci Environ | Any comments related to the conditions that scientists experience in carrying out their work. May focus on institutional experiences, individual, or secondhand narratives. This includes any general commentary on racism existing in the scientific field or academia. |
| *These sets of codes detail the social conditions and surroundings that STEM scientists contend with in today’s cultural context.* | Acad Issues | Any examples that discuss overt or subtle actions (which may not be explicitly acknowledged) which contribute to maintaining social inequalities in the STEM academic environment. |
|  | Acad Solutions | Any examples that discuss overt or subtle actions (which may not be explicitly acknowledged) which contribute to helping alleviate social inequalities in the STEM academic environment. |
| **Course Impact** | Identity awareness | References to how students recognize, identify, or understand themselves or others as individuals with intersectional identities (race, gender, sexuality, social class, ethnicity, citizenship status, disability status). Statements may refer to how a student relates to or reflects upon their experiences in the academic environment. This could also relate to how these identities have played a role in their science training experience (before or during graduate school). |
| *These sets of codes detail how the SPACE/RBAFA class and coursework have shaped or affected the student’s perceptions towards self and others, or pertaining to actions taken on the University campus.* | Passive awareness | Statements that reflect a broad or surface-level awareness of ideals or trends around social issues, anti-racism, or equity using generalized language ("we," "people," "everyone") without connecting the insight to the student's own experience or identity (Personal Growth) or stated future intentions (Action). |
|  | Personal growth | References that gauge the student’s newfound consciousness and/or abilities to empathize with others developed through participating in the course. |
|  | Realization | Student notes parts of curriculum that provided information that was new or surprising to them. |
|  | Roles | Student’s description of any role or social position held at the UNC-Chapel Hill campus has the capacity to affect the culture or influence another individual. |
|  | Integrate | Student’s ideas about incorporating, coordinating, or bringing policies, practices, and/or beliefs discussed during the course to facilitate change in their current roles at the UNC-Chapel Hill campus. |
|  | Campus convo | Comments on how the course modules impacted (or not) a student discussing the same topic(s) in other venues on campus (i.e. their lab, another class) |
|  | Action | Student describes actions (hopes, plans, intent to discuss) that would progress inclusion and/or improvements in STEM or society more broadly. They may or may not specify which parts of the course helped them to learn that. |
|  | Gap | Student identifies an area on campus or in society that requires further growth or knowledge. |
|  | Representation | Student references representation of scientists of all identities and/or its impact in the course curriculum or in STEM. |
| **Motivation** | Intrinsic | Student expresses importance of activity based on their personal identity. Example: They might mention that it was done “for their own sake" |
| *These codes assess sources of motivation or lack thereof during and after the course.* | Extrinsic | Student describes reacting to or being driven by an outside influence (i.e. a reward, punishment, or person). Example: May describe other people's opinions or approval |
|  | Amotivation | Student describes lack of usefulness, value, or interest. May express lack of competence or low self-esteem. Example: “I didn’t feel like what we were learning mattered.” |
| **Task Value** | Enjoyment | Student describes the curriculum as fun, interesting, or rewarding. May express excitement or inherent satisfaction. Example: “the timeline activity was so interesting and eye-opening.” |
| *These codes will reflect student assessment of the value of the curriculum.* | Utility value | Student describes how the curriculum connects to a future goal. Example: “I’ll be able to use this knowledge in future to check that I do not make broad or harmful generalizations in my research conclusions.” |
|  | Purpose | Student describes a benefit or connection between an aspect of the curriculum (i.e. case study discussions) and an outcome (i.e. learning, understanding). Example: “being able to go in-depth into case studies helped me connect the history we learned about last week with how it currently impacts myself and my peers in academia today.” |
| **Fink's Taxonomy of Significant Learning** | Foundational Knowledge | Student recounts or demonstrates knowledge of information or concepts from the curriculum, which may include something they did not previously know or understand. |
| *These codes are based on Fink’s Taxonomy of Significant Learning.* | Application | Student describes using knowledge from the course in a real or hypothetical situation. For example, applying a new way of thinking or putting a new skill into practice. |
|  | Integration | Student makes an explicit connection between the curriculum and another experience, idea, or aspect of the world. |
|  | Human Dimension | Student reflects on something they learned about themselves (e.g. identity, biases) or about how to better understand or empathize with other people. |
|  | Caring | Student notes a shift in their interest, attitude, or motivation as a result of the course. |
|  | Learning to Learn | Student reflects on their own learning process. For example, their approach to the course content or how they plan to continue learning after this experience. |
| **Miscellaneous** | Key word | A code to mark any one-word answers that could still be informative. In this context, this may be a student who responds to a question with just a key word or phrase (e.g. "Anti-racism"). |
|  | Unclear | Comments that are not able to be easily interpreted and thus coded. |

#### Figure and Table Preparation

To represent the qualitative results, visuals were prepared as follows. Code frequencies from text segments were analyzed in MAXQDA. The Code Frequencies tool was utilized to prepare data for export prior to preparing bar graphs for Surveys A and B. Bar graphs represent the number of times each code was assigned to an individual text segment, rather than the number of student responses in which each code appeared. All occurrences of Fink’s Taxonomy codes were excluded from the bar graphs. For Survey C, student responses are represented using a word cloud built with MAXDictio Word Combinations tool in MAXQDA. The length was set to 2- or 3 -word phrases that occur ≥ 3 times in the data. To identify where different codes overlap with Fink’s Taxonomy of Significant Learning, the Code Relations Browser tool in MAXQDA was utilized to track code frequency.

## Results

### Course Iteration and Final Modules

SPACE was implemented and revised over a period of six years starting in 2021 (Figure 1A). Initially, biomedical science faculty facilitated the modules; feedback from these faculty and the first-year students recommended hiring external professionals to lead the conversations, which was the format for 2022-2023. While these presenters provided strong knowledge, students recommended fewer lectures and more opportunities for discussion on these challenging topics. Additionally, the costs for external presenters became financially unsustainable. In 2024-2025, a stronger active learning approach was utilized in which students examined timelines of historical events related to race/ethnicity in science (facilitated by sociology PhD students), and biomedical faculty with relevant research expertise were recruited for a panel discussion. Also in 2024-2025, students who had previously completed the course approached the program directors to create and deliver an additional module, RBAFA, which extended the conversations initially focused on race/ethnicity to other social identities. The SPACE modules were lightly modified in 2025 and further adjusted in 2026 due to changes in federal, state, and institutional policies. During this time, recruiting faculty with relevant expertise to participate in the course became more difficult, so the modules were primarily led by program directors (faculty and staff). Finally, RBAFA content was integrated into the previous SPACE modules. Supplementary Table 2 describes these design cycles in more detail. The most recent SPACE curriculum (a short-course series) was organized into two 90-minute modules (Figure 1B).

In Module 1, students completed a Timeline Activity based on theories of connectivism^32^. Small groups of 5-6 worked together to arrange a list of historical events in chronological order, first working from memory and then utilizing online resources. Each group received a set of events related to a certain theme (i.e. advances in STEMM, local history). The correct order of events was later revealed in a class discussion integrating the relevance of each event across disciplines. The second half of class began with a mini-lecture introducing the NASEM guidelines on the use of race, ethnicity, and genetic ancestry in biomedical research^13,14^. Students then applied this information by reviewing and critiquing abstracts from recently published studies that used race, ethnicity, or genetic ancestry to delineate study populations.

Module 2 built on the previous discussion to explore how social identities and structural inequalities impact academic learning and working environments. Summaries of nine relevant published articles were provided as pre-class reading with accompanying discussion questions. In class, students participated in jigsaw groups^33^. Discussion alternated between an initial expert group (all group members read the same article), while later switching to a new teaching group (comprised of one student from each of the previous groups). In this teaching group, each student described their article to the rest of the group, and then the group made observations connecting the various research articles presented. Facilitators led a final whole-class discussion of their observations and opportunities for them to take active steps during their graduate studies. The materials from these modules are available in Appendix 1 for instructors interested in adapting it to use in their classrooms.

### Participant Demographics

A total of 448 students participated in the course and completed pre- and post-surveys for SPACE, representing a mean matched response rate of 75.8% (Supplementary Table 4). Across six iterations, 17.6% of participants identified as underrepresented racial/ethnic minorities (URM), defined as any US citizen or permanent resident with a race other than White or Asian; 10.3% identified as Latinx; 8.9% as Black or African American; 4.7% as two or more races; and less than 1% each as American Indian or Alaska Native (AIAN) or Middle Eastern or North African (MENA) (Supplementary Table 5). Most participants were female (66.3%), and 28.3% identified as a minoritized sexual orientation, gender identity or expression (SOGIE minority). Most of the sample were U.S. citizens (76.3%), while 14.1% were non-resident aliens, and 8.3% were U.S. permanent residents.

### Awareness of Racial Identity in STEM and Institutional Support Structures

For Survey A, pre-/post-surveys were administered to a total of 319 students participating in SPACE (2021 – 2024). Supplementary Figure 1 shows the full response distributions before and after the class. To evaluate whether students’ responses changed after the course, we used statistical models designed for Likert-scale questions (ordinal mixed-effects models) while accounting for repeated responses from the same students, multiple years of course administration, and correcting for multiple comparisons across 12 questions. We found significant improvements in student knowledge and awareness for 10 of the 12 questions (Figure 2A; Supplementary Table 6). All significant changes were in the expected direction, with students reporting greater awareness of concepts and resources aligned with SPACE learning objectives after completing the course. The largest improvements were observed for two questions: “I am aware of tools/strategies to promote increased diversity in the scientific workplace” and “I am well-informed about the definition of race as a social construct.” For both questions, students were nearly four times more likely after the course to report responses reflecting stronger alignment with the learning objectives. Six additional questions showed similarly meaningful improvements, with students more than twice as likely after the course to provide responses indicating increased awareness or understanding. For the remaining questions, participation in SPACE did not result in significant changes. This included “In my graduate program, enrolled students represent diverse backgrounds that are proportional to the U.S. population” and "Discussions surrounding racism in science should be part of graduate training."

**Figure 2:**
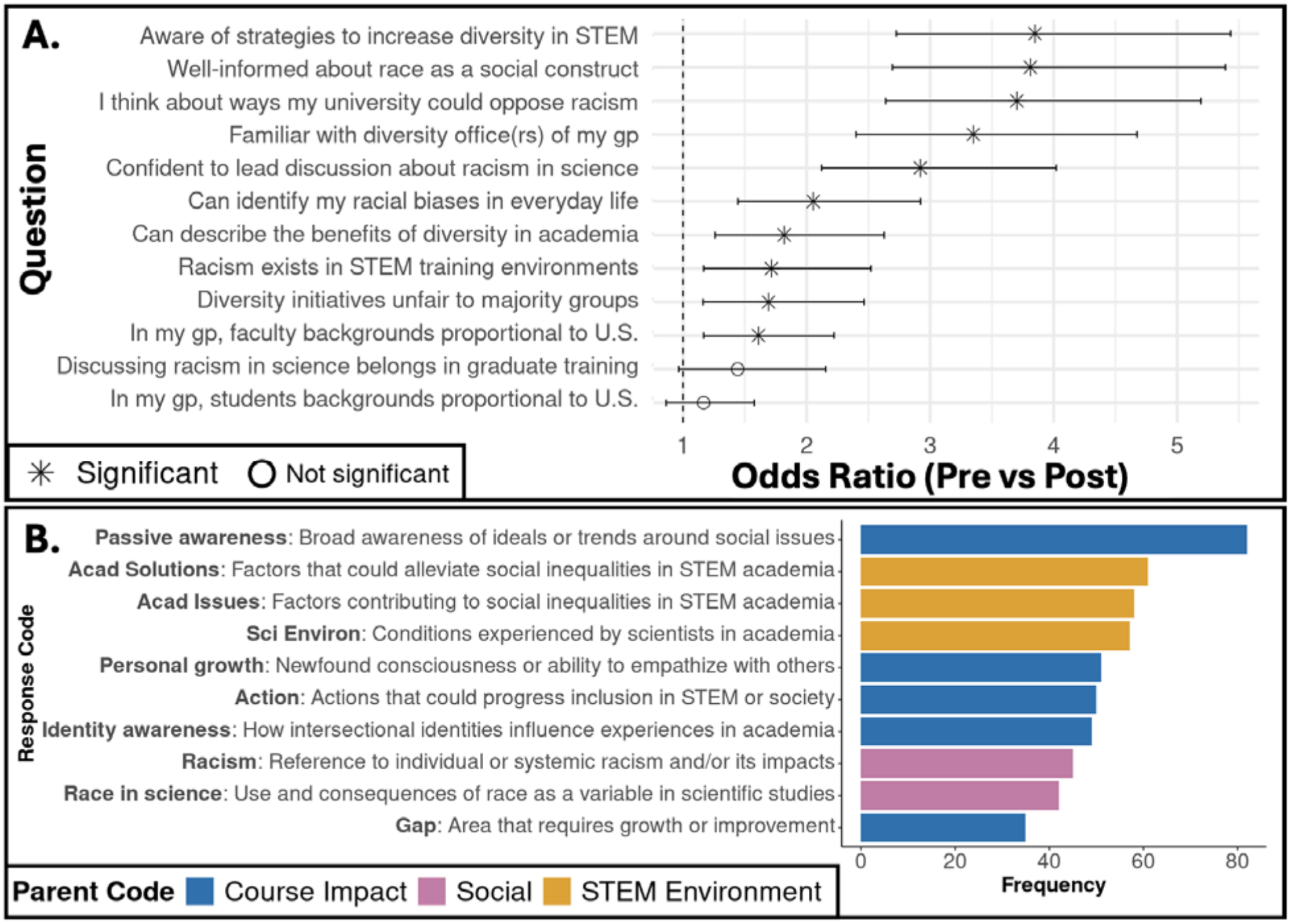
Self-Reported Learning Outcomes for SPACE 2021-2024 A) Quantitative results from Survey A. Forest plot depicting odds ratios with 95% confidence intervals for pre vs post SPACE survey A data evaluating changes in student self-reported learning outcomes. Odds ratios are from 1 to 5 on the x-axis, and individual survey questions are on the y-axis. Ordinal mixed-effects models controlled for random effects of student and year of survey. These effects represent results aggregated across four years of survey administration (2021-2024). Asterisks indicate statistical significance after correction for multiple testing, with an FDR-adjusted p-value < 0.05. Wording on axis labels were condensed for data visualization purposes; the complete survey items can be found in Supplementary Table 3). Abbreviation: gp, graduate program. **B) Qualitative results from Survey A.** Code Frequency of student responses to “What, if anything, have you taken away from this mini-course?" Free-text responses were analyzed by manual coding and the top 10 most frequently occurring codes are displayed. Codes are color coded by their parent code as indicated in the figure legend, with subcodes in bold. **Alt text:** Part A shows a forest plot for 12 abbreviated survey questions. Three of them range between values of 3 to 5 and are labeled significant. This includes: Aware of strategies to increase diversity in STEM; Well-informed about race as a social construct; I think about ways my university could oppos racism. Two of them range between 2 to 4 and are labeled as significant. This includes: Familiar with diversity officers of my gp; confident to lead discussion about racism in science. One of them ranges between 1 to 3 and is labeled as significant. This includes: Can identify my racial biases in everyday life. Four of them range between 1 to 2.5 and are labeled as significant. This includes: Can describe the benefits of diversity in academia; Racism exists in STEM training environments; Diversity initiatives unfair to majority groups; In my gp, faculty backgrounds proportional to U.S. Two of them are not labeled as significant and range from 0 to 2. This includes: Discussing racism in science belongs in graduate training; In my gp, students backgrounds proportional to U.S. Part B is a horizontal bar graph showing frequencies for 10 subcodes. 5 of them (Passive Awareness, Personal Growth, Action, Identity Awareness, Gap) belong to the parent code named Course Impact (frequencies of 80, 58, 57, 56, 38); 3 subcodes (Acad Solutions, Acad Issues, Sci Environ) belong to the parent code STEM Environment (frequencies of 60, 58, 57); 2 subcodes (Racism, Race in Science) belong to the Social parent code (frequencies of 45, 42).

Since the class format and learning objectives changed over time, we compared how changes in learning outcomes differed between 2021-2024. We analyzed effect heterogeneity of survey year using an interaction term in the ordinal mixed-effects models with FDR correction (Supplementary Figure 2, Supplementary Tables 7-8). Only two questions showed statistically significant interactions, and the differences occurred in the same implementation year. In 2024, there were significant negative interactions for two statements. For “I am well-informed about racism in science,” students in 2024 showed smaller pre-post changes compared to other years. For “Diversity initiatives are unfair to majority groups,” results showed pre-post changes in the opposite direction compared to other years, indicating that in 2024 students were more likely to agree with the statement following the class.

We also evaluated whether changes in learning outcomes differed across demographic groups by testing interaction terms for citizenship, race, Latinx ethnicity, URM status, gender, and SOGIE minority status (see Archive 2). Across 108 question–demographic pairs, none were significant at the FDR adjusted significance threshold, indicating that changes in learning outcomes were equal across different student identity groups.

### Student Reflection on SPACE learning experiences (2021-2024)

After completing all modules, students were invited to answer an open-ended question on what they learned. When asked to describe their primary takeaways from the curriculum (Figure 2B, Supplementary Table 9), students most frequently responded with statements demonstrating a broad awareness of ideals or trends relating to social issues (Passive awareness), sometimes involving an imperative. Representative quotes include:

> "Discussion around anti-racism and DEI initiatives are really important."
>
> "And it’s not up to just the disadvantaged groups to fight for their rights, everyone needs to play a part."
>
> "We need to be actively pursuing an anti-racist graduate school environment, we cannot be passive."

Specific course content that was referenced focused most often on social conditions in current-day STEM and academia, noting factors that contribute to inequity (“Acad issues”).

> "Now more than ever, we need to be extremely mindful of how we categorize people, who we hire, who we ask to come and give talks, and how we interact with our coworkers."
>
> "One way to increase diversity in academia is to transfer the responsibility of DEI from staff from underrepresented groups only and make all faculty actively play a role in DEI, reducing the ‘minority tax’"

Other common responses focused on helping to alleviate inequity (“Acad solutions”) within science and academia

> "The effects of racism are generational and affect diversity of mentors, which can directly affect diversity and education of students rising to graduate education."
>
> "That works of minority authors are underrepresented in a wide variety of academic literature."

In addition, students described general conditions experienced by scientists (“Sci environ”).

> "It is a little discouraging that I don’t see many of myself in grad school."
>
> "Racism in science is still very prevalent today."

Other frequent references to content showed that discussion of social factors outside of academia – including the impact of racism generally (“Racism”) and how race has influenced design and interpretation of scientific studies (“Race in science”) - also left an impression on students. More broadly, respondents frequently reflected on their own perceptions and their ability to affect change. For example, many responses demonstrated newfound consciousness or empathy with others as a result of the coursework (“Personal growth”) or an awareness of how intersectional identities may influence their own or others’ experiences in academia (“Identity awareness”). Students also commonly identified areas that required growth or change in academia (“Gap”) and actionable items that could progress inclusion (“Action”).

To explore how student learning varied based on course content, we viewed how codes related to Fink’s Taxonomy may have overlapped with any other codes. Fink’s category of “Foundational knowledge” showed frequent co-occurrence with the widest variety of topics covered. Codes that showed at least 25 co-occurrences with Foundational knowledge included ones focused on conditions and causes of inequality in STEM academia (“Sci environ”, “Acad issues”) and around impacts of race in society (“Racism”) and on how scientific studies are designed and interpreted (“Race in science”). The “Application” category of Fink’s co-occurred most frequently (25+) with codes involving actions that could progression inclusion and equality (“Action”, “Acad solutions”). Finally, the “Human Dimension” of Fink’s had 25 or more co-occurrences with reflective codes that demonstrated newfound consideration of how oneself and others experience the world and academia (“Personal growth”, “Identity awareness”). The top four parent codes with overlap included: Personal Experience, Social, STEM Environment, and Course Impact (Supplementary Table 10).

### Self-Reported Learning Outcomes for Research By All For All (RBAFA)

In 2024 and 2025, an additional class session, RBAFA, was added about the ways that additional social identities beyond race/ethnicity can appear in academic research and learning environments. A separate survey was administered to participants, called Survey B, which 175 students completed. Questions were related to students’ self-assessed knowledge and abilities. Supplementary Figures 3 and 4 show the full response distributions for student’s knowledge before and after class. Using ordinal mixed-effects models and FDR correction for multiple testing, we found that all nine survey questions showed substantial and significant differences in the direction aligned with course learning objectives (Figure 3A, Supplementary Table 11). As before, odds ratios reflect the odds of reporting higher versus lower Likert responses across ordinal thresholds after taking the class, i.e. of being in greater alignment with course learning objectives.

**Figure 3:**
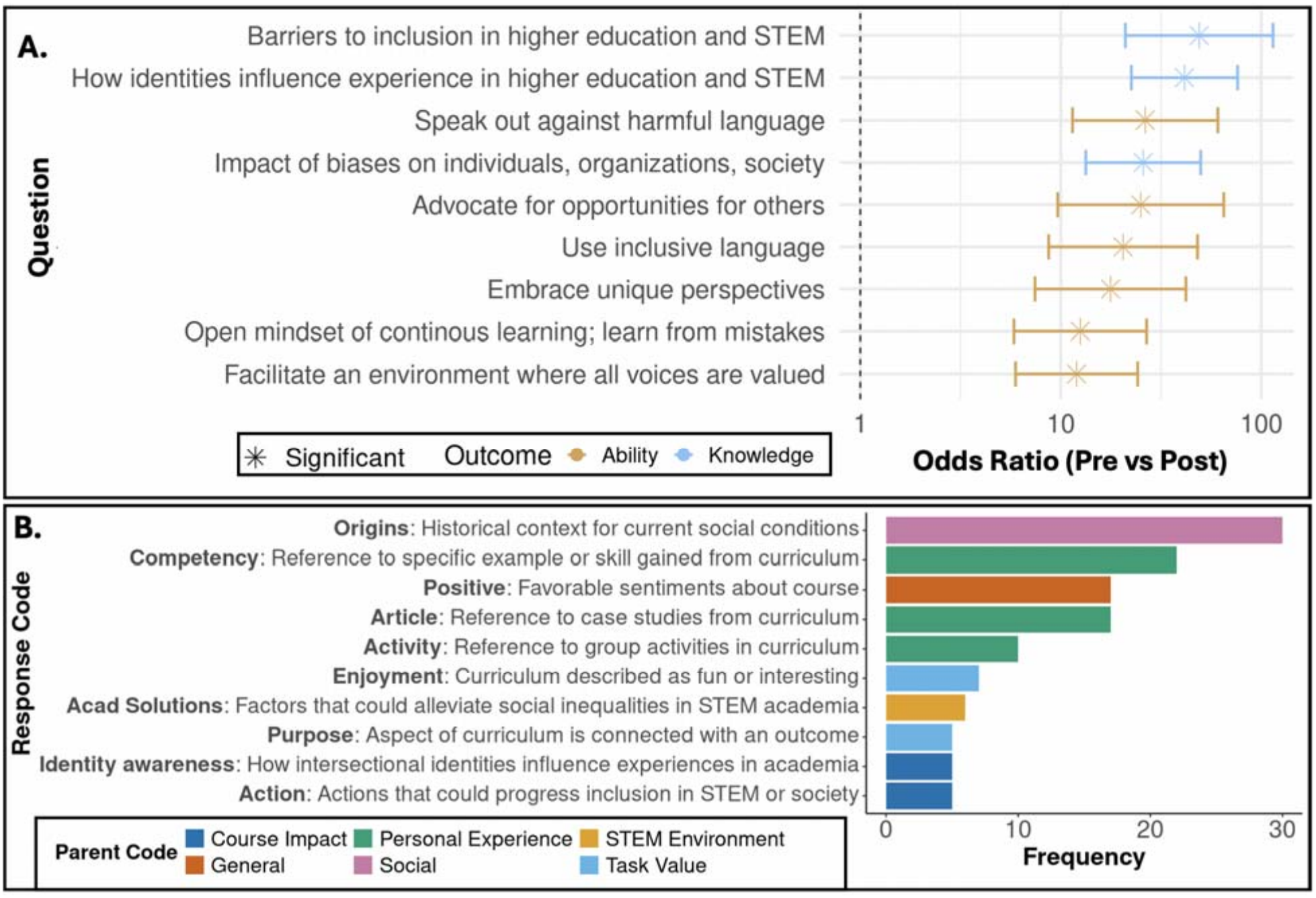
Self-Reported Learning Outcomes for RBAFA A) Quantitative results from Survey **B.** Forest plot depicting odds ratios with 95% confidence intervals for pre vs post Survey B data evaluating changes in student self-reported learning outcomes. Odds ratios are on the x-axis, and individual survey questions are on the y-axis. Questionsare color-coded by outcome type with questions related to ability in orange and those related to knowledge in blue. These effects represent results aggregated across two years of survey administration from 2024 to 2025, controlled for year of survey as a fixed effect and stars indicate statistical significance after correction for multiple testing, with an FDR-adjusted p-value < 0.05. Question wording was condensed for data visualization purposes; full questions can be found in Supplementary Table 3. **B. Qualitative results from Survey B.** Code Frequencies for student responses to “What was the most useful or interesting part of today’s class for you?” Free-text responses were analyzed by manual coding, and the top 10 most frequently occurring codes are displayed. Codes are color coded by their parent code as indicated in the figure legend, with subcodes in bold. **Alt text:** Part A shows a forest plot for 10 abbreviated survey questions. Those in blue represent knowledge and those in tan represent ability measurements. Two of themrange between values of 50 to 100 and are labeled significant. This includes: Barriers to inclusion in higher education and STEM (blue) ; Identities influence experience in higher education and STEM (blue). Three of them range between 13 to 60 and are labeled as significant. This includes: Speak out against harmful language (tan); Impact of biases on individuals, organizations, society (blue); advocate for opportunities for others (tan). Two of them range between 10 to 80 and is labeled as significant. This includes: Use inclusive language (tan); embrace unique perspectives (tan). Two of them range between 5 to 50 and are labeled as significant. This includes: Open mindset of continuous learning; learn from mistakes (tan); Facilitate an environment where all voices are valued (tan). Part B and C compare pre-/post-quiz results for two questions.; Part B is a horizontal bar graph showing the frequency occurring for 10 subcodes. 1 of them (Origins) belongs to the parent code Social (frequency of 30); 3 subcodes (Competency, Article, Activity) belong to the parent code Personal Experience (frequencies of 25, 18 and 10); 1 subcode (Positive) belongs to parent code General (frequency of 18); 2 subcodes (Enjoyment, Purpose) belong to parent code Task Value (frequencies of 8 and 6); 2 subcodes (Identity Awareness, Action) belong to the Course Impact parent code (frequencies of 5). 1 (Acad Solutions) belongs to parent code STEM environment (frequency of 6).

**Figure 4:**
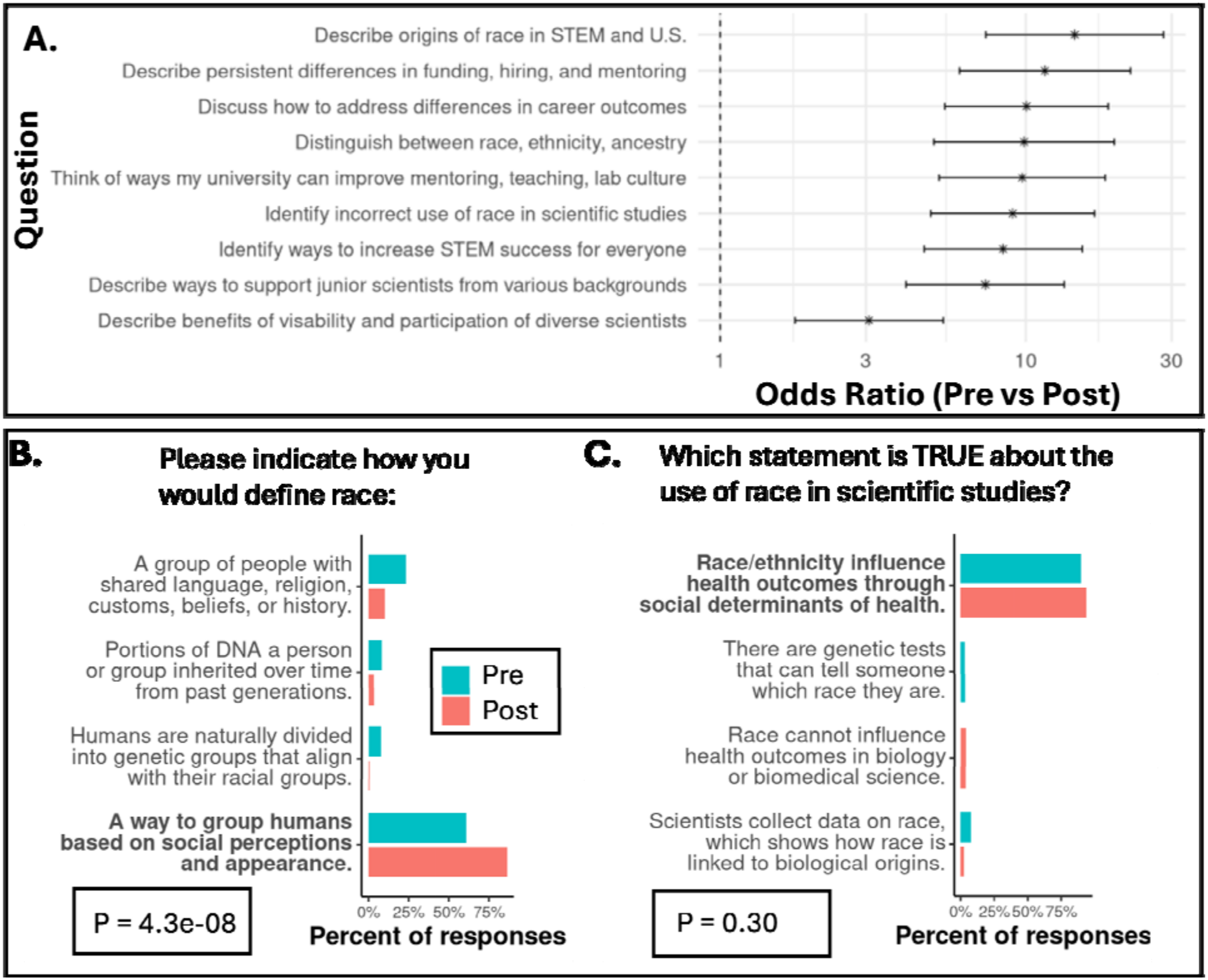
Learning Outcomes for SPACE 2025-2026. **A) Quantitative results from Survey C.** Forest plot depicting odds ratios with 95% confidence intervals for pre vs post SPACE Survey C data evaluating changes in student self-reported learning outcomes. Odds ratios are on the x-axis, and individual survey questions are on the y-axis. These effects represent results aggregated across two years of survey administration from 2025 to 2026, controlled for year of survey as a fixed effect. Stars indicate statistical significance at p < 0.05 after FDR multiple testing correction. Question wording was condensed for data visualization purposes; full questions can be found in Supplementary Table 3. **Survey C Quiz Results: B)** Bar charts of the percentage of responses for the multiple-choice question for “Please indicate how you would define race:” before and after the class. Response distributions before the class are blue while those after the class are orange. The correct answer “A way to group humans based on social perceptions and appearances” is bold. The p-value is from McNemar’s paired test which compares the number of students who changed from an incorrect response to a correct response with the number who changed from a correct response to an incorrect response. **C)** Bar charts of the percentage of responses for the multiple-choice question “Which statement is TRUE about the use of race in scientific studies?” before and after class. Response distributions before the class are blue while those after the class are orange. The correct answer “Race/ethnicity influence health outcomes through social determinants of health” is bold. The p-value is from McNemar’s paired test which compares the number of students who changed from an incorrect response to a correct response with the number who changed from a correct response to an incorrect response. **Alt text:** Part A shows a forest plot for 9 abbreviated survey questions. One of them ranges between values of 7 to 29 and are labeled significant. This includes: Describe origins of race in STEM and U.S. Seven of them range between 4 to 15 and are labeled as significant. This includes: Describe persistent differences in funding, hiring, and mentoring; Discuss how to address differences in career outcomes; Distinguish between race, ethnicity, ancestry; Think of ways my university can improve mentoring, teaching, lab culture; Identify incorrect use of race in scientific studies; Describe ways to support junior scientists from various backgrounds. One of them ranges between 1.5 to 5 and is labeled as significant. This includes: Describe benefits of visibility and participation of diverse scientists. Part B and C compare pre-/post-quiz results for two questions. In B, student responses are shown for “Please indicate how you would define race.” There are 4 possible answer choices, as follows. 1) a group of people with shared language, religion, customs, beliefs or history (pre ∼25%, post ∼10%). 2) portions of DNA a person or group inherited over time from past generations (pre ∼10%, post <5%). 3) humans are naturally divided into genetic groups that align with their racial groups (pre ∼10%, post ≤1%). 4) a way to group humans based on social perceptions and appearance (pre ∼62%, post ∼85%). In C, student responses are shown for “Which statement is TRUE about the use of race in scientific studies?” There are 4 possible answer choices, as follows. 1) race/ethnicity influence health outcomes through social determinants of health (pre ∼90%, post ∼95%). 2) there are genetic tests that can tell someone what race they are (pre <4%, post 0%). 3) race cannot influence health outcomes in biology or biomedical science (pre 0%, post <4%). 4) scientists collect data on race, which shows how race is linked to biological origins (pre ∼8%, post <3 %).

In open-ended answers describing what students found most useful or interesting from this curriculum, they most often referenced learning about the historical context behind modern-day social conditions or issues (“Origins”) (Figure 3B, Supplementary Table 12). Responses also frequently cited specific components of the curriculum (“Competency”, “Article”, “Activity”). Example quotes from these top occurring codes are listed below.

> "I liked the historical context of where these words stem from and why/how it impacts everyone even today. " (Origins)
>
> "How to talk to people with different upbringing (the adding v. changing strategy)" (Competency)
>
> "I enjoyed seeing figures from science papera showing the negatice effects of discrimination in science " (Article)
>
> "I really appreciate the forward and respectful approach to eugenics" (Positive) "The jigsaw activity" (Activity)

Additionally, many responses had positive tones (“Positive”), with students finding value in the curriculum as interesting or enjoyable (“Enjoyment”) and forming clear connections between parts of the curriculum and specified outcomes, such as increased understanding (“Purpose”). Students also referenced practical concepts, like solutions to inequality across groups in academia (“Acad Solutions”) and actions that would progress inclusion (“Action”). Reflection upon either their own or others’ intersectional identities and the impact of this was also a common theme within responses (“Identity awareness”).

### SPACE Learning Outcomes after Policy-related Changes

In reaction to changing state and institutional policies, SPACE was adjusted to specific language and class content; moreover, the survey instruments for the 2025 and 2026 cohorts were updated to better reflect learning outcomes. We evaluated the results of this SPACE Survey C in a similar way to Survey A: we assessed changes in students’ pre- and post-surveys of self-reported learning outcomes using ordinal mixed-effects models and FDR correction for multiple testing.

A total of 129 students completed Survey C across two years. Supplementary Figure 5 shows the full response distributions before and after the class. All questions showed statistically significant changes in the direction aligned with course learning objectives (Figure 4A; Supplementary Table 13). Students’ self-reported ability to “Describe the origins of race in STEM and in the United States” increased the most (odds ratio of 28.3), while their ability to “Describe benefits of visibility and participation of diverse scientists” saw the smallest, albeit still significant, increase (odds ratio of 5.4). As with Survey A, we analyzed Survey C for interactions with demographic variables. Out of 81 question–demographic pairs, none were significant at the FDR adjusted significance threshold. Once again, this demonstrates that changes in learning outcomes did not differ by demographic groups (see Archive 3).

In Survey C, we also utilized quiz questions as formative assessments of learning outcomes before and after classes. For the question asking students to define race, the proportion selecting the correct response, “A way to group humans based on social perceptions and appearance,” increased from 61% before the class to 84% after the class (p = 4.3e-08) (Figure 4B). Incorrect options included defining race as genetically determined groups, inherited DNA from past generations, or groups sharing culture, religion, or history. For the multiple-choice question, “Which statement is TRUE about the use of race in scientific studies?”, the proportion of students selecting the correct response, “Race/ethnicity influence health outcomes through social determinants of health,” was 89% before the class and 92% after the class (p = 0.30) (Figure 4C). Incorrect options included statements that race reflects biological origins, cannot influence health outcomes, or can be identified through genetic testing. Moreover, both before and after the class, 92% of students agreed that “Topics on race in biology should be discussed during STEM graduate training.” Of these 138 students provided an open-ended response to explain their answer. Students most often used the following two-word phrases “racial identity,” “social determinant,” “health outcome,” or “graduate student” to describe the relevance of discussing race in biology in their coursework (Supplementary Figure 6).

## Discussion

In this article, we have described the development of a two-module sequence for biomedical PhD students to learn about how social identities play a role in research studies and training environments. The content and format were adjusted over six years using a DBR framework based on learning outcomes and student feedback. One measure of success of our approach has been seeing students proactively volunteer to continue developing and expanding the curriculum. Students created an additional class (RBAFA) expanding the original SPACE modules, and now those materials have been integrated into the current curriculum. Notably, we have demonstrated that each of the six iterations achieved significant gains in knowledge for participants. When summarizing their learning in their own words, students most often described greater awareness about social identity or inequities in academic STEMM environments. At the same time, students reported increased reflection on solutions for related disparities, as a result of course participation. Thus, this work creates further models for graduate education practitioners to create learning opportunities on challenging topics, such as those that have been employed in semester-long courses^34^, departmental town halls^35^, and laboratory settings^36^.

Courses and other educational interventions often evolve over time due to a variety of factors. For SPACE, the curriculum adapted due not only to feedback, but also budgetary changes, availability of external speakers, opportune networking connections, and ongoing shifts in public policy. And yet, student learning was maintained. Importantly, we found very few differences in our results when comparing learning outcomes for different demographic groups, which is not always the case for these types of interventions.^37^ In Supplementary Table 14, we summarize the advantages and constraints of the approaches that have been utilized for SPACE so that educators can consider what would fit their local setting. The one approach that is not recommended is recruiting biomedical faculty with limited expertise in these topics to lead small group discussions, due to the potential for harm. This course format was utilized during the first iteration. While students reported learning, with many commenting appreciation for the discussions, students of underrepresented identities felt that engagement in small group discussion was unequal (greater responsibility placed on historically excluded students to help fill knowledge gaps). To identify resources for potential facilitators, programs can consider recruiting trainees or faculty from social science departments, such as sociology, as a cost-effective way to include their expertise.

After iterative curriculum design, we propose the following principles to help guide implementation in other programs: 1) Create a course that is resistant to instructor turnover by building a team of contributors from multiple career stages, including trainees, especially in basic science departments where expertise in social disparities may be limited. 2) Utilize best practices for structured and inclusive small group discussion, including assigning roles and assigning students to groups, to ensure diverse group composition^38^. 3) Adopt a student-centered approach with opportunities to gather and respond to feedback after each class. 4) Coordinate between course design and facilitation teams to incorporate curricular changes as needed, taking care to consider current events related to course content. 5) Utilize flexible, affordable classroom activities, such as case study discussions and speaker panels. 6) Customize pre-class reading to fit the logistical needs of the student population. Our final course materials include abstracts or brief article summaries. Earlier attempts to engage students in reading original manuscripts led to lower engagement, due to the need for extended time to learn research methods from outside of their discipline.

Iterative approaches such as DBR can create limitations as well. Though we attempted to minimize changes to surveys and the other outputs used, we did have to adjust language in response to shifts in the curriculum and institutional policies, which impeded richer comparisons between all years of the project. As an observational study, we did not have a control group, which was mitigated somewhat by using a pre-post design. Given that these modules center on race, ethnicity, and other areas of demographic difference which have become highly politicized, students’ perceptions of these topics could have varied with the sociopolitical climate in the years studied. In fact, we observed slightly different trends in the qualitative data for each year (Supplementary Tables 15 and 16). The top 10 subcodes varied by year, while the parent codes “STEM Environ” and “Course Impact” remained the most common overall. These changes were likely driven by an increasing focus on specific discussion topics as the course developed over time, as well as by student integration of knowledge from outside sources (i.e. current events). With the addition of expanded topics (RBAFA) in recent years, we also noticed a higher number of students focusing on their personal experiences or expressing feelings of enjoyment and positive emotions. Since this module was developed and led by previous SPACE students, this demonstrates the importance of incorporating student voices within the design process. Lastly, many of the data utilized are based on student self-report, and knowledge gains were only directly measured with the more recent cohorts. Notwithstanding these potential constraints, this approach successfully leveraged large sample sizes across multiple years to demonstrate effectiveness of a novel curriculum for biomedical PhD students.

Future research studies should further examine student learning and changes in behavior and affect more directly, particularly if those dynamics could be tracked during the remainder of graduate school. Each university or college is unique in how federal, state, and institutional policies have affected the way that these topics can be taught. A multi-institution study could compare the effectiveness of curricula such as this one after adapting to the local context. As graduate programs prepare the next generation of leaders in STEMM, it is important that trainees can critically assess how social systems influence research and academic landscapes. This study demonstrates that SPACE, a graduate-level educational intervention, can improve students’ understanding of race as a social construct, the appropriate use of race and genetic ancestry in biomedical research, and the ways social identities influence experiences in STEMM. By refining the curriculum in response to student feedback, changing educational priorities, and national guidelines, we developed a flexible curriculum that consistently achieved its learning objectives across multiple iterations. Moreover, we identified guiding principles for the implementation of similar interventions at other institutions. Future research should assess effectiveness of the intervention in different educational contexts and its long-term impact, including whether these outcomes translate into research and mentoring practices. Together, these findings support the integration of instruction on race, ethnicity, genetic ancestry, and equity into graduate biomedical education to better prepare trainees for rigorous, inclusive, and socially responsible research.

## Supporting information

Archive Materials

## Ethical approval

This study was deemed exempt by the institutional review board at the University of North Carolina at Chapel Hill (protocol #20-2138).

## Disclaimers

The views expressed are the authors’ own and do not represent those of their affiliated institutions.

## Previous presentations

Results were, in part, presented at the Society for Advancement of Biology Education Research Annual Meeting in Minneapolis, MN during July 2025.

## Data availability

Available upon request

## Acknowledgments

Thank you to all first-year doctoral students who engaged with our course materials or participated in this study. The authors would like to thank for their contributions in planning and early drafts of learning materials: W.E., S.D., B.M., C.A., K.O., K.L. and N.H. In addition, thank you A.B., D.W., C.L., J.S. and others not named, for their efforts providing feedback on course design or co-writing article summaries. Thank you for reviewing and leading curricular activities: D.S., R.M., and B.B. Thank you to Strategic Evaluations, Inc for services supporting assessment design. This research was conducted with support and resources provided by the Odum Institute for Research in Social Science at UNC-Chapel Hill, including consultations on quantitative and qualitative data analysis.

