## Supplementary Tables for "SPACE to Grow: Introducing a Class Series for Biomedical PhD Students to Explore the Social Side of Science"

Supplementary Table 1. Summary of Course Design Across Six Years

| **Year** | **Course design** | **Class taught** | **Facilitators**  **(No. of modules)** | **Class Format** | **Survey** |
| --- | --- | --- | --- | --- | --- |
| 2021 | SPACE proposal & design by postdoc team during previous fall, summer | SPACE  (fall, spring) | Biomedical faculty as small group leaders (3/3) | Online | A |
|  |  | 3 modules |  | Flipped classroom |  |
|  |  |  |  | Small group discussion |  |
|  |  |  |  | Self-reflection |  |
| 2022 | SPACE article summaries developed by postdoc and student* team during previous fall, summer | SPACE (spring) | 1 External speaker (2/3) | In-person | A |
|  |  | 3 modules | Program director (1/3) | Lecture |  |
|  |  |  |  | Discussion in caucus groups |  |
|  |  |  |  | Jigsaw discussion |  |
| 2023 | SPACE modules revised/condensed by faculty** and student* team during previous fall | SPACE (spring) | 2 external speakers (1/2) | Primarily In-person 1 Online presenter | A |
|  |  | 2 modules | Program director (1/2) | Lecture |  |
|  |  |  |  | Jigsaw discussion |  |
| 2024 | RBAFA proposal and design by student* team during spring semester | SPACE + RBAFA (spring) | Sociology PhD student and biomedical faculty panel (1/3, SPACE) | In-person | A + B |
|  | SPACE co-design of Timeline Activity by director, sociology PhD student, and faculty** during previous fall | 3 modules | Program director (2/3, SPACE) | Timeline activity |  |
|  |  |  | Biomedical trainees* (1/3, RBAFA) | Faculty and sociology PhD student panel |  |
|  |  |  |  | Jigsaw discussion |  |
| 2025 | SPACE article summaries revised by faculty** and director during previous fall | SPACE & RBAFA  (spring) | 2 sociology PhD students (1/3, SPACE) | In-person | B + C |
|  | No revisions for RBAFA | 3 modules | Program director (2/3, SPACE) | Timeline activity |  |
|  |  |  | Biomedical trainees* (1/3, RBAFA) | Interactive mini lecture |  |
|  |  |  |  | Jigsaw discussion |  |
| 2026 | Co-design of final product by faculty**, director, and student* team during previous fall | SPACE with RBAFA content integrated (spring) | 3 sociology PhD students (1/2) | In-person | C |
|  |  | 2 modules | Program director (2/2) | Timeline Activity |  |
|  |  |  |  | Interactive mini lecture |  |
|  |  |  |  | Jigsaw discussion |  |

**Table Footnotes:**

**= previous SPACE student*

***=previous postdoc designer*

Supplementary Table 2. Integration of Feedback During Iterative Course Revisions

| **Feedback** | **Population** | **Challenge Identified** | **Response** |
| --- | --- | --- | --- |
| **Student-led Focus group**  **(Fall 2020)**  Post-Module 2 | Currently enrolled SPACE students (n ~ 10)  *primarily from the former UNC Initiative for Maximizing Student Development (IMSD) program* | Small group discussions did not feel equitable. Low engagement from students with identities well-represented in STEM. | **Same year:** Changed planned group project to individual work |
|  |  |  | **Following year:** Recruited external facilitator who suggested arranging students into caucus groups for discussion; Assigned pre-reading articles to individual students. Decreased amount of pre-work by writing concise article summaries. |
|  |  | Expected course outcomes unclear | Revised learning objectives and assessments |
|  |  | Involve students in the planning process | Recruited students for co-design |
| **Survey**  **(Fall 2020)**  Post-Module 1  Post-Module 2 | Biomedical faculty small group leaders and biomedical trainees (peer mentors, advanced students) | Difficulty navigating the facilitator guide and active learning activities | Recruited external facilitator |
|  |  | Lack confidence teaching as non-experts |  |
| **Classroom observation**  **(Spring 2023)** | Module 1 or Module 2 sessions were observed by 1 biomedical trainee and 2 course designers | Students appeared moderately engaged, respectful – engagement appeared lower when presenter primarily lectured | After 2 years of working with facilitator, considered alternatives to move away from lecture-based module 1 (to increase engagement, and achieve a more sustainable budget) |
|  |  | Facilitator utilized more healthcare examples, so content felt less relevant to biomedical PhD students | Curated reading material for biomedical focus (wrote articles summaries) |
| **Designer-led Focus Group**  **(Summer 2023)** | Open to any students who participated in the course within the past 1-2 years (n=6). | Add more focus on basic science/biomedical perspective | Revised article summaries |
|  |  | Add other elements: multi-racial, Latinx identities, SES, class, gender, sexuality, and citizenship status | Grad director supported 2 trainees to launch new session (RBAFA) exploring expanded identities |
|  |  | Splitting up students by race for discussions was favored by some for its protective factors for PEERs (Persons Excluded because of their Ethnicity or Race), but others found it a challenging format | Stopped caucusing, continued to assign groups with more than 1 PEER per group; brought FYGs together in one room to increase chance of small group diversity |
|  |  | Request multiple speakers to facilitate, possibly a panel that has students too | Recruited faculty panelists for Module 1 |
| **General feedback to course director**  **(2024 - 2025)** | Previous faculty panelists | Faculty expressed discomfort discussing topics in a panel format, given the changing federal regulations | Discontinued faculty panel and transitioned to instructor-led discussions |
|  | Student journaling responses  (Post-Module 1) | Persistent gap in STEM history & disparities knowledge; interest to continue discussing topics | Introduced STEM history prepostline activity |

Supplementary Table 3. Complete List of Survey Items Across All Years

| **Survey** | **Question ID**  **(abbreviated label)** | **Year** | **Survey Item** | **Response Options** | **Reverse Coded** |
| --- | --- | --- | --- | --- | --- |
| A | Racism exists in STEM training enviornments | 2021 | Please rate the extent to which you agree or disagree with these statements. Racism exists in STEM fields. | Strongly agree (5), Somewhat agree (4), Neither agree nor disagree (3), Somewhat disagree (2), Strongly disagree (1) | No |
| A |  | 2022-2024 | Please rate the extent to which you agree or disagree with these statements. Racism exists in STEM training environments. |  | No |
| A | Can identify my racial biases in everyday life | 2021 | Please rate the extent to which you agree or disagree with these statements. I can identify my personal racial biases in everyday life. |  | No |
| A |  | 2022-2024 | Please rate the extent to which you agree or disagree with these statements. I can identify my personal racial biases in everyday life. |  | No |
| A | Well-informed about race as a social construct | 2021 | Please rate the extent to which you agree or disagree with these statements regarding the history of racism in science. I am well-informed about racism in science. |  | No |
| A |  | 2022-2024 | Please rate the extent to which you agree or disagree with these statements regarding the history of racism in science. I am well-informed about the definition of race as a social construct. |  | No |
| A | Confident to lead discussion about racism in science | 2021-2024 | Please rate the extent to which you agree or disagree with these statements regarding the history of racism in science. I am NOT confident that I can lead a discussion about racism in science. |  | Yes |
| A | Discussing racism in science belongs in graduate training | 2021-2024 | Please rate the extent to which you agree or disagree with these statements regarding the history of racism in science. Discussions surrounding racism in science should be part of graduate training. |  | No |
| A | Can describe the benefits of diversity in academia | 2021 | Please rate the extent to which you agree or disagree with these statements regarding the benefits of having a diverse STEM workforce. I am aware of the benefits of diversity in academia. | Strongly agree (5), Somewhat agree (4), Neither agree nor disagree (3), Somewhat disagree (2), Strongly disagree (1) | No |
| A |  | 2022-2024 | Please rate the extent to which you agree or disagree with these statements regarding the benefits of diversity in STEM. I can describe the benefits of diversity in academia. |  | No |
| A | Aware of strategies to increase diversity in STEM | 2021 | Please rate the extent to which you agree or disagree with these statements regarding the benefits of having a diverse STEM workforce. I am aware of tools/strategies to promote increased diversity in the scientific workplace. |  | No |
| A |  | 2022-2024 | Please rate the extent to which you agree or disagree with these statements regarding the benefits of diversity in STEM.I am aware of tools/strategies to promote increased diversity in STEM. |  | No |
| A | Enrolled students are representative of U.S. | 2021 | Please rate the extent to which you agree or disagree with these statements regarding the benefits of having a diverse STEM workforce. In my graduate program, enrolled students represent diverse backgrounds that are proportional to the U.S. population. |  | Yes |
| A |  | 2022-2024 | Please rate the extent to which you agree or disagree with these statements regarding the benefits of diversity in STEM. In my graduate program, enrolled students represent diverse backgrounds that are proportional to the U.S. population. |  |  |
| A | Faculty are representative of U.S. | 2021 | Please rate the extent to which you agree or disagree with these statements regarding the benefits of having a diverse STEM workforce. In my graduate program, the faculty represent diverse backgrounds that are proportional to the U.S. population. | Strongly agree (5), Somewhat agree (4), Neither agree nor disagree (3), Somewhat disagree (2), Strongly disagree (1) | Yes |
| A |  | 2022-2024 | Please rate the extent to which you agree or disagree with these statements regarding the benefits of diversity in STEM. In my graduate program, the faculty represent diverse backgrounds that are proportional to the U.S. population. |  | Yes |
| A | Diversity initiatives unfair to majority groups | 2021 | Please rate the extent to which you agree or disagree with these statements regarding the benefits of having a diverse STEM workforce. Diversity initiatives are unfair to majority groups |  | Yes |
| A |  | 2022-2024 | Please rate the extent to which you agree or disagree with these statements regarding the benefits of diversity in STEM. Diversity initiatives are unfair to majority groups |  | Yes |
| A | Familiar with campus diversity office(rs) | 2021-2024 | Please rate the extent to which you agree or disagree with these statements regarding initiatives to support diversity and/or anti-racism. I am familiar with the diversity office and officers of my graduate program. |  | No |
| A | I think about ways my university could oppose racism | 2021-2024 | Please rate the extent to which you agree or disagree with these statements regarding initiatives to support diversity and/or anti-racism. I think about ways in which my department/university/community could be more anti-racist. |  | No |
| B | How Identities Influence STEM Experience | 2024-2025 | Thinking about yourself now and before this class, how do you rate your knowledge of how people's identities influence their experience in higher education and STEM? | Not knowledgeable at all (1), Slightly knowledgeable (2), Moderately knowledgeable (3), Very knowledgeable (4), Extremely knowledgeable (5) | No |
| B | Factors Impact STEM retention | 2024-2025 | Thinking about yourself now and before this class, how do you rate your knowledge of factors that impact STEM retention? |  | No |
| B | Impact of Biases on Individuals, Organizations, Society | 2024-2025 | Thinking about yourself now and before this class, how do you rate your knowledge of the impact of biases on individuals, organizations, and society? |  | No |
| B | Use Inclusive Language | 2024-2025 | Thinking about yourself now and before this class, how do you rate your ability to use inclusive language (ex. partner, unhoused) in different personal and professional contexts? | None (1), Low (2), Average (3), Moderately high (4), Very high (5) | No |
| B | Embrace Unique Perspectives | 2024-2025 | Thinking about yourself now and before this class, how do you rate your ability to seek out and embracing unique perspectives of those with different backgrounds and respect their lived experiences? |  | No |
| B | Open Mindset of Continous Learning; Learn from Mistakes | 2024-2025 | Thinking about yourself now and before this class, how do you rate your ability to adopt an open-mindset of continuous learning to promote an environment where we can and do learn from our mistakes? |  | No |
| B | Speak Out Against Harmful Language | 2024-2025 | Thinking about yourself now and before this class, how do you rate your ability to speak out against harmful language, regardless of whether someone directly affected by it is present? |  | No |
| B | Advocate for Opportunities for Others | 2024-2025 | Thinking about yourself now and before this class, how do you rate your ability to advocate for opportunities for individuals that face additional barriers in STEM? |  | No |
| B | Facilitate An Environment Where All Voices are Valued | 2024-2025 | Thinking about yourself now and before this class, how do you rate your ability to facilitate an environment where everyone has a voice at the table? |  | No |
| C | Distinguish between race, ethnicity, ancestry | 2025-2026 | Please rate your level of competence to do each of the following regarding topics of race in science: Distinguish between race, ethnicity, and ancestry. | Not at all competent (1), Slightly competent (2), Somewhat competent (3), Adequately competent (4), Strongly competent (5) | No |
| C | Describe origins of race in STEM and U.S. | 2025-2026 | Please rate your level of competence to do each of the following regarding topics of race in science: Describe the origins of race in STEM and in the United States |  | No |
| C | Identify incorrect use of race in scientific studies | 2025-2026 | Please rate your level of competence to do each of the following regarding topics of race in science: Identify the incorrect use of race in scientific studies. |  | No |
| C | Describe persistent differences in funding, hiring, and mentoring | 2025 | Please rate your level of competence to do each of the following regarding STEM education and training: Describe differences in funding, hiring, and mentoring that persist. |  | No |
| C |  | 2026 | Please rate your level of competence to do each of the following regarding STEM education and training: Describe differences in STEM funding, hiring, and mentoring that persist among scientists of various backgrounds. |  | No |
| C | Describe benefits of visibility and participation of diverse scientists | 2025 | Please rate your level of competence to do each of the following regarding STEM education and training: Describe how visibility of scientists from many identities is beneficial. |  | No |
| C |  | 2026 | Please rate your level of competence to do each of the following regarding STEM education and training: Describe how visibility and participation of scientists from many identities is beneficial. |  | No |
| C | Discuss how to address differences in career outcomes | 2025 | Please rate your level of competence to do each of the following regarding STEM education and training: Discuss a strategy to address differences in successful career outcomes. | Not at all competent (1), Slightly competent (2), Somewhat competent (3), Adequately competent (4), Strongly competent (5) | No |
| C |  | 2026 | Please rate your level of competence to do each of the following regarding STEM education and training: Discuss a strategy to address differences in successful STEM career outcomes. |  | No |
| C | Describe ways to support junior scientists from various backgrounds | 2025 | Please rate your level of competence to do each of the following regarding initiatives to support rising scientists: Describe ways to support junior scientists from various races/ethnicities. |  | No |
| C |  | 2026 | Please rate your level of competence to do each of the following regarding initiatives to support rising scientists: Describe ways to support junior scientists from various backgrounds. |  | No |
| C | Identify ways to increase STEM success for everyone | 2025-2026 | Please rate your level of competence to do each of the following regarding initiatives to support rising scientists: Identify resources or programs where I can act to increase success in STEM for everyone. |  | No |
| C | Think of ways my university can improve mentoring, teaching, lab culture | 2025-2026 | Please rate your level of competence to do each of the following regarding initiatives to support rising scientists: Think about ways my university can address challenges in mentoring, teaching, and lab environments. |  | No |

Supplementary Table 4. Participant Response Rate Across All Years

| **Year** | **Cohort size** | **Pre-**  **Survey** | **Post-Survey** | **Matched Pairs** | **Matched Response Rate** | **RBAFA** | **RBAFA response rate** |
| --- | --- | --- | --- | --- | --- | --- | --- |
| 2021 | 120 | 102 | 92 | 80 | 66.7 | NA |  |
| 2022 | 110 | 89 | 70 | 66 | 60 | NA |  |
| 2023 | 101 | 100 | 88 | 88 | 87.1 | NA |  |
| 2024 | 99 | 94 | 87 | 85 | 85.9 | 82 | 82.8 |
| 2025 | 110 | 106 | 80 | 75 | 68.2 | 93 | 84.5 |
| 2026 | 64 | 60 | 57 | 54 | 84.4 | NA |  |
| **average** | **100.6666667** | **91.83333333** | **79** | **74.66666667** | **75.38333333** | **87.5** | **83.65** |

Supplementary Table 5. Demographics for SPACE Survey Participants

| **Variable** | **Value** | **Combined summary** | **2021** | **2022** | **2023** | **2024** | **2025** | **2026** |
| --- | --- | --- | --- | --- | --- | --- | --- | --- |
| **Binary Gender** | Female | 297 (66.3%) | 53 (66.2%) | 38 (57.6%) | 55 (62.5%) | 58 (68.2%) | 54 (72%) | 39 (72.2%) |
|  | Male | 150 (33.5%) | 27 (33.8%) | 28 (42.4%) | 32 (36.4%) | 27 (31.8%) | 21 (28%) | 15 (27.8%) |
|  | No response | 1 (0.2%) | 0 | 0 | 1 (1.1%) | 0 | 0 | 0 |
| **Citizenship** | No response | 6 (1.3%) | 6 (7.5%) | 0 | 0 | 0 | 0 | 0 |
|  | Non-Resident Alien | 63 (14.1%) | 7 (8.8%) | 12 (18.2%) | 10 (11.4%) | 20 (23.5%) | 8 (10.7%) | 6 (11.1%) |
|  | US Citizen | 342 (76.3%) | 67 (83.8%) | 46 (69.7%) | 64 (72.7%) | 64 (75.3%) | 58 (77.3%) | 43 (79.6%) |
|  | US Permanent Resid | 37 (8.3%) | 0 | 8 (12.1%) | 14 (15.9%) | 1 (1.2%) | 9 (12%) | 5 (9.3%) |
| **Latinx** | No response | 14 (3.1%) | 6 (7.5%) | 3 (4.5%) | 2 (2.3%) | 3 (3.5%) | 0 | 0 |
|  | No response | 388 (86.6%) | 65 (81.2%) | 57 (86.4%) | 73 (83%) | 74 (87.1%) | 68 (90.7%) | 51 (94.4%) |
|  | Yes | 46 (10.3%) | 9 (11.2%) | 6 (9.1%) | 13 (14.8%) | 8 (9.4%) | 7 (9.3%) | 3 (5.6%) |
| **Race** | American Indian or Alaska Native | 4 (0.9%) | 1 (1.2%) | 1 (1.5%) | 2 (2.3%) | 0 | 0 | 0 |
|  | Asian | 63 (14.1%) | 8 (10%) | 9 (13.6%) | 10 (11.4%) | 14 (16.5%) | 13 (17.3%) | 9 (16.7%) |
|  | Black or African American | 40 (8.9%) | 8 (10%) | 5 (7.6%) | 8 (9.1%) | 12 (14.1%) | 4 (5.3%) | 3 (5.6%) |
|  | Middle Eastern or North African* | 4 (0.9%) | NA | NA | NA | NA | 1 (1.3%) | 3 (5.6%) |
|  | No response | 29 (6.5%) | 8 (10%) | 5 (7.6%) | 5 (5.7%) | 4 (4.7%) | 7 (9.3%) | NA |
|  | Two or more races | 21 (4.7%) | 3 (3.8%) | 2 (3%) | 2 (2.3%) | 2 (2.4%) | 8 (10.7%) | 4 (7.4%) |
|  | White | 287 (64.1%) | 52 (65%) | 44 (66.7%) | 61 (69.3%) | 53 (62.4%) | 42 (56%) | 35 (64.8%) |
| **SOGIE Minority** | No response | 9 (2%) | 0 | 1 (1.5%) | 1 (1.1%) | 6 (7.1%) | 1 (1.3%) | NA |
|  | No | 312 (69.6%) | 62 (77.5%) | 39 (59.1%) | 64 (72.7%) | 55 (64.7%) | 54 (72%) | 38 (70.4%) |
|  | Yes | 127 (28.3%) | 18 (22.5%) | 26 (39.4%) | 23 (26.1%) | 24 (28.2%) | 20 (26.7%) | 16 (29.6%) |
| **URM** | No response | 1 (0.2%) | 0 | 0 | 1 (1.1%) | 0 | 0 | 0 |
|  | No | 368 (82.1%) | 63 (78.8%) | 55 (83.3%) | 67 (76.1%) | 72 (84.7%) | 64 (85.3%) | 47 (87%) |
|  | Yes | 79 (17.6%) | 17 (21.2%) | 11 (16.7%) | 20 (22.7%) | 13 (15.3%) | 11 (14.7%) | 7 (13%) |

**Table Footnotes:**

Combined demographic table for participants who filled out pre- and post-surveys after participating in SPACE classes. Demographic variables include citizenship status, self-identified race, Latinx ethnicity, underrepresented racial/ethnic minority (URM) status, binarized gender, Sexual Orientation, Gender Identity, and Expression Minority status (SOGIE minority).

*Not offered as an option until 2025 survey

Supplementary Table 6.

| **Question** | **beta** | **SE** | **z** | **p** | **p_**  **adj** | **CI_**  **lower** | **CI_**  **upper** | | **odds_**  **ratio** | **OR_**  **lower** | **OR_**  **upper** |
| --- | --- | --- | --- | --- | --- | --- | --- | --- | --- | --- | --- |
| *Racism exists in*  *STEM*  *training*  *environments* | 0.5394738 | 0.1966584 | 2.7432027 | 6.08E-03 | 7.35E-03 | 0.1540234 | 0.9249242 | 1.715104 | | 1.1665182 | 2.521677 |
| *Can identify my*  *racial biases in*  *everyday life* | 0.7198041 | 0.179876 | 4.0016682 | 6.29E-05 | 1.26E-04 | 0.3672471 | 1.072361 | 2.054031 | | 1.4437546 | 2.922271 |
| *Well-informed about*  *race as a social*  *construct* | 1.3380332 | 0.1769066 | 7.5634991 | 3.92E-14 | 1.57E-13 | 0.9912962 | 1.6847702 | 3.811539 | | 2.694725 | 5.391212 |
| *Confident to lead*  *discussion about*  *racism in science* | 1.071841 | 0.1630447 | 6.5739071 | 4.90E-11 | 1.18E-10 | 0.7522733 | 1.3914087 | 2.920752 | | 2.1218181 | 4.02051 |
| *Discussing racism*  *in science*  *belongs in graduate training* | 0.3659205 | 0.205044 | 1.7845947 | 7.43E-02 | 8.11E-02 | -0.0359658 | 0.7678067 | 1.441841 | | 0.9646733 | 2.155034 |
| *Can describe*  *the benefits of*  *diversity*  *in academia* | 0.5982189 | 0.1877867 | 3.1856301 | 1.44E-03 | 2.48E-03 | 0.230157 | 0.9662807 | 1.818876 | | 1.2587976 | 2.628151 |
| *Aware of*  *strategies*  *to increase*  *diversity*  *in STEM* | 1.3477751 | 0.1759096 | 7.6617476 | 1.83E-14 | 1.57E-13 | 1.0029923 | 1.692558 | 3.848853 | | 2.7264278 | 5.433361 |
| *In my gp,*  *students*  *backgrounds*  *proportional to*  *U.S.* | 0.1536414 | 0.1536595 | 0.9998826 | 3.17E-01 | 3.17E-01 | -0.1475312 | 0.454814 | 1.166073 | | 0.8628356 | 1.57588 |
| *In my gp, faculty*  *backgrounds*  *proportional to*  *U.S.* | 0.4764842 | 0.1643942 | 2.8984242 | 3.75E-03 | 5.63E-03 | 0.1542715 | 0.7986969 | 1.610403 | | 1.1668077 | 2.222643 |
| *Diversity*  *initiatives*  *unfair to majority groups* | 0.5260232 | 0.1919036 | 2.741081 | 6.12E-03 | 7.35E-03 | 0.1498922 | 0.9021542 | 1.692189 | | 1.161709 | 2.464907 |
| *Familiar with*  *diversity officers*  *of my gp* | 1.2089477 | 0.1700721 | 7.1084409 | 1.17E-12 | 3.52E-12 | 0.8756064 | 1.5422891 | 3.349958 | | 2.4003303 | 4.67528 |
| *I think about*  *ways my*  *university could*  *oppose racism* | 1.3089033 | 0.1725823 | 7.5842253 | 3.34E-14 | 1.57E-13 | 0.9706419 | 1.6471646 | 3.702111 | | 2.6396383 | 5.192237 |

Supplementary Table 7.

| **Year** | **Question** | **beta** | **SE** | **z** | **p** | **p_adj** | **CI_**  **lower** | **CI_**  **upper** | **Odds**  **_ratio** | **OR_**  **lower** | **OR_**  **upper** |
| --- | --- | --- | --- | --- | --- | --- | --- | --- | --- | --- | --- |
| 2021 | *Racism exists*  *in STEM*  *training*  *environments* | 1.109098322 | NaN | NaN | NaN | NaN | NaN | NaN | 3.0316236 | NaN | NaN |
| 2021 | *Can identify my*  *racial biases in*  *everyday life* | 0.580047414 | 0.399955138 | 1.45028119 | 1.47E-01 | 1.87E-01 | -0.203864656 | 1.36395948 | 1.7861231 | 0.8155727 | 3.911651 |
| 2021 | *Well-informed*  *about race as*  *a social construct* | 1.766396264 | 0.39945135 | 4.42205606 | 9.78E-06 | 8.43E-05 | 0.983471618 | 2.54932091 | 5.8497344 | 2.6737223 | 12.79841 |
| 2021 | *Confident to*  *lead discussion*  *about racism in*  *science* | 0.881190804 | 0.320315079 | 2.75101255 | 5.94E-03 | 1.21E-02 | 0.253373249 | 1.50900836 | 2.4137723 | 1.2883641 | 4.522244 |
| 2021 | *Discussing racism*  *in science belongs*  *in graduate training* | 0.037651996 | 0.399618794 | 0.09421978 | 9.25E-01 | 9.45E-01 | -0.74560084 | 0.82090483 | 1.0383698 | 0.4744491 | 2.272555 |
| 2021 | *Can describe*  *the benefits of*  *diversity in academia* | 0.603820164 | 0.391623856 | 1.54183703 | 1.23E-01 | 1.61E-01 | -0.163762594 | 1.37140292 | 1.8290929 | 0.8489435 | 3.940876 |
| 2021 | *Aware of*  *strategies to*  *increase diversity*  *in STEM* | 1.570711485 | 0.349690355 | 4.49172092 | 7.06E-06 | 8.30E-05 | 0.885318389 | 2.25610458 | 4.8100693 | 2.423756 | 9.545832 |
| 2021 | *In my gp, students*  *backgrounds*  *proportional to U.S.* | 0.008398308 | 0.302662743 | 0.02774807 | 9.78E-01 | 9.78E-01 | -0.584820669 | 0.60161728 | 1.0084337 | 0.5572058 | 1.825068 |
| 2021 | *In my gp, faculty*  *backgrounds*  *proportional to U.S.* | 0.583094909 | 0.320967871 | 1.81667688 | 6.93E-02 | 1.09E-01 | -0.046002118 | 1.21219194 | 1.7915746 | 0.9550399 | 3.360843 |
| 2021 | *Diversity*  *initiatives*  *unfair to majority*  *groups* | 1.333286467 | 0.416537041 | 3.20088332 | 1.37E-03 | 3.58E-03 | 0.516873866 | 2.14969907 | 3.7934901 | 1.6767776 | 8.582275 |
| 2021 | *Familiar with*  *diversity office(rs)*  *of my gp* | 1.147413916 | 0.328601928 | 3.49180518 | 4.80E-04 | 1.65E-03 | 0.503354137 | 1.7914737 | 3.1500361 | 1.6542606 | 5.998286 |
| 2021 | *I think about*  *ways my university*  *could oppose racism* | 1.226177138 | 0.35173888 | 3.48604378 | 4.90E-04 | 1.65E-03 | 0.536768932 | 1.91558534 | 3.4081756 | 1.7104713 | 6.790913 |
| 2022 | *Racism exists*  *in STEM*  *training*  *environments* | 0.878443256 | NaN | NaN | NaN | NaN | NaN | NaN | 2.4071495 | NaN | NaN |
| 2022 | *Can identify my*  *racial biases in*  *everyday life* | 0.888314401 | 0.403360379 | 2.20228473 | 2.76E-02 | 5.20E-02 | 0.097728059 | 1.67890074 | 2.4310285 | 1.1026629 | 5.359661 |
| 2022 | *Well-informed*  *about race as a*  *social construct* | 1.379375974 | 0.378153903 | 3.64765764 | 2.65E-04 | 1.04E-03 | 0.638194324 | 2.12055762 | 3.972422 | 1.8930595 | 8.335784 |
| 2022 | *Confident to lead*  *discussion about*  *racism in science* | 1.169861257 | 0.365206027 | 3.20329121 | 1.36E-03 | 3.58E-03 | 0.454057444 | 1.88566507 | 3.2215456 | 1.5746885 | 6.590736 |
| 2022 | *Discussing racism*  *in science belongs*  *in graduate training* | 0.52524858 | 0.415765335 | 1.26332942 | 2.06E-01 | 2.49E-01 | -0.289651477 | 1.34014864 | 1.6908791 | 0.7485244 | 3.819611 |
| 2022 | *Can describe the*  *benefits of*  *diversity in*  *academia* | 0.402316043 | 0.429841913 | 0.93596281 | 3.49E-01 | 4.10E-01 | -0.440174106 | 1.24480619 | 1.4952838 | 0.6439243 | 3.472262 |
| 2022 | *Aware of*  *strategies to*  *increase diversity*  *in STEM* | 1.03806372 | 0.374632904 | 2.7708824 | 5.59E-03 | 1.19E-02 | 0.303783229 | 1.77234421 | 2.8237442 | 1.3549753 | 5.884632 |
| 2022 | *In my gp, students*  *Backgrounds*  *proportional to U.S.* | 0.236359676 | 0.355234819 | 0.66536179 | 5.06E-01 | 5.66E-01 | -0.45990057 | 0.93261992 | 1.2666298 | 0.6313464 | 2.541158 |
| 2022 | *In my gp, faculty*  *backgrounds*  *proportional to U.S* | 0.626507528 | 0.370060779 | 1.69298549 | 9.05E-02 | 1.25E-01 | -0.098811598 | 1.35182665 | 1.8710645 | 0.9059134 | 3.864478 |
| 2022 | *Diversity initiatives*  *unfair to majority*  *groups* | 0.576359681 | 0.440248524 | 1.30916891 | 1.90E-01 | 2.36E-01 | -0.286527425 | 1.43924679 | 1.7795485 | 0.7508665 | 4.217518 |
| 2022 | *Familiar with*  *diversity office(rs)*  *of my gp* | 1.113789538 | 0.366270597 | 3.04089257 | 2.36E-03 | 5.28E-03 | 0.395899168 | 1.83167991 | 3.045879 | 1.4857195 | 6.244368 |
| 2022 | *I think about*  *ways my university*  *could oppose racism* | 1.556293665 | 0.396964403 | 3.9204867 | 8.84E-05 | 4.15E-04 | 0.778243435 | 2.3343439 | 4.7412161 | 2.1776437 | 10.322685 |
| 2023 | *Racism exists*  *in STEM training*  *environments* | 0.662565511 | 0.367850232 | 1.8011828 | 7.17E-02 | 1.09E-01 | -0.058420944 | 1.38355197 | 1.9397624 | 0.9432528 | 3.989045 |
| 2023 | *Can identify my*  *racial biases*  *in everyday life* | 0.567259324 | 0.33384871 | 1.69915086 | 8.93E-02 | 1.25E-01 | -0.087084149 | 1.2216028 | 1.7634274 | 0.9166 | 3.392621 |
| 2023 | *Well-informed*  *about race as*  *a social construct* | 1.400746808 | 0.331897638 | 4.22041812 | 2.44E-05 | 1.43E-04 | 0.750227437 | 2.05126618 | 4.0582296 | 2.1174816 | 7.777743 |
| 2023 | *Confident to*  *lead discussion*  *about racism in*  *science* | 0.915286357 | 0.300351921 | 3.04737974 | 2.31E-03 | 5.28E-03 | 0.326596593 | 1.50397612 | 2.4974903 | 1.3862421 | 4.499544 |
| 2023 | *Discussing racism*  *in science belongs*  *in graduate*  *training* | 0.143616033 | 0.505945342 | 0.28385682 | 7.77E-01 | 8.11E-01 | -0.848036836 | 1.1352689 | 1.1544408 | 0.4282548 | 3.11201 |
| 2023 | *Can describe the*  *benefits of diversity*  *in academia* | 0.696691285 | 0.372606405 | 1.86977807 | 6.15E-02 | 9.97E-02 | -0.033617269 | 1.42699984 | 2.0071008 | 0.9669415 | 4.166181 |
| 2023 | *Aware of*  *strategies to*  *increase diversity*  *in STEM* | 1.601726235 | 0.349006378 | 4.58938958 | 4.45E-06 | 6.96E-05 | 0.917673734 | 2.28577874 | 4.9615899 | 2.5034599 | 9.833341 |
| 2023 | *In my gp, students*  *Backgrounds*  *proportional*  *to U.S.* | -0.109228215 | 0.292762993 | -0.37309434 | 7.09E-01 | 7.70E-01 | -0.683043682 | 0.46458725 | 0.8965258 | 0.5050774 | 1.591357 |
| 2023 | *In my gp, faculty*  *Backgrounds*  *Proportional*  *to U.S.* | 0.088688914 | NaN | NaN | NaN | NaN | NaN | NaN | 1.0927407 | NaN | NaN |
| 2023 | *Diversity*  *initiatives unfair*  *to majority groups* | 0.750567906 | 0.397500828 | 1.88821721 | 5.90E-02 | 9.90E-02 | -0.028533717 | 1.52966953 | 2.1182026 | 0.9718695 | 4.616651 |
| 2023 | *Familiar with*  *diversity office(rs)*  *of my gp* | 1.461938844 | 0.332163069 | 4.40126848 | 1.08E-05 | 8.43E-05 | 0.810899229 | 2.11297846 | 4.3143162 | 2.2499303 | 8.272845 |
| 2023 | *I think about ways*  *my university*  *could oppose racism* | 1.198092972 | 0.3220839 | 3.7198164 | 1.99E-04 | 8.52E-04 | 0.566808528 | 1.82937742 | 3.3137914 | 1.7626327 | 6.230007 |
| 2024 | *Racism exists in*  *STEM training*  *Environments* | 0.130673933 | 0.365894597 | 0.35713545 | 7.21E-01 | 7.70E-01 | -0.586479477 | 0.84782734 | 1.1395961 | 0.5562822 | 2.334569 |
| 2024 | *Can identify my*  *racial biases in*  *everyday life* | 0.907050557 | 0.340425764 | 2.66445919 | 7.71E-03 | 1.51E-02 | 0.239816059 | 1.57428505 | 2.477006 | 1.2710153 | 4.827289 |
| 2024 | *Well-informed*  *about race as a*  *social construct* | 1.069688177 | 0.347526873 | 3.07800133 | 2.08E-03 | 5.16E-03 | 0.388535506 | 1.75084085 | 2.9144706 | 1.4748193 | 5.759443 |
| 2024 | *Confident to lead*  *discussion about*  *racism in science* | 1.430220445 | 0.33860953 | 4.22380446 | 2.40E-05 | 1.43E-04 | 0.766545766 | 2.09389512 | 4.1796205 | 2.1523188 | 8.116468 |
| 2024 | *Discussing*  *racism in science*  *belongs in graduate*  *training* | 0.690421509 | 0.393975707 | 1.75244691 | 7.97E-02 | 1.17E-01 | -0.081770877 | 1.4626139 | 1.9945561 | 0.9214831 | 4.31723 |
| 2024 | *Can describe the*  *benefits of diversity*  *in academia* | 0.670669421 | 0.340920135 | 1.96723324 | 4.92E-02 | 8.73E-02 | 0.002465957 | 1.33887288 | 1.955546 | 1.002469 | 3.814741 |
| 2024 | *Aware of*  *strategies to*  *increase*  *diversity in STEM* | 1.135037381 | 0.344167854 | 3.29791806 | 9.74E-04 | 3.05E-03 | 0.460468387 | 1.80960638 | 3.1112898 | 1.5848161 | 6.108043 |
| 2024 | *In my gp, students*  *Backgrounds*  *proportional to*  *U.S.* | 0.479911314 | 0.300969914 | 1.59454913 | 1.11E-01 | 1.49E-01 | -0.109989718 | 1.06981235 | 1.6159311 | 0.8958433 | 2.914832 |
| 2024 | *In my gp, faculty*  *backgrounds*  *proportional to U.S.* | 0.625270224 | 0.319263225 | 1.95847869 | 5.02E-02 | 8.73E-02 | -0.000485698 | 1.25102615 | 1.8687509 | 0.9995144 | 3.493926 |
| 2024 | *Diversity*  *initiatives unfair*  *to majority groups* | -0.314600554 | 0.352820361 | -0.89167346 | 3.73E-01 | 4.27E-01 | -1.006128462 | 0.37692735 | 0.7300804 | 0.3656318 | 1.457798 |
| 2024 | *Familiar with*  *diversity office(rs)*  *of my gp* | 1.135364288 | 0.350757534 | 3.23689209 | 1.21E-03 | 3.55E-03 | 0.447879521 | 1.82284906 | 3.1123071 | 1.5649901 | 6.189467 |
| 2024 | *I think about*  *ways my university*  *could oppose*  *racism* | 1.37441012 | 0.333041548 | 4.12684281 | 3.68E-05 | 1.92E-04 | 0.721648685 | 2.02717156 | 3.9527444 | 2.0578231 | 7.592581 |

Supplementary Table 8.

| **Question** | **Term** | **beta** | **SE** | **z** | **p** | **p_adj** |
| --- | --- | --- | --- | --- | --- | --- |
| *Racism exists in STEM training environments* | prepost:year2022 | 0.364324319 | 0.600012254 | 0.6071948 | 0.54372164 | 0.88972633 |
| *Racism exists in STEM training environments* | prepost:year2023 | 0.223876832 | 0.588047422 | 0.38071221 | 0.70341681 | 0.89009409 |
| *Racism exists in STEM training environments* | prepost:year2024 | -0.418814498 | 0.572993559 | -0.73092357 | 0.46482584 | 0.88641879 |
| *Can identify my racial biases in everyday life* | prepost:year2022 | 0.489902936 | 0.518348981 | 0.94512183 | 0.34459668 | 0.88610576 |
| *Can identify my racial biases in everyday life* | prepost:year2023 | 0.211213799 | 0.48237764 | 0.43785985 | 0.66148788 | 0.89009409 |
| *Can identify my racial biases in everyday life* | prepost:year2024 | 0.555192963 | 0.484056484 | 1.14695905 | 0.25139855 | 0.69618059 |
| *Well-informed about race as a social construct* | prepost:year2022 | 0.442576375 | 0.365728605 | 1.2101224 | 0.22623193 | 0.69618059 |
| *Well-informed about race as a social construct* | prepost:year2023 | 0.393636698 | 0.317542363 | 1.23963522 | 0.21511035 | 0.69618059 |
| *Well-informed about race as a social construct* | prepost:year2024 | -0.181256618 | 0.000839284 | -215.9656707 | 0 | 0 |
| *Confident to lead discussion about racism in science* | prepost:year2022 | 0.296856742 | 0.458213576 | 0.64785672 | 0.51707763 | 0.88641879 |
| *Confident to lead discussion about racism in science* | prepost:year2023 | -0.004798169 | 0.4266487 | -0.01124618 | 0.99102703 | 0.99102703 |
| *Confident to lead discussion about racism in science* | prepost:year2024 | 0.170048834 | 0.42485655 | 0.40025 | 0.68897239 | 0.89009409 |
| *Discussing racism in science belongs in graduate training* | prepost:year2022 | 0.714992333 | 0.611451533 | 1.16933607 | 0.24226826 | 0.69618059 |
| *Discussing racism in science belongs in graduate training* | prepost:year2023 | 0.097375162 | 0.561203182 | 0.17351142 | 0.86224945 | 0.91297001 |
| *Discussing racism in science belongs in graduate training* | prepost:year2024 | 0.712843384 | 0.570375099 | 1.24977999 | 0.21137993 | 0.69618059 |
| *Can describe the benefits of diversity in academia* | prepost:year2022 | -0.110186899 | 0.539811458 | -0.20412108 | 0.83825888 | 0.91297001 |
| *Can describe the benefits of diversity in academia* | prepost:year2023 | 0.251229432 | 0.50991922 | 0.49268477 | 0.62223534 | 0.89009409 |
| *Can describe the benefits of diversity in academia* | prepost:year2024 | 0.336147212 | 0.502160822 | 0.66940151 | 0.50323939 | 0.88641879 |
| *Aware of strategies to increase diversity in STEM* | prepost:year2022 | -0.691610229 | 0.480007148 | -1.44083319 | 0.14963181 | 0.69618059 |
| *Aware of strategies to increase diversity in STEM* | prepost:year2023 | -0.304937863 | 0.438502528 | -0.69540731 | 0.48680008 | 0.88641879 |
| *Aware of strategies to increase diversity in STEM* | prepost:year2024 | -0.757584617 | 0.445375938 | -1.70100033 | 0.08894293 | 0.69618059 |
| *In my gp, students backgrounds proportional to U.S.* | prepost:year2022 | 0.164320073 | 0.453366749 | 0.36244403 | 0.71702024 | 0.89009409 |
| *In my gp, students backgrounds proportional to U.S.* | prepost:year2023 | -0.130084673 | 0.420299828 | -0.30950446 | 0.75693782 | 0.90832538 |
| *In my gp, students backgrounds proportional to U.S.* | prepost:year2024 | 0.497468037 | 0.431462095 | 1.15298202 | 0.24891777 | 0.69618059 |
| *In my gp, faculty backgrounds proportional to U.S.* | prepost:year2022 | 0.111790216 | 0.48987907 | 0.22819962 | 0.81949106 | 0.91297001 |
| *In my gp, faculty backgrounds proportional to U.S.* | prepost:year2023 | -0.541842345 | 0.447987056 | -1.20950447 | 0.2264691 | 0.69618059 |
| *In my gp, faculty backgrounds proportional to U.S.* | prepost:year2024 | -0.023176601 | 0.445720818 | -0.05199802 | 0.95853027 | 0.98591685 |
| *Diversity initiatives unfair to majority groups* | prepost:year2022 | -0.697561137 | 0.58672184 | -1.18891285 | 0.23447396 | 0.69618059 |
| *Diversity initiatives unfair to majority groups* | prepost:year2023 | -0.654296099 | 0.533991281 | -1.2252936 | 0.22046462 | 0.69618059 |
| *Diversity initiatives unfair to majority groups* | prepost:year2024 | -1.642713964 | 0.527450169 | -3.1144439 | 0.00184292 | 0.03317256 |
| *Familiar with diversity office(rs) of my gp* | prepost:year2022 | -0.09148088 | 0.466003458 | -0.19630944 | 0.84436797 | 0.91297001 |
| *Familiar with diversity office(rs) of my gp* | prepost:year2023 | 0.344886408 | 0.435893839 | 0.79121652 | 0.42881765 | 0.88641879 |
| *Familiar with diversity office(rs) of my gp* | prepost:year2024 | -0.331438611 | 0.435964216 | -0.76024269 | 0.44710953 | 0.88641879 |
| *I think about ways my university could oppose racism* | prepost:year2022 | 0.340145755 | 0.469623551 | 0.7242945 | 0.46888495 | 0.88641879 |
| *I think about ways my university could oppose racism* | prepost:year2023 | 0.174096079 | 0.442489697 | 0.39344663 | 0.69398964 | 0.89009409 |
| *I think about ways my university could oppose racism* | prepost:year2024 | 0.214028773 | 0.440317995 | 0.48607773 | 0.62691205 | 0.89009409 |

Supplementary Table 9. Code Frequencies from all Subcodes in SPACE 2021-2024

| **Subcode** | **Frequency** | **Percentage** |
| --- | --- | --- |
| Foundational knowledge | 131 | 11.13 |
| Passive awareness | 82 | 6.97 |
| Application | 75 | 6.37 |
| Human dimension | 67 | 5.69 |
| Acad Solutions | 61 | 5.18 |
| Acad Issues | 58 | 4.93 |
| Sci Environ | 57 | 4.84 |
| Personal growth | 51 | 4.33 |
| Action | 50 | 4.25 |
| Identity awareness | 49 | 4.16 |
| Racism | 45 | 3.82 |
| Race in science | 42 | 3.57 |
| Integration | 40 | 3.40 |
| Gap | 35 | 2.97 |
| Diversity | 24 | 2.04 |
| Positive | 23 | 1.95 |
| Origins | 22 | 1.87 |
| Realization | 22 | 1.87 |
| Define race | 21 | 1.78 |
| Representation | 19 | 1.61 |
| Purpose | 19 | 1.61 |
| Roles | 17 | 1.44 |
| Recommend | 16 | 1.36 |
| Course goal | 15 | 1.27 |
| Negative | 15 | 1.27 |
| Miscellaneous | 12 | 1.02 |
| Caring | 12 | 1.02 |
| Competency | 11 | 0.93 |
| Enjoyment | 11 | 0.93 |
| Key word | 9 | 0.76 |
| Article | 8 | 0.68 |
| Memorable | 8 | 0.68 |
| Facilitator | 7 | 0.59 |
| Peers | 7 | 0.59 |
| Extrinsic | 6 | 0.51 |
| Amotivation | 5 | 0.42 |
| Learning to learn | 5 | 0.42 |
| Limitations | 4 | 0.34 |
| Utility value | 4 | 0.34 |
| Learning env | 3 | 0.25 |
| Activity | 3 | 0.25 |
| Resource | 2 | 0.17 |
| Contextual relevance | 2 | 0.17 |
| Integrate | 2 | 0.17 |
| Campus convo | 0 | 0.00 |
| Expectation | 0 | 0.00 |
| Intrinsic | 0 | 0.00 |
| Competency | 0 | 0.00 |
| **TOTAL** | **1177** | **100.00** |

Supplementary Table 10. Co-Occurrence of Fink’s Taxnomy With Other Subcodes (SPACE 2021-2024)

| **Code System** | **Foundational knowledge** | **Application** | **Integration** | **Human Dimension** | **Caring** | **Learning to Learn** |
| --- | --- | --- | --- | --- | --- | --- |
| Personal Experience > Peers | 0 | 1 | 0 | 3 | 1 | 0 |
| Personal Experience > Facilitator | 1 | 0 | 0 | 1 | 0 | 1 |
| Personal Experience > Article | 3 | 0 | 3 | 1 | 1 | 0 |
| Personal Experience > Activity | 1 | 0 | 1 | 2 | 0 | 0 |
| Personal Experience > Competency | 5 | 22 | 0 | 4 | 1 | 0 |
| Social > Define race | 19 | 0 | 2 | 1 | 0 | 1 |
| Social > Racism | 31 | 6 | 8 | 4 | 0 | 0 |
| Social > Race in science | 27 | 4 | 6 | 1 | 0 | 0 |
| Social > Diversity | 2 | 5 | 6 | 1 | 0 | 0 |
| Social > Resource | 1 | 1 | 0 | 0 | 0 | 1 |
| Social > Origins | 40 | 0 | 9 | 0 | 0 | 0 |
| Social > Miscellaneous | 6 | 1 | 2 | 1 | 0 | 0 |
| STEM Environment > Sci Environ | 31 | 6 | 4 | 9 | 1 | 0 |
| STEM Environment > Acad Issues | 32 | 3 | 12 | 16 | 1 | 0 |
| STEM Environment > Acad Solutions | 6 | 33 | 9 | 12 | 3 | 0 |
| Course Impact > Identity awareness | 10 | 7 | 8 | 32 | 3 | 0 |
| Course Impact > Passive awareness | 4 | 11 | 1 | 6 | 0 | 1 |
| Course Impact > Personal growth | 4 | 20 | 5 | 39 | 7 | 0 |
| Course Impact > Realization | 15 | 0 | 1 | 9 | 4 | 0 |
| Course Impact > Roles | 0 | 10 | 2 | 5 | 2 | 0 |
| Course Impact > Integrate | 0 | 2 | 0 | 0 | 0 | 0 |
| Course Impact > Action | 2 | 52 | 2 | 11 | 3 | 0 |
| Course Impact > Gap | 5 | 7 | 2 | 4 | 0 | 0 |
| Course Impact > Representation | 5 | 8 | 4 | 4 | 1 | 0 |

Supplementary Table 11.

| **Question** | **beta** | **SE** | **z** | **p** | **p_adj** | **Outcome** | **CI_lower** | **CI_upper** | **odds_ratio** | **OR_lower** | **OR_upper** |
| --- | --- | --- | --- | --- | --- | --- | --- | --- | --- | --- | --- |
| *How identities*  *influence*  *experience in*  *higher education*  *and STEM* | 3.722989 | 0.311292 | 11.959797 | 5.77E-33 | 5.19E-32 | Knowledge | 3.112856 | 4.333121 | 41.3879 | 22.485178 | 76.18167 |
| *Barriers to*  *inclusion in higher education*  *and STEM* | 3.892269 | 0.4326112 | 8.997152 | 2.32E-19 | 1.04E-18 | Knowledge | 3.044351 | 4.740187 | 49.02199 | 20.996402 | 114.45561 |
| *Impact of biases*  *on individuals,*  *organizations,*  *society* | 3.262946 | 0.3804211 | 8.577196 | 9.72E-18 | 2.92E-17 | Knowledge | 2.517321 | 4.008572 | 26.1264 | 12.395344 | 55.06816 |
| *Use inclusive*  *language* | 3.018003 | 0.4360688 | 6.920932 | 4.49E-12 | 6.73E-12 | Ability | 2.163308 | 3.872697 | 20.4504 | 8.699867 | 48.07188 |
| *Embrace unique*  *perspectives* | 2.873238 | 0.4422222 | 6.497273 | 8.18E-11 | 8.18E-11 | Ability | 2.006483 | 3.739994 | 17.69422 | 7.437113 | 42.09772 |
| *Open mindset of*  *continous*  *learning;*  *learn from*  *mistakes* | 2.526538 | 0.3886227 | 6.501261 | 7.96E-11 | 8.18E-11 | Ability | 1.764837 | 3.288238 | 12.51012 | 5.840621 | 26.79561 |
| *Speak out against harmful*  *Language* | 3.27197 | 0.4257384 | 7.685399 | 1.53E-14 | 3.43E-14 | Ability | 2.437522 | 4.106417 | 26.36321 | 11.44465 | 60.72873 |
| *Advocate for*  *opportunities*  *for others* | 3.221232 | 0.4863712 | 6.622992 | 3.52E-11 | 4.53E-11 | Ability | 2.267945 | 4.17452 | 25.05899 | 9.65953 | 65.00863 |
| *Facilitate an*  *environment*  *where all voices*  *are valued* | 2.484329 | 0.3578245 | 6.942871 | 3.84E-12 | 6.73E-12 | Ability | 1.782993 | 3.185665 | 11.99307 | 5.947633 | 24.18337 |

Supplemental Table 12. Code Frequencies from all Subcodes in RBAFA 2024-2025

| **Subcode** | **Frequency** | **Percentage** |
| --- | --- | --- |
| Origins | 30 | 14.22 |
| Foundational knowledge | 29 | 13.74 |
| Competency | 22 | 10.43 |
| Article | 17 | 8.06 |
| Positive | 17 | 8.06 |
| Application | 14 | 6.64 |
| Activity | 10 | 4.74 |
| Human dimension | 8 | 3.79 |
| Enjoyment | 7 | 3.32 |
| Acad Solutions | 6 | 2.84 |
| Identity awareness | 5 | 2.37 |
| Integration | 5 | 2.37 |
| Purpose | 5 | 2.37 |
| Action | 5 | 2.37 |
| Peers | 4 | 1.90 |
| Negative | 3 | 1.42 |
| Facilitator | 3 | 1.42 |
| Realization | 3 | 1.42 |
| Personal growth | 3 | 1.42 |
| Memorable | 2 | 0.95 |
| Amotivation | 2 | 0.95 |
| Representation | 2 | 0.95 |
| Passive awareness | 2 | 0.95 |
| Key word | 1 | 0.47 |
| Miscellaneous | 1 | 0.47 |
| Caring | 1 | 0.47 |
| Acad Issues | 1 | 0.47 |
| Define race | 1 | 0.47 |
| Roles | 1 | 0.47 |
| Utility value | 1 | 0.47 |
| Academia | 0 | 0.00 |
| Learning env | 0 | 0.00 |
| Gap | 0 | 0.00 |
| Resource | 0 | 0.00 |
| Intrinsic | 0 | 0.00 |
| Extrinsic | 0 | 0.00 |
| Diversity | 0 | 0.00 |
| Expectation | 0 | 0.00 |
| Integrate | 0 | 0.00 |
| Race in science | 0 | 0.00 |
| Useful | 0 | 0.00 |
| Contextual relevance | 0 | 0.00 |
| Course goal | 0 | 0.00 |
| Recommend | 0 | 0.00 |
| Racism | 0 | 0.00 |
| Sci Environ | 0 | 0.00 |
| Limitations | 0 | 0.00 |
| Learning to learn | 0 | 0.00 |
| Campus convo | 0 | 0.00 |
| **TOTAL** | **211** | **100.00** |

Supplementary Table 13.

| ***Question*** | **beta** | **SE** | **z** | **p** | **p_adj** | **CI_lower** | **CI_upper** | **odds_ratio** | **OR_lower** | **OR_upper** |
| --- | --- | --- | --- | --- | --- | --- | --- | --- | --- | --- |
| *Distinguish between race, ethnicity, ancestry* | 2.290125 | 0.3470189 | 6.599423 | 4.13E-11 | 5.31E-11 | 1.6099675 | 2.970282 | 9.876167 | 5.002648 | 19.497408 |
| *Describe origins of race in STEM and U.S.* | 2.671288 | 0.3419472 | 7.811989 | 5.63E-15 | 5.07E-14 | 2.0010713 | 3.341504 | 14.458578 | 7.396976 | 28.261614 |
| *Identify incorrect use of race in scientific studies* | 2.204761 | 0.3153954 | 6.990468 | 2.74E-12 | 4.11E-12 | 1.5865864 | 2.822936 | 9.068087 | 4.887038 | 16.826185 |
| *Describe persistent differences in funding, hiring, and mentoring* | 2.447651 | 0.3284638 | 7.451814 | 9.21E-14 | 4.14E-13 | 1.8038621 | 3.09144 | 11.561159 | 6.073057 | 22.008751 |
| *Describe benefits of visability and participation of diverse scientists* | 1.121488 | 0.2846315 | 3.94014 | 8.14E-05 | 8.14E-05 | 0.5636102 | 1.679366 | 3.069418 | 1.757004 | 5.362153 |
| *Discuss how to address differences in career outcomes* | 2.308004 | 0.3147333 | 7.333206 | 2.25E-13 | 6.74E-13 | 1.6911265 | 2.924881 | 10.054334 | 5.425589 | 18.632008 |
| *Describe ways to support junior scientists from various backgrounds* | 1.997586 | 0.3040892 | 6.56908 | 5.06E-11 | 5.70E-11 | 1.4015715 | 2.593601 | 7.371243 | 4.061578 | 13.37786 |
| *Identify ways to increase STEM success for everyone* | 2.133066 | 0.3037568 | 7.022283 | 2.18E-12 | 3.93E-12 | 1.5377027 | 2.728429 | 8.440706 | 4.653887 | 15.308821 |
| *Think of ways my university can improve mentoring, teaching, lab culture* | 2.275445 | 0.3198976 | 7.113041 | 1.14E-12 | 2.55E-12 | 1.6484455 | 2.902444 | 9.732247 | 5.198892 | 18.218621 |

Supplementary Table 14. Summary of Different Approaches Tested in SPACE Course Design

| ***Approach*** | **Years Utilized** | **Advantages** | **Constraints** |
| --- | --- | --- | --- |
| *Discuss summaries of relevant articles (jigsaw)* | 2021-2026 | "Focuses conversation on materials, not students' personal experiences Opportunity to read non-scientific literature Students have ownership to read the article so they can teach their peers" | "prepost-intensive (60-90 minutes) Instructors should create groups in which there are multiple students of marginalized identities Courses may need to provide accountability mechanisms so students read their articles before class" |
| *Faculty without connection to content are facilitators* | 2021 | Can be easier to recruit faculty already connected to a course | They may need help developing and utilizing facilitation skills for challenging topics connected to identities |
| *Students profile researchers in their field of underrepresented identities* | 2021 | "Students broaden their view of researchers in their field Students may find researchers of shared experiences or identities whom they could approach for mentorship" | Databases now exist to increase the visibility of researchers from different groups (i.e. 500 Queer Scientists, Index of Inspiring Black Scientists, Atlas of Inspiring Hispanic/Latinx Scientists) |
| *External speakers are facilitators* | 2022-2023 | "Strong expertise Experienced facilitators Can offer guidance on design of classes" | "Financially intensive External experts can have limited bandwidth and scheduling Speakers may prefer lecturing to active learning" |
| *Separate discussions for students of particular identities (caucusing)* | 2022 | Protected space for students to speak more freely | "Should be led by expert facilitators Students from historically well-represented groups may need more structure for conversations" |
| *Panel of faculty with relevant expertise* | 2024 | "Variety of voices and perspectives Uplifting faculty with particular expertise" | "Recruiting appropriately diverse panels can be challenging (minority tax) Faculty with relevant expertise may feel exposed by federal policy changes" |
| *Biomedical PhD students (past participants) are facilitators* | 2024-2025 | "Current participating students can sometimes connect better with a near-peer Professional development opportunity for facilitating students" | Facilitating students may need help developing and utilizing facilitation skills for challenging topics connected to identities |
| *Social science PhD students are facilitators* | 2024-2026 | "Social science PhD students bring strong expertise and often experience teaching on topics of race and gender Professional development opportunity for facilitating students PhD students may be easier to schedule compared to faculty" | Potential year-to-year turnover as PhD students progress in their programs |
| *Students analyze events related to race/ethnicity in American history* | 2024-2026 | Acknowledgment that many students had not previously learned about these events (leveling the conversation) | International students may have the least prior knowledge, so be sure that grading (if any) is equitable |

Supplementary Table 15. Comparison of top 10 most common codes 2021 - 2024

| 2021 | Frequency | 2022 | Frequency | 2023 | Frequency | 2024 | Frequency |
| --- | --- | --- | --- | --- | --- | --- | --- |
| **Passive awareness*** | **42** | **Passive awareness*** | **17** | **Acad Solutions**** | **16** | **Passive awareness*** | **12** |
| **Sci Environ**** | **39** | **Personal growth*** | **8** | **Acad Issues**** | **14** | **Action*** | **12** |
| **Acad Solutions**** | **32** | **Acad Issues**** | **8** | **Action*** | **12** | **Race in science** | **11** |
| Racism | 30 | Positive | 7 | **Personal growth*** | **11** | **Personal growth*** | **10** |
| Race in science | 30 | **Sci Environ**** | 7 | **Passive awareness*** | **11** | **Gap*** | **9** |
| **Acad Issues**** | **29** | Recommend | 6 | **Identity awareness*** | **10** | Define race | 8 |
| **Identity awareness*** | **27** | Purpose | 6 | Purpose | 8 | **Identity awareness*** | **8** |
| **Personal growth*** | **22** | **Acad Solutions**** | **6** | **Gap*** | **8** | **Sci Environ**** | **7** |
| **Action*** | **21** | Competency | 6 | Racism | 7 | **Acad Issues**** | **7** |
| Diversity | 21 | **Gap*** | **6** | Realization | 6 | **Acad Solutions**** | **7** |

**Table footnotes:**

Bold: codes with overlap in across 3 or more years

Course Impact = *

STEM Environment = **

Supplementary Table 16. Comparison of All Code Frequences Across all Years

| **Parent Code** | **Subcode** |  | **2021** | **2022** | **2023** | **2024** |
| --- | --- | --- | --- | --- | --- | --- |
| General |  |  | 20 | 25 | 16 | 20 |
|  | Positive |  | 5 | 7 | 6 | 5 |
|  | Negative |  | 4 | 5 | 3 | 3 |
|  | Recommend |  | 3 | 6 | 1 | 6 |
|  | Course goal |  | 8 | 3 | 2 | 2 |
|  | Expectation |  | 0 | 0 | 0 | 0 |
|  | Memorable |  | 0 | 4 | 2 | 2 |
|  | Limitations |  | 0 | 0 | 2 | 2 |
| Personal Experience |  |  | 9 | 12 | 8 | 10 |
|  | Learning env |  | 2 | 0 | 0 | 1 |
|  | Peers |  | 2 | 1 | 3 | 1 |
|  | Facilitator |  | 0 | 4 | 2 | 1 |
|  | Article |  | 2 | 1 | 1 | 4 |
|  | Activity |  | 0 | 0 | 2 | 1 |
|  | Competency |  | 3 | 6 | 0 | 2 |
| Social |  |  | 110 | 13 | 18 | 27 |
|  | Define race |  | 11 | 0 | 2 | 8 |
|  | Racism |  | 30 | 4 | 7 | 4 |
|  | Race in science |  | 30 | 0 | 1 | 11 |
|  | Diversity |  | 21 | 1 | 1 | 1 |
|  | Resource |  | 2 | 0 | 0 | 0 |
|  | Origins |  | 12 | 5 | 2 | 3 |
|  | Miscellaneous |  | 4 | 3 | 5 | 0 |
| STEM Environment |  |  | 100 | 21 | 34 | 21 |
|  | Sci Environ |  | 39 | 7 | 4 | 7 |
|  | Acad Issues |  | 29 | 8 | 14 | 7 |
|  | Acad Solutions |  | 32 | 6 | 16 | 7 |
| Course Impact |  |  | 152 | 44 | 65 | 66 |
|  | Identity awareness |  | 27 | 4 | 10 | 8 |
|  | Passive awareness |  | 42 | 17 | 11 | 12 |
|  | Personal growth |  | 22 | 8 | 11 | 10 |
|  | Realization |  | 8 | 3 | 6 | 5 |
|  | Roles |  | 5 | 1 | 5 | 6 |
|  | Integrate |  | 1 | 0 | 1 | 0 |
|  | Campus convo |  | 0 | 0 | 0 | 0 |
|  | Action |  | 21 | 5 | 12 | 12 |
|  | Gap |  | 12 | 6 | 8 | 9 |
|  | Representation |  | 14 | 0 | 1 | 4 |
| Motivation |  |  | 4 | 1 | 4 | 2 |
|  | Intrinsic |  | 0 | 0 | 0 | 0 |
|  | Extrinsic |  | 1 | 1 | 3 | 1 |
|  | Amotivation |  | 3 | 0 | 1 | 1 |
| Task Value |  |  | 1 | 12 | 11 | 10 |
|  | Enjoyment |  | 0 | 4 | 2 | 5 |
|  | Utility value |  | 1 | 2 | 1 | 0 |
|  | Purpose |  | 0 | 6 | 8 | 5 |
| Fink's |  |  | 177 | 39 | 60 | 54 |
|  | Foundational knowledge |  | 82 | 17 | 14 | 18 |
|  | Application |  | 33 | 10 | 17 | 15 |
|  | Integration |  | 21 | 3 | 10 | 6 |
|  | Human dimension |  | 35 | 7 | 13 | 12 |
|  | Caring |  | 3 | 2 | 4 | 3 |
|  | Learning to learn |  | 3 | 0 | 2 | 0 |
| Miscellaneous |  |  | 10 | 6 | 7 | 5 |
|  | Key word |  | 7 | 2 | 0 | 0 |
|  | Unclear |  | 2 | 0 | 0 | 2 |
