## Supplementary Figures for "SPACE to Grow: Introducing a Class Series for Biomedical PhD Students to Explore the Social Side of Science"

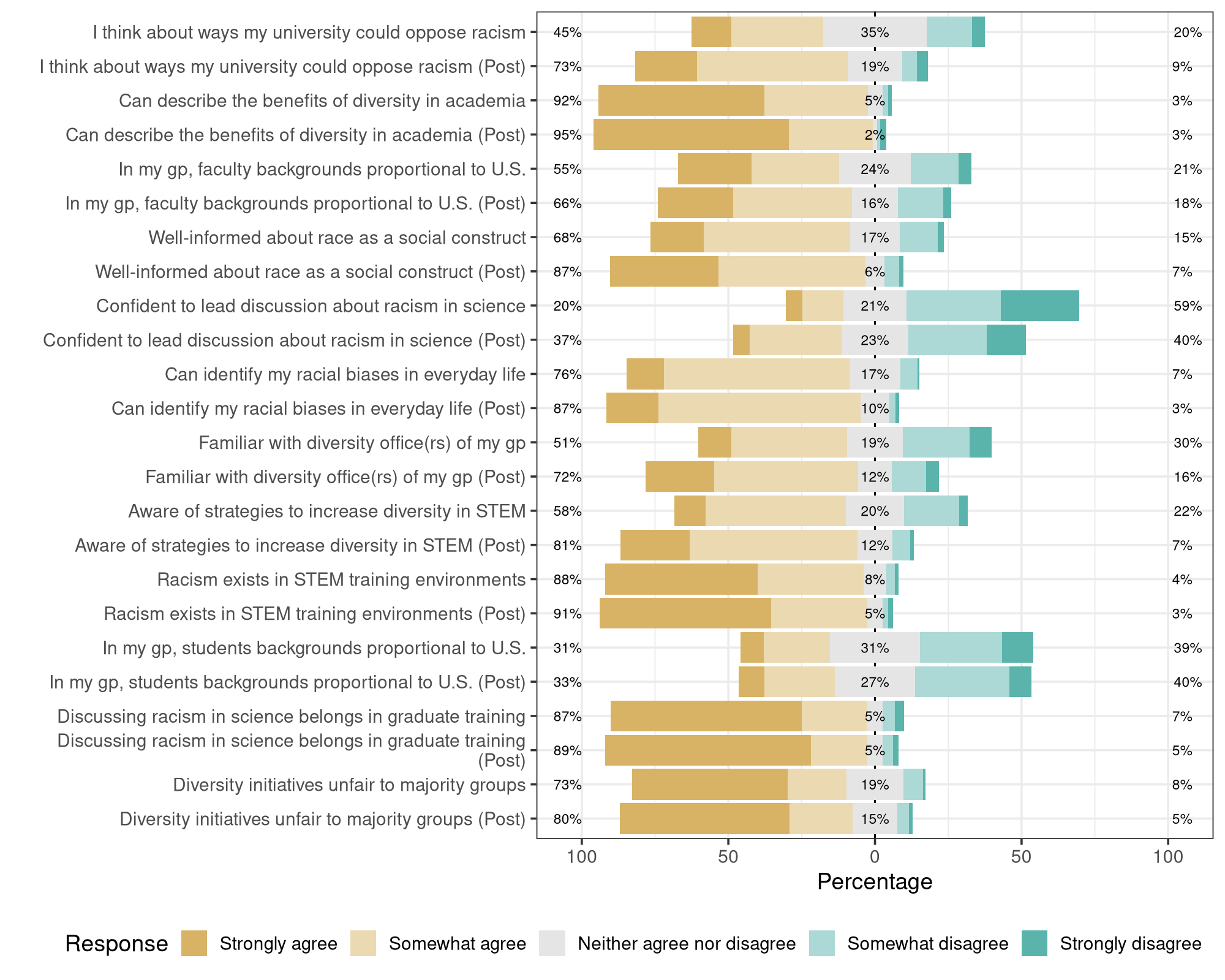
Figure 1. Pre- and post-survey response distributions for Survey A. Likert-scale responses to survey questions are shown with pre-survey responses directly above post-survey responses. Dark orange represents “Strongly agree,” light orange “Somewhat agree,” gray “Neither agree nor disagree,” light blue “Somewhat disagree,” and dark blue “Strongly disagree.” Left-side numeric values indicate the percentage of respondents who strongly or somewhat agreed, center values indicate neutral responses, and right-side values indicate the percentage who somewhat or strongly disagreed. Abbreviation: gp, graduate program.

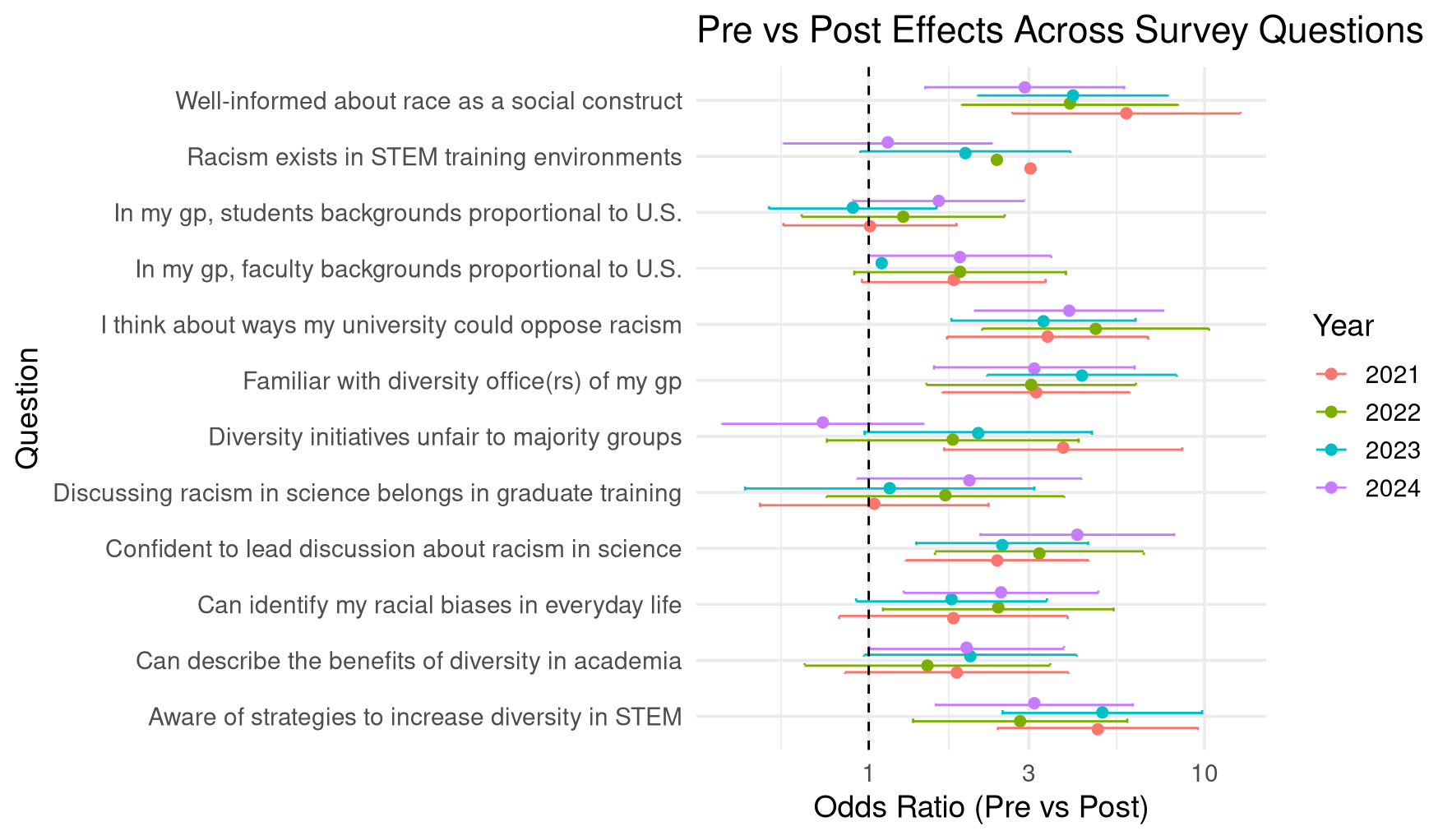
Figure 2: Forest plot depicting odds ratios with 95% confidence intervals for pre vs post SPACE survey A data stratified by year. Odds ratios are from 1 to 5 on the x-axis, and individual survey questions are on the y-axis. Ordinal mixed-effects models controlled for random effects of student. The results are color coded by year. The three points without standard errors had model fits with un-defined variance-covariance matrixes, so uncertainty estimates could not be reliably computed. Abbreviation: gp, graduate program.

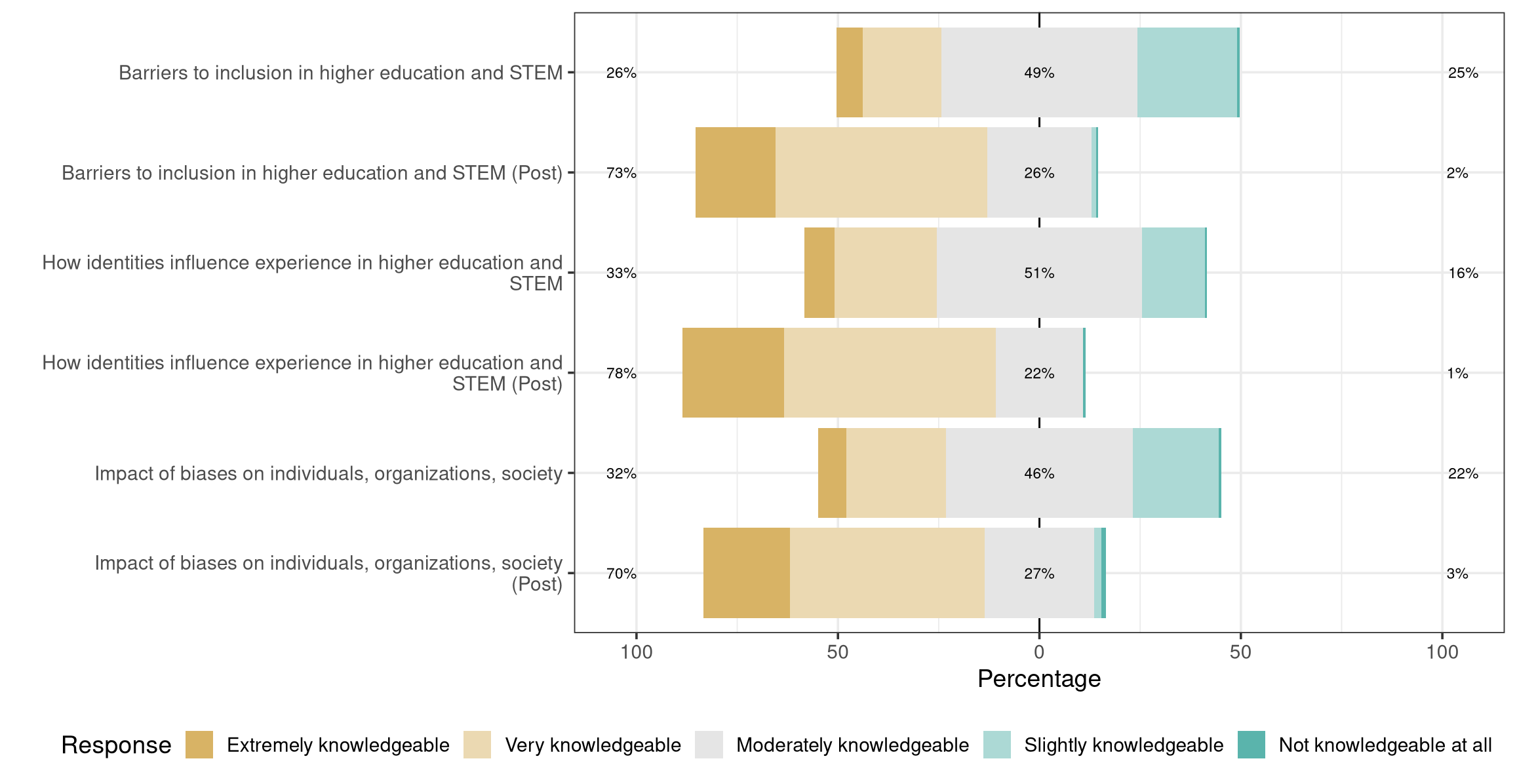

Figure 3. Survey response distributions for Survey B questions pertaining to how students rate their knowledge before and after the class. Likert-scale responses to survey questions are shown with pre-survey responses directly above post-survey responses. Dark orange represents “Extremely Knowledgeable,” light orange “Very Knowledgeable,” gray “Moderately Knowledgeable,” light blue “Slightly Knowledgeable,” and dark blue “Not at all Knowledgeable.” Left-side numeric values indicate the percentage of respondents who felt extremely or very knowledgeable center values indicate moderate responses, and right-side values indicate the percentage who felt slightly or not at all knowledgeable.

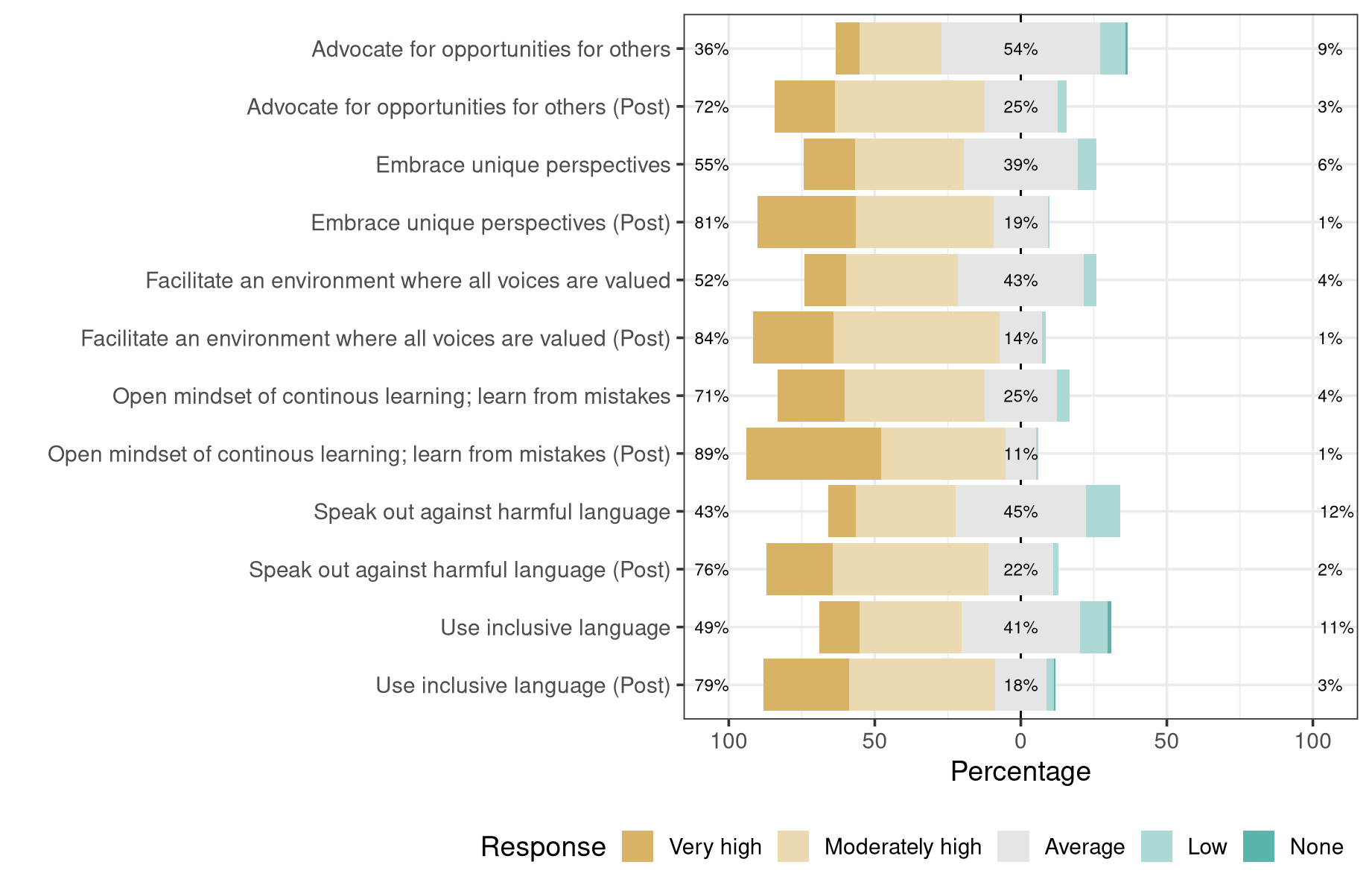

Figure 4. Survey response distributions for Survey B questions pertaining to how students rate their ability before and after the class. Likert-scale responses to survey questions are shown with pre-survey responses directly above post-survey responses. Dark orange represents “Very high,” light orange “Moderately high,” gray “Average,” light blue “Low,” and dark blue “None.” Left-side numeric values indicate the percentage of respondents who felt they had very or moderately high ability, center values indicate average ability responses, and right-side values indicate the percentage who felt they had low or no ability.

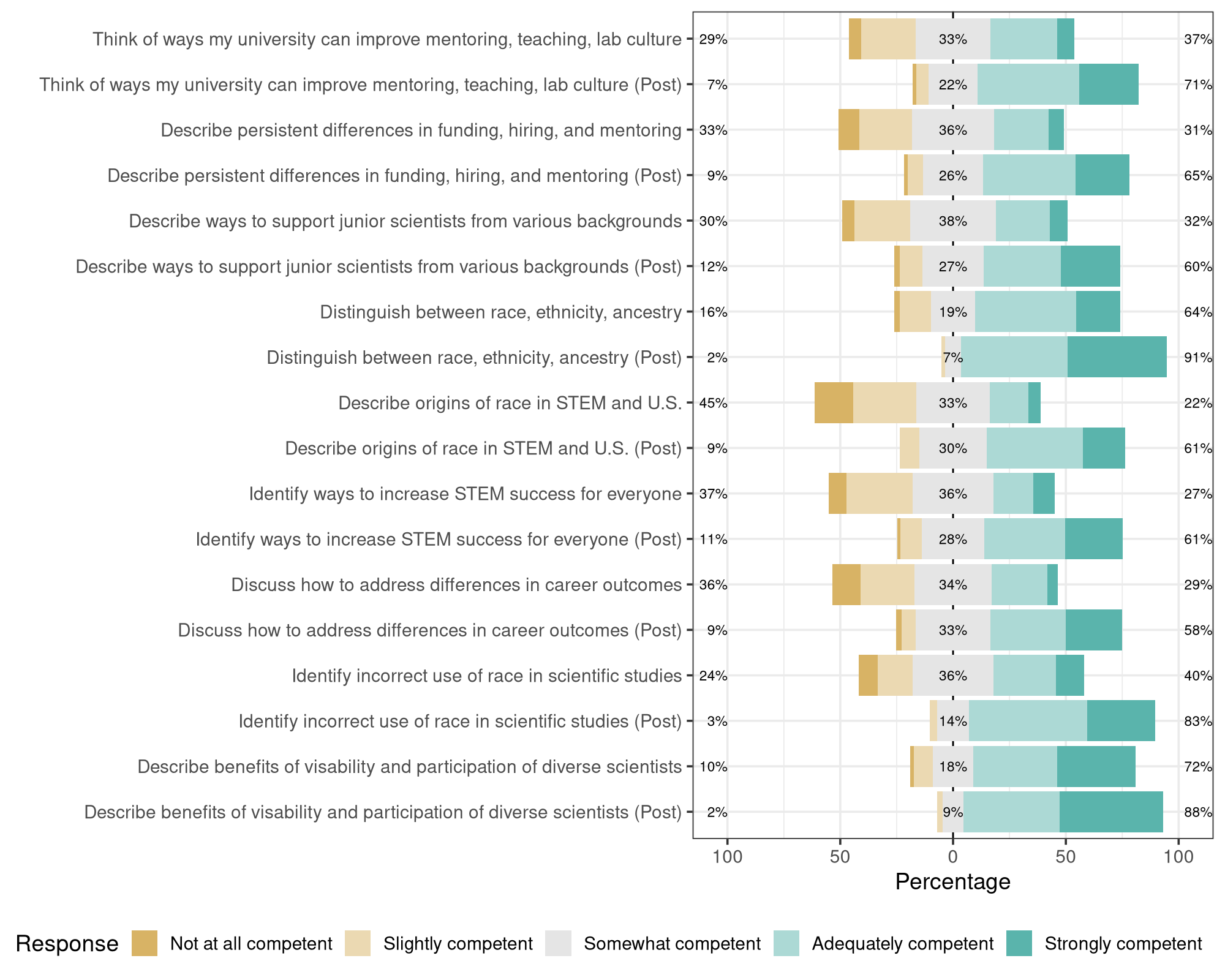
Figure 5. Pre- and post-survey response distributions for Survey C. Likert-scale responses to survey questions are shown with pre-survey responses directly above post-survey responses. Dark orange represents “Not at all competent,” light orange “Slightly competent” gray “Somewhat competent,” light blue “Adequately competent,” and dark blue “Strongly competent.” Left-side numeric values indicate the percentage of respondents who indicated “Not at all competent” or “Slightly competent,” center values indicate "Somewhat competent" responses, and right-side values indicate the percentage of respondents who indicated “Adequately competent” or “Strongly competent.”

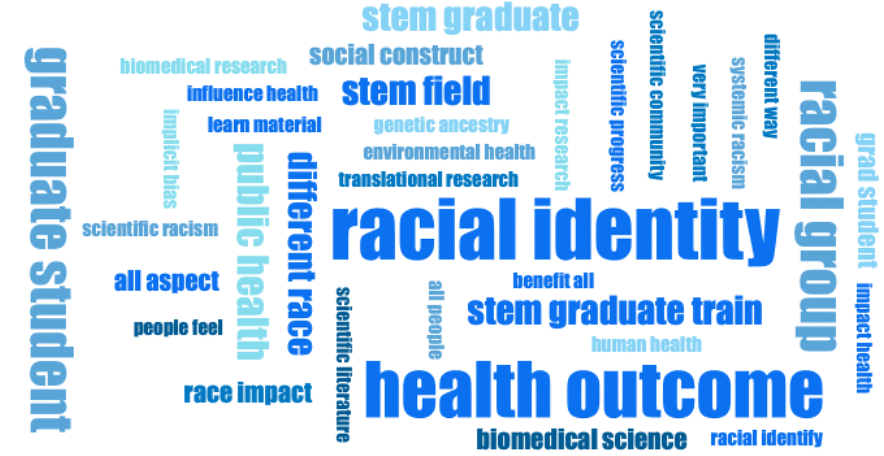

Figure 6. Word cloud of all free-text responses submitted to Survey C. Phrase length limited (two to three words). Size denotes frequency, with the more frequent phrases having a larger font size (largest is in the center). Students answered the free-response question “Do you feel that topics on race in biology should be discussed during STEM graduate training? Please explain more.” (n=138).
