## Supplementary material for "SPACE to Grow: Introducing a Class Series for Biomedical PhD Students to Explore the Social Side of Science": Archive Materials

### Supplemental Materials

Here we include some of the teaching materials used in the SPACE modules.

### Learning Objectives

#### Module 1: Genetic Ancestry

- Establish ground rules to create a welcoming environment supporting discussion
- Review the history of progress in STEM education and research in the U.S.
- Examine scientific studies using race as a variable in data interpretation
- Distinguish between race, ethnicity, and genetic similarity in biology

#### Module 2: STEM Training and Mentorship

- Identify career development needs of scientists at different career stages
- Identify strategies that increase success for early career scientists
- Assess the outcomes of projects designed to strengthen STEM training
- Reflect on how to apply evidence-based practices in training junior scientists

### Module 1: Timeline Activity

Students gathered into groups of 5-6, and they were provided with a collection of 10-12 historical events. They were first asked to place these events in chronological order using only their collective knowledge. After asking a facilitator to evaluate their first attempt, they were allowed to consult the internet for their second attempt. Lastly, they discussed as a group what was unexpected on their timeline, whether they thought this was an easy or difficult task, and why they thought it was easy/difficult.

### Timeline: Group A

Place these events in the order that they happened in history from earliest to most recent. If you don’t get them all right on the first try, feel free to use the Internet. Some dates have been provided to help.

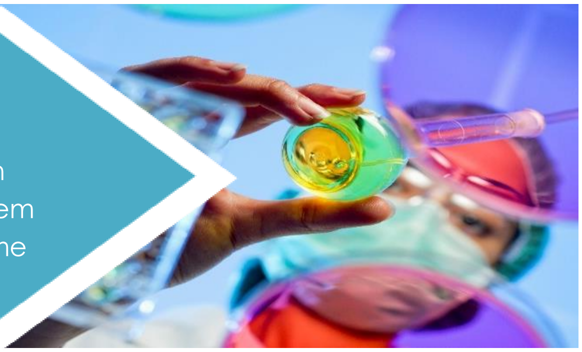

#### Group’s Events to Order

| | | |
|---|---|---|
| **The University of North Carolina Opens (1789)**<br><br>UNC is founded as the first public university in the United States | **13th Amendment (1865)**<br><br>Amendment ends slavery and involuntary servitude, except as punishment for a crime | **Eugenics Record Office Closes**<br><br>National public support for eugenics fell due to the atrocities committed by Nazi Germany |
| **Havasupai Nation Research Begins**<br><br>Researchers begin collecting DNA samples for genetic research on Type 2 Diabetes among the Havasupai Nation. The samples are then used to study schizophrenia, migration, and inbreeding without expanded consent. | **NIH Terminates Many Research and Training Grants Supporting Trainees from UR Groups (2025)**<br><br>Specific terms were used to target and terminate funding intended to support social groups underrepresented in the sciences, such as specific racial/ethnic groups, individuals with disabilities, individuals from disadvantaged backgrounds, and women | **J. Marion Sims**<br><br>The “Father of Modern Gynecology” begins conducting unanesthetized surgeries on enslaved Black women to attempt to cure the obstetric fistula |
| **Havasupai Tribe Settles Lawsuit Against Arizona State University**<br><br>ASU's Diabetes Project collected DNA samples from tribe members to study genetic links to diabetes, but the samples were also used to study mental health conditions, migration, and intermarriage (taboo topics for the tribe) without their consent | **GSK Sponsors Medical Trials on Children**<br><br>GlaxoSmithKline funded at least 4 medical trials with HIV-positive Latinx and Black children whose parents were unavailable to consent. The studies were to test the safety and tolerance of HIV drugs. | **Albert Bunker**<br><br>The first (known) Asian American student at UNC arrives on campus. Demographics records were often incomplete at this time. |
| **HeLa Cells**<br><br>First human cells successfully cloned. They're put into mass production and distributed around the world. | | |

### Timeline: Group A

| First Attempt (from earliest to most recent) | Second Attempt (from earliest to most recent) |
| --- | --- |

### Timeline: Group A (Key)

Place these events in the order that they happened in history from earliest to most recent. If you don’t get them all right on the first try, feel free to use the Internet. Some dates have been provided to help.

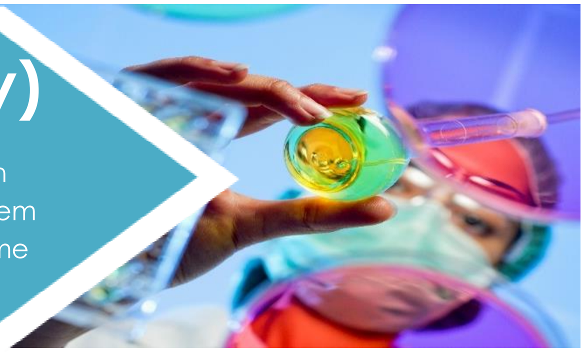

| Correct Timeline (from earliest to most recent) |
| --- |
| **The University of North Carolina Opens (1789)** |
| **J. Marion Sims (1845)** |
| **13th Amendment (1865)** |
| **Albert Bunker (1878)** |
| **Eugenics Record Office Closes (1939)** |
| **HeLa Cells (1955)** |
| **Havasupai Nation Research Begins (1989)** |
| **GSK Sponsors Medical Trials on Children (2004)** |
| **Havasupai Tribe Settles Lawsuit Against Arizona State University (2010)** |
| **NIH Terminates Many Research and Training Grants Supporting Trainees from UR Groups (2025)** |

### Timeline: Group B

Place these events in the order that they happened in history from earliest to most recent. If you don’t get them all right on the first try, feel free to use the Internet. Some dates have been provided to help.

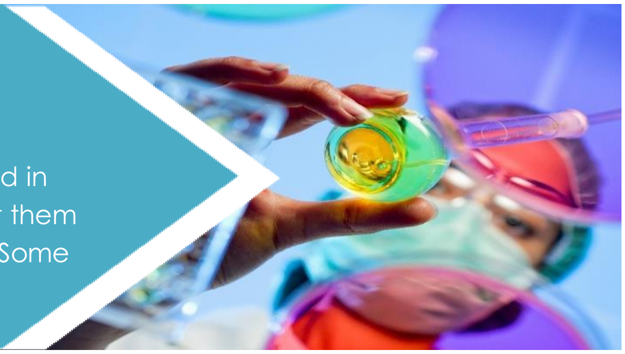

#### Group’s Events to Order

| | | |
|---|---|---|
| **The University of North Carolina Opens (1789)**<br><br>UNC is founded as the first public university in the United States | **13th Amendment (1865)**<br><br>Amendment ends slavery and involuntary servitude, except as punishment for a crime | **Eugenics Record Office Closes**<br><br>National public support for eugenics fell due to the atrocities committed by Nazi Germany |
| **United States v Bhagat Singh Thind**<br><br>The Supreme Court unanimously decided an Indian immigrant was not white, citing common understanding of ""white"" rather than a scientific definition | **NIH Terminates Many Research and Training Grants Supporting Trainees from UR Groups (2025)**<br><br>Specific terms were used to target and terminate funding intended to support social groups underrepresented in the sciences, such as specific racial/ethnic groups, individuals with disabilities, individuals from disadvantaged backgrounds, and women | **NIH Expands Definition of "Underrepresented"**<br><br>Acknowledging that many other groups are still underrepresented in the sciences, the NIH expands the definition to include specific racial/ethnic groups, individuals with disabilities, individuals from disadvantaged backgrounds, and women |
| **Shinzaburo Mogi**<br><br>The first (known) international student at UNC arrives to campus from Tokyo. Demographics records were often incomplete at this time. | **Crania Americana**<br><br>Samuel George Morton publishes a book claiming that Caucasians had the biggest brains and were therefore more intelligent than any other race | **Takao Ozawa v United States**<br><br>A Japanese American living in the US for 20 years argued that he was white because he had pale skin. The Supreme Court unanimously decided that ""free white persons"" meant being Caucasian and not Asiatic, citing ""scientific"" reasons. |
| **NIH Diversity Supplements**<br><br>To address issues of underrepresentation in the sciences, the NIH begins offering supplemental funds to existing grants so a PI can provide research opportunities to qualifying trainees. | | |

### Timeline: Group B

| First Attempt (from earliest to most recent) | Second Attempt (from earliest to most recent) |
| --- | --- |

### Timeline: Group B (Key)

Place these events in the order that they happened in history from earliest to most recent. If you don’t get them all right on the first try, feel free to use the Internet. Some dates have been provided to help.

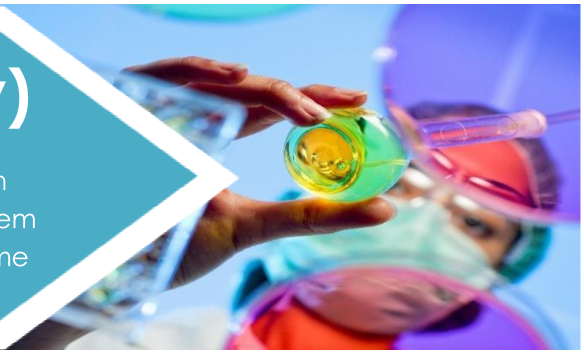

| Correct Timeline (from earliest to most recent) |
| --- |
| **The University of North Carolina Opens (1789)** |
| **Crania Americana (1839)** |
| **13th Amendment (1865)** |
| **Shinzaburo Mogi (1893)** |
| **Takao Ozawa v United States (1922)** |
| **United States v Bhagat Singh Thind (1923)** |
| **Eugenics Record Office Closes (1939)** |
| **NIH Diversity Supplements (1989)** |
| **NIH Expands Definition of "Underrepresented" (2019)** |
| **NIH Terminates Many Research and Training Grants Supporting Trainees from UR Groups (2025)** |

### Timeline: Group C

Place these events in the order that they happened in history from earliest to most recent. If you don’t get them all right on the first try, feel free to use the Internet. Some dates have been provided to help.

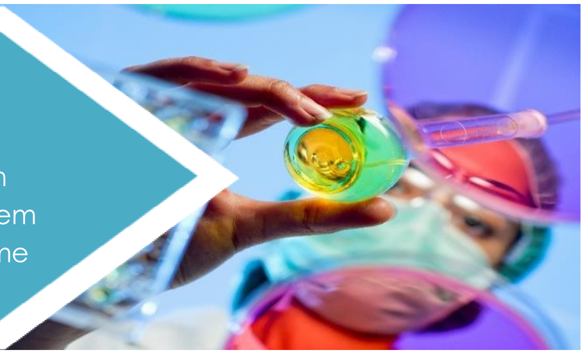

#### Group’s Events to Order

| | | |
|---|---|---|
| **The University of North Carolina Opens (1789)**<br><br>UNC is founded as the first public university in the United States | **13th Amendment (1865)**<br><br>Amendment ends slavery and involuntary servitude, except as punishment for a crime | **The Tuskegee Syphilis Study Ends**<br><br>The study was under the direction of the United States Public Health Service and the CDC, studying the progression of the disease in nearly 400 Black men without treating them or telling them why they were sick |
| **American Society of Human Genetics Apology**<br><br>ASHG issues a formal apology for the role early leaders played in the development of the eugenics movement | **NIH Terminates Many Research and Training Grants Supporting Trainees from UR Groups (2025)**<br><br>Specific terms were used to target and terminate funding intended to support social groups underrepresented in the sciences, such as specific racial/ethnic groups, individuals with disabilities, individuals from disadvantaged backgrounds, and women | **NC Stops State Eugenics Program**<br><br>Over 7,600 people had been forcibly sterilized in the state, 60% of whom were Black women |
| **NC Passes a Sterilization Law**<br><br>The state began to forcibly sterilize individuals deemed unfit as part of a eugenics program | **California Sterilization Case**<br><br>An investigative report finds that, over five recent years, 148 women were sterilized without proper care in California State Prisons | **NC Governor Apologizes to Sterilization Victims**<br><br>Gov. Easley issues a formal apology, though it would be another 11 years before victims would receive monetary compensation |
| **Eugenics Record Office Closes**<br><br>National public support for eugenics fell due to the atrocities committed by Nazi Germany | | |

### Timeline: Group C

| First Attempt (from earliest to most recent) | Second Attempt (from earliest to most recent) |
| --- | --- |

### Timeline: Group C (Key)

Place these events in the order that they happened in history from earliest to most recent. If you don’t get them all right on the first try, feel free to use the Internet. Some dates have been provided to help.

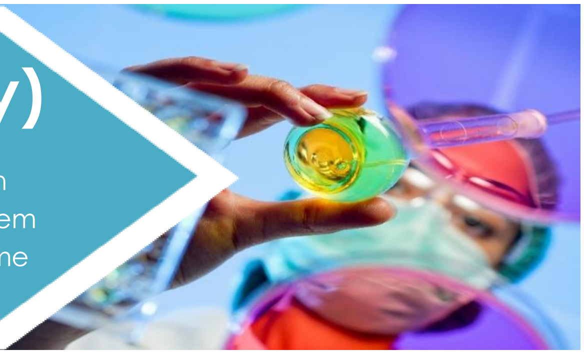

| Correct Timeline (from earliest to most recent) |
| --- |
| **The University of North Carolina Opens (1789)** |
| **13th Amendment (1865)** |
| **NC Passes a Sterilization Law (1933)** |
| **Eugenics Record Office Closes (1939)** |
| **The Tuskegee Syphilis Study Ends (1972)** |
| **NC Stops State Eugenics Program (1973)** |
| **NC Governor Apologizes to Sterilization Victims (2002)** |
| **California Sterilization Case (2013)** |
| **American Society of Human Genetics Apology (2023)** |
| **NIH Terminates Many Research and Training Grants Supporting Trainees from UR Groups (2025)** |

### Timeline: Group D

Place these events in the order that they happened in history from earliest to most recent. If you don’t get them all right on the first try, feel free to use the Internet. Some dates have been provided to help.

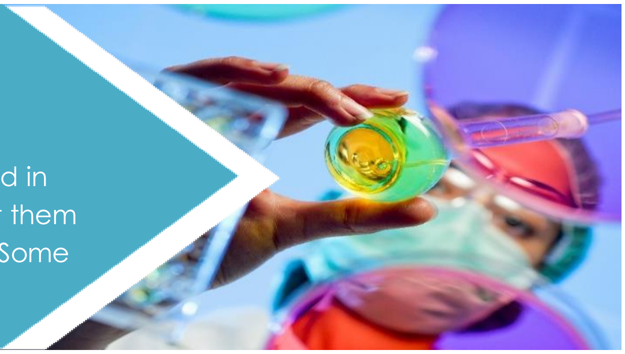

#### Group’s Events to Order

| | | |
| --- | --- | --- |
| **The University of North Carolina Opens (1789)**<br><br>UNC is founded as the first public university in the United States | **13th Amendment (1865)**<br><br>Amendment ends slavery and involuntary servitude, except as punishment for a crime | **Pauli Murray Hall**<br><br>UNC's Hamilton Hall is renamed after an African American scholar and civil rights activist |
| **Howard Lee**<br><br>First Black mayor of Chapel Hill, becoming first African American mayor elected in a predominantly white Southern town since Reconstruction | **NIH Terminates Many Research and Training Grants Supporting Trainees from UR Groups (2025)**<br><br>Specific terms were used to target and terminate funding intended to support social groups underrepresented in the sciences, such as specific racial/ethnic groups, individuals with disabilities, individuals from disadvantaged backgrounds, and women | **Students for Fair Admissions v UNC et al**<br><br>The Supreme Court finds that UNC has violated the equal protection clause of the 14th Amendment by including student race as a factor in admissions |
| **Eugenics Record Office Closes**<br><br>National public support for eugenics fell due to the atrocities committed by Nazi Germany | **Brown v. Board of Education**<br><br>The U.S. Supreme Court finds that """separate but equal""" is an unconstitutional doctrine and mandates that schools integrate | **Grutter v Bollinger**<br><br>The Supreme Court decides that educational institutions can consider race as a factor when admitting students |
| **Pauli Murray**<br><br>An African American scholar and civil rights activist, Murray was rejected from enrolling at UNC for a PhD in Sociology because of her race | | |

### Timeline: Group D

| First Attempt (from earliest to most recent) | Second Attempt (from earliest to most recent) |
| --- | --- |

### Timeline: Group D (Key)

Place these events in the order that they happened in history from earliest to most recent. If you don’t get them all right on the first try, feel free to use the Internet. Some dates have been provided to help.

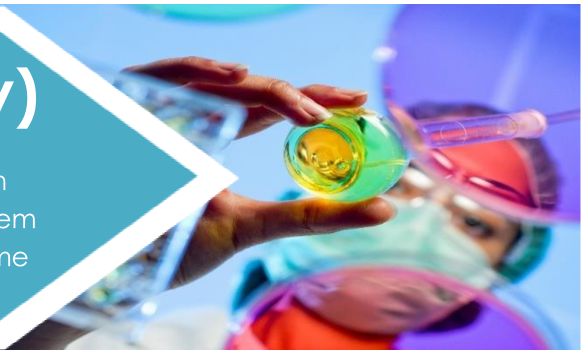

| Correct Timeline (from earliest to most recent) |
| --- |
| **The University of North Carolina Opens (1789)** |
| **13th Amendment (1865)** |
| **Pauli Murray (1938)** |
| **Eugenics Record Office Closes (1939)** |
| **Brown v. Board of Education (1954)** |
| **Howard Lee (1969)** |
| **Grutter v Bollinger (2003)** |
| **Pauli Murray Hall (2020)** |
| **Students for Fair Admissions v UNC et al (2022)** |
| **NIH Terminates Many Research and Training Grants Supporting Trainees from UR Groups (2025)** |

### Timeline: Group E

Place these events in the order that they happened in history from earliest to most recent. If you don’t get them all right on the first try, feel free to use the Internet. Some dates have been provided to help.

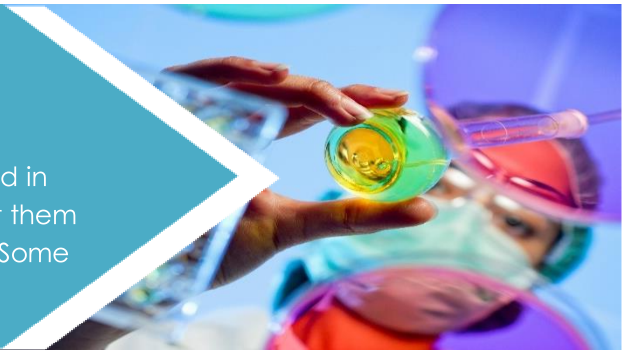

#### Group’s Events to Order

| | | |
|---|---|---|
| **The University of North Carolina Opens (1789)**<br><br>UNC is founded as the first public university in the United States | **13th Amendment (1865)**<br><br>Amendment ends slavery and involuntary servitude, except as punishment for a crime | **McKissick v Carmichael**<br><br>Floyd McKissick, a Black man, is the plaintiff in a case that results in the desegregation of UNC Law School |
| **The Bell Curve**<br><br>Richard J. Herrnstein and Charles Murray argue that racial and ethnic differences in IQ are partly genetic, a view that is discredited in research | **NIH Terminates Many Research and Training Grants Supporting Trainees from UR Groups (2025)**<br><br>Specific terms were used to target and terminate funding intended to support social groups underrepresented in the sciences, such as specific racial/ethnic groups, individuals with disabilities, individuals from disadvantaged backgrounds, and women | **Human Genome Project Begins**<br><br>Scientists set a goal of mapping the human genome. Around 70% of the sequence is derived from a single male donor of Northern European descent. |
| **Samuel Cartwright's Biomedical Defense of Slavery**<br><br>Proposes a racial concept of disease stating that people of different races experience different diseases, which still can be seen in medicine and research today | **Eugenics Record Office Closes**<br><br>National public support for eugenics fell due to the atrocities committed by Nazi Germany | **Eugenics Record Office Established at Cold Spring Harbor**<br><br>The office "researched" socially undesirable traits of individuals based on their race, spurned by broader fears of racial mixing |
| **Human Genome Project Ends**<br><br>The project maps the human genome, finding that humans share 99.9% of their DNA and that there is no genetic basis for race | **Black Women and Orbiting the Earth**<br><br>Black women work at NASA as “computers” and calculate landing and orbit trajectories, as well as other engineering problems, helping the U.S. win the space race, putting men in orbit and breaking barriers | |

### Timeline: Group E

| First Attempt (from earliest to most recent) | Second Attempt (from earliest to most recent) |
| --- | --- |

### Timeline: Group E (Key)

Place these events in the order that they happened in history from earliest to most recent. If you don’t get them all right on the first try, feel free to use the Internet. Some dates have been provided to help.

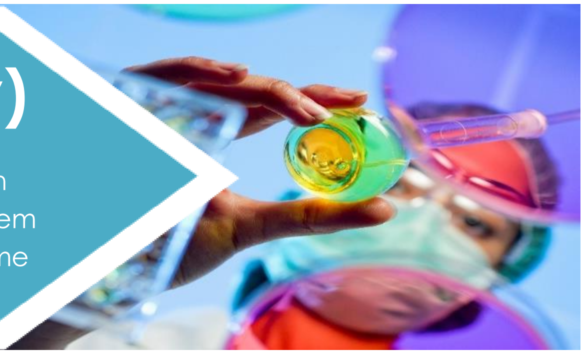

| Correct Timeline (from earliest to most recent) |
| --- |
| The University of North Carolina Opens (1789) |
| Samuel Cartwright's Biomedical Defense of Slavery (1851) |
| 13th Amendment (1865) |
| Eugenics Record Office Established at Cold Spring Harbor (1910) |
| Eugenics Record Office Closes (1939) |
| McKissick v Carmichael (1951) |
| Black Women and Orbiting the Earth (1962) |
| Human Genome Project Begins (1990) |
| The Bell Curve (1994) |
| Human Genome Project Ends (2003) |
| NIH Terminates Many Research and Training Grants Supporting Trainees from UR Groups (2025) |

### Timeline: Group F

Place these events in the order that they happened in history from earliest to most recent. If you don’t get them all right on the first try, feel free to use the Internet. Some dates have been provided to help.

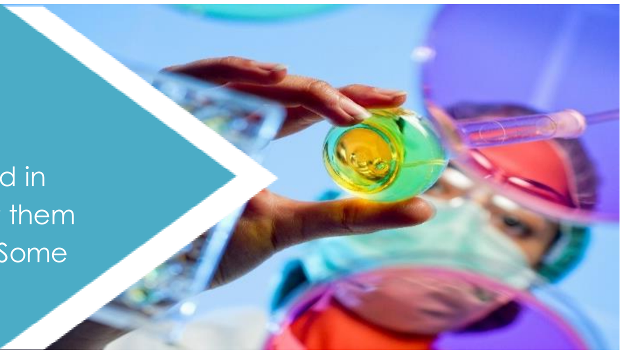

#### Group’s Events to Order

| | | |
|---|---|---|
| **The University of North Carolina Opens (1789)**<br><br>UNC is founded as the first public university in the United States | **13th Amendment (1865)**<br><br>Amendment ends slavery and involuntary servitude, except as punishment for a crime | **Loving v Virginia**<br><br>The Supreme Court finds that bans on interracial marriage are unconstitutional and allows for interracial marriage nationally |
| **Eugenics Record Office Closes**<br><br>National public support for eugenics fell due to the atrocities committed by Nazi Germany | **NIH Terminates Many Research and Training Grants Supporting Trainees from UR Groups (2025)**<br><br>Specific terms were used to target and terminate funding intended to support social groups underrepresented in the sciences, such as specific racial/ethnic groups, individuals with disabilities, individuals from disadvantaged backgrounds, and women | **Civil Rights Act**<br><br>Congress prohibits discrimination on the basis of race, color, religion, national origin, or sex |
| **Prop 209 Passes**<br><br>California is the first state to pass legislation that prohibits state government institutions (including public education) from considering race, ethnicity, or sex | **Bio-Underclass**<br><br>Newspapers being to print sensationalizing news stories warning of a bio-underclass due to drug use during pregnancy, most focused on Black mothers | **Legal Definitions of White**<br><br>The US Court of Appeals in Massachusetts ruled that Armenians, often classified as Asiatic Turks, were legally white |
| **Oscar Diggs**<br><br>First African American to be awarded an MD from UNC | | |

### Timeline: Group F

| First Attempt (from earliest to most recent) | Second Attempt (from earliest to most recent) |
| --- | --- |

### Timeline: Group F (Key)

Place these events in the order that they happened in history from earliest to most recent. If you don’t get them all right on the first try, feel free to use the Internet. Some dates have been provided to help.

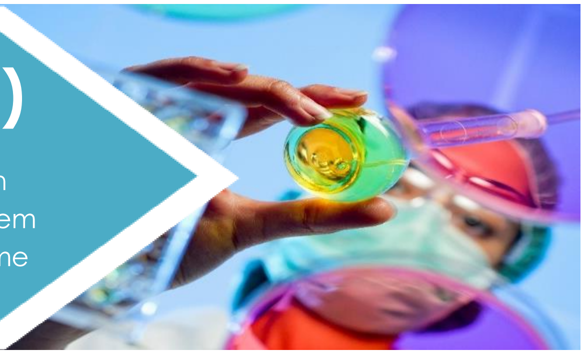

| Correct Timeline (from earliest to most recent) |
| --- |
| **The University of North Carolina Opens (1789)** |
| **13th Amendment (1865)** |
| **Legal Definitions of White (1909)** |
| **Eugenics Record Office Closes (1939)** |
| **Oscar Diggs (1955)** |
| **Civil Rights Act (1964)** |
| **Loving v Virginia (1967)** |
| **Bio-Underclass (1989)** |
| **Prop 209 Passes (1996)** |
| **NIH Terminates Many Research and Training Grants Supporting Trainees from UR Groups (2025)** |

### Module 1: Analyzing Article Abstracts

After a mini-lecture about race, ethnicity, and genetic ancestry, students were provided with the abstract from a published study. They analyzed the content of the abstracts for how they used those concepts.

The abstracts came from these publications:

- Fergus, K.B., Heise, R.S., Madlensky, L. et al. Integrating breast cancer polygenic risk scores at scale in the WISDOM Study: a national randomized personalized screening trial. Genome Med 17, 97 (2025). https://doi.org/10.1186/s13073-025-01524-7
- Micah R. Hysong, Megan M. Shuey, Jennifer E. Huffman, Paul Auer, Alexander Reiner, Laura M. Raffield; Characterization of the phenotypic consequences of the Duffy-null genotype. Blood Adv 2025; 9 (6): 1452–1462. doi: https://doi.org/10.1182/bloodadvances.2024014399
- Hsin-Fang Wu, Nadya Hristeva, Jae Chang, Xiaorong Liang, Ruina Li, Lynda Frassetto, Leslie Z. Benet. Rosuvastatin Pharmacokinetics in Asian and White Subjects Wild Type for Both OATP1B1 and BCRP Under Control and Inhibited Conditions. Journal of Pharmaceutical Sciences 2017; 106(9): 2751-2757. https://doi.org/10.1016/j.xphs.2017.03.027.
- Rubin-Miller L, Alban C, Artiga S, Sullivan S. COVID-19 Racial Disparities in Testing, Infection, Hospitalization, and Death: Analysis of Epic Patient Data. San Francisco, CA, USA. KFF 2020. https://www.kff.org/covid-19/covid-19-racial-disparities-testing-infection-hospitalization-death-analysis-epic-patient-data/#7431de5f-e573-491a-bf1e-dfa8961cdafd

Discussion questions

- Is the use of race and ethnicity appropriate or inappropriate in this study and for what reasons?
- If race and ethnicity are to be included, what is the purpose for using them? How do these constructs relate to other factors that influence health?
  - Ex. Would collecting race and ethnicity data help evaluate if sampling was effective for the population of interest?
- What are potential limitations or consequences of using, or not using, race and ethnicity in this study?

### Module 2: Jigsaw Activity

In preparation for the Module 2 class, students were pre-assigned one of the following article summaries to read along with the discussion questions. In class, they first met with a group of students who all read the same article summary for a 20-minute discussion. Next, they changed to groups in which each student read a different article summary. In their second groups, students summarized their first group’s discussion of the article for about 3 minutes, and then they had a 10-minute discussion to connect the articles.

#### Jigsaw Discussion | Article 1

Johnson MDL. mSphere of influence: hiring of underrepresented minority assistant professors in medical school basic science departments has a long way to go. *mSphere4*. 2019. doi: 10.1128/msphere.00599-19.

##### Article Summary

Dr. Michael Johnson, PhD, is an alumnus of the Biochemistry & Biophysics PhD program at UNC-Chapel Hill and currently an associate professor at the University of Arizona College of Medicine. In this commentary, Dr. Johnson provides perspectives on the article “Decoupling of the minority PhD talent pool and assistant professor hiring in medical school basic science departments in the US,” which addresses the major obstacles for improving faculty diversity in medical school basic science departments. When examining the time period between 1980 and 2013, the number of Black, Latinx, and Indigenous people receiving PhDs in the biomedical sciences increased nine-fold. However, despite an exponential increase in graduation rates at the PhD level, there has been no significant increase in the number of assistant professor hires from these same racial and ethnic groups. In fact, there appears to be a decreasing trend in hiring of faculty of these identities during the same time period (see Figure 1). In fact, based on the current rate of faculty hires from historically excluded races/ethnicities, it’s predicted that even by 2080 significant changes in faculty hiring would not have occurred. Therefore, increasing the pool of PhD graduates from a wider range of races/ethnicities is not sufficient on its own to increase representation among faculty from many different identities. Increasing the number of PhDs from historically excluded groups will not lead to increased representation at the faculty level if ineffective education and hiring practices continue.

One major barrier occurs during postdoctoral training. Many have described the problem as a “leaky pipeline” (i.e. Black, Latinx, and Indigenous postdocs just “happen” to “leak out” of the academic pipeline). However, Dr. Johnson challenges this and offers an alternative view: many postdoc training environments increasingly benefit scientists from certain races/ethnicities, in the same way that an enzyme is evolutionarily fit for a particular substrate. *“The size of the URM [underrepresented minorities] pool is large, but the chosen are few. Even with a leaky pipeline, turning up the pressure should work, but like the analogy, it clearly does not. Perhaps a better analogy is an active transporter which allows for people to become assistant professors and that either URMs are not the preferred substrate or they do not have the correct counter ion to make it through.”*

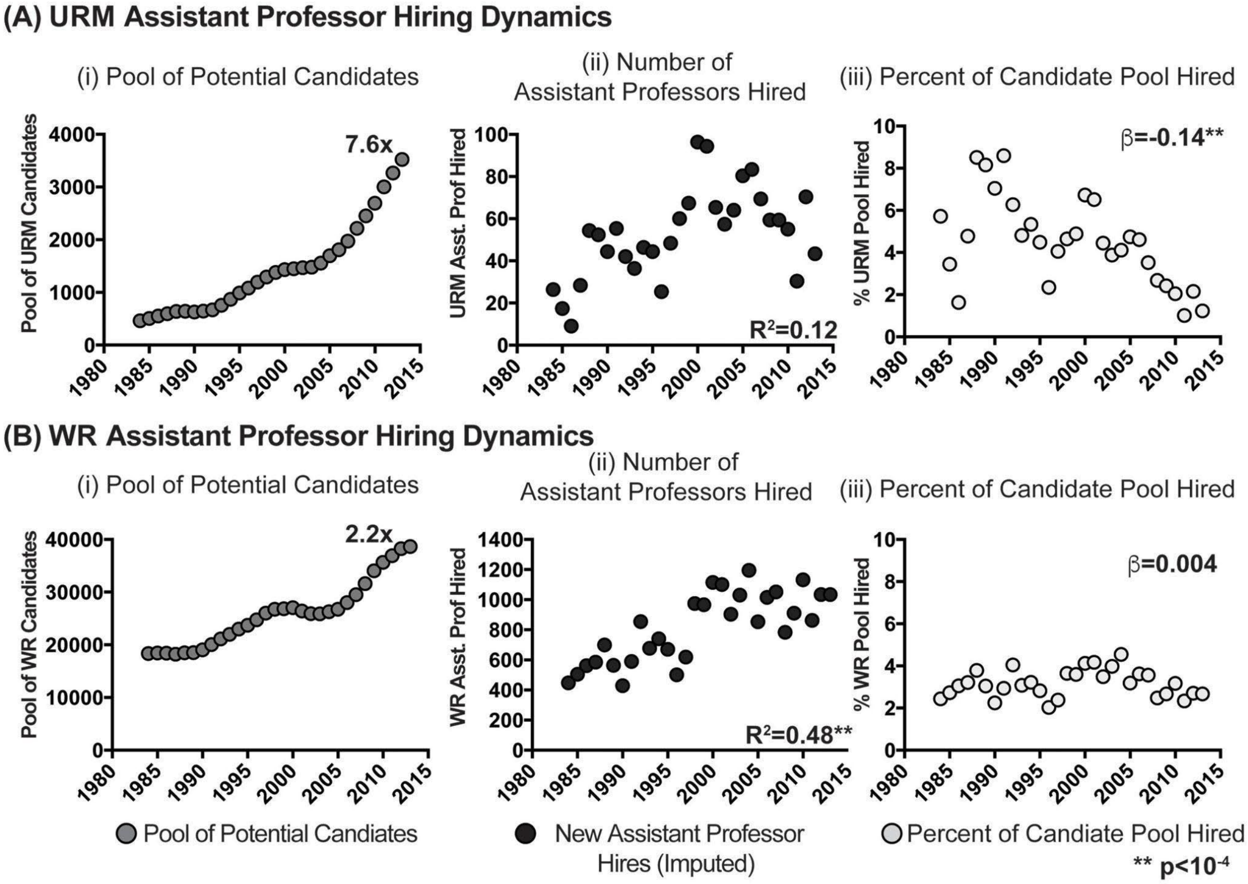

**Figure 1 from *Gibbs, et al*. Candidate pool size, hiring, and utilization of URM (underrepresented minorities; U.S. citizen and permanent resident Black, Latinx, and Indigenous people) and WR (well-represented; white, Asian, and international) assistant professors in basic biomedical science departments.** Scatter plots showing the (i) pool of potential candidates for assistant professor positions, (ii) annual number of assistant professors hired, and (iii) percentage of the potential candidate pool hired annually for scientists from (A) URM and (B) WR backgrounds. R2 values in panels A (ii) and B(ii) are derived from correlating the number of URM or WR assistant professors hired with the size of their respective pool of potential candidates. β in panels A (iii) and B (iii) reflect the yearly percentage change in the fraction of the pools of URM and WR scientists hired into assistant professor positions. Asterisks represent significant values ($p < 10^{-4}$).

#### Discussion Questions

1. What are the two most important points that this case informs us about? Do you agree or disagree, and why?
2. One of the common responses to the racial and ethnic disparities in faculty hires is, “It just takes time…eventually, the percentage of underrepresented minorities in the population will reflect the number of URM PhDs, and that number will be reflected in the number of URM professors.” Based on data presented here, why is this statement false? Reflect on why this proposed solution can hinder progress in faculty hiring.
3. What are the policies and systems in academia that contribute to racial disparities in faculty hiring?

### Jigsaw Discussion | Article 2

Hammad NM, Leung CW. Food insecurity among graduate students and postdoctoral trainees. *JAMA Netw Open*. 2024;7(2):32356894. doi: 10.1001/jamanetworkopen.2023.56894

#### Article Summary

Food insecurity on college campuses has emerged as an urgent public health priority; however, there has been a lack of studies focused on graduate students or postdoctoral trainees, particularly those enrolled at private academic institutions. In this cross-sectional survey study, a survey on food insecurity was sent to graduate students and postdoctoral trainees at three schools at Harvard University. The study assessed food insecurity using the US Household Food Security Survey Module. Food insecurity also encompassed low and very low food security.

This study included 1,745 participants: 1,287 were graduate students and 458 were postdoctoral trainees. The median age of all respondents was 29.0 (IQR, 7.0) years. Among all respondents, 280 (16.0%) experienced marginal food security, 177 (10.1%) experienced low food security, and 105 (6.0%) experienced very low food security. For comparison, the prevalence of food insecurity in 2022 was 12.8% in the US and 8.5% in the commonwealth of Massachusetts.

| Factor | Odds ratio (95% CI) (n = 1,287) |
| --- | --- |
| Race and ethnicity | |
| Asian | 1.06 (1.01-1.11) |
| White | 1 [Reference] |
| Other | 1.07 (1.02-1.13) |
| Receipt of financial aid | |
| Yes | 1.09 (1.05-1.13) |
| No | 1 [Reference] |
| Housing instability | |
| Yes | 1.53 (1.45-1.61) |
| No | 1 [Reference] |

**Table 2 from *Hammad and Leung*. Factors Associated with Food Insecurity Among Graduate Students.** Odds ratios compare the likelihood of two events occurring (ex. an odds ratio of 1.10 means that one event is 10% more likely to occur than the “reference” event). In this study, “Other” race is stated to include American Indian or Alaskan Native, Black or African American, Hispanic, Middle Eastern or North African, Native Hawaiian or Other Pacific Islander, and More than One Race/Ethnicity.

#### Discussion Questions

1. What are the two most important points that this case informs us about? Do you agree or disagree, and why?
2. How do you think the financial pressures of graduate school shape the biomedical science workforce?
3. What resources are you aware of at UNC and the broader community that are available for graduate students dealing with food insecurity?

### Jigsaw Discussion | Article 3

Hagan AK, Pollet RM, Libertucci J. Suggestions for improving invited speaker diversity to reflect trainee diversity. *J Microbiol Biol Educ*. 2020;21(1). doi: 10.1128/jmbe.v21i1.2105.

#### Article Summary

Increasing the participation of invited speakers from a wide range of backgrounds can potentially increase a sense of belonging for trainees, as well as reduce feelings of imposter syndrome and promote the retention of students within graduate training programs. This is especially true when departmental faculty do not reflect the same social identities as graduate students within the training program. Researchers in the University of Michigan’s Department of Microbiology and Immunology reviewed the demographics (race and binary gender) of speakers invited to their weekly seminar series over a 5-year period (Fall 2014 to Spring 2019). They compared this to demographics of their departmental faculty and trainees. In this study, 142 invited speakers were assigned as male/female and categorized into one of the following broad racial groups:

- Caucasian: Middle Eastern, Europeans, and Russians
- HURM (Historically Underrepresented Minorities): African-American, Indigenous American, Alaskan/Hawaiian Native, Latinx/Hispanic
- NCNH (Non-Caucasian/Non-HURM): Asian/Asian-American, African immigrants

Note: these groupings do not provide a comprehensive picture of the intersectional identities of invited speakers or members of the department.

Figure 1 below shows that the percent of invited speakers from HURM groups (8.5%) does not match the percent of HURM trainees (11%). Additionally, while more than half the trainees are women, only 38.7% of the speakers were women. NCNH trainees make up 34% of the department but only 10.5% of invited speakers.

As a result, the authors suggest that departments:

- Request trainee input on invited speaker selection
- Utilize large membership directories of scientists, such as from societies like SACNAS, ABRCMS, AISES, etc. to help identify potential new speakers
- Invite speakers from outside the department’s discipline or from outside research-intensive institutions

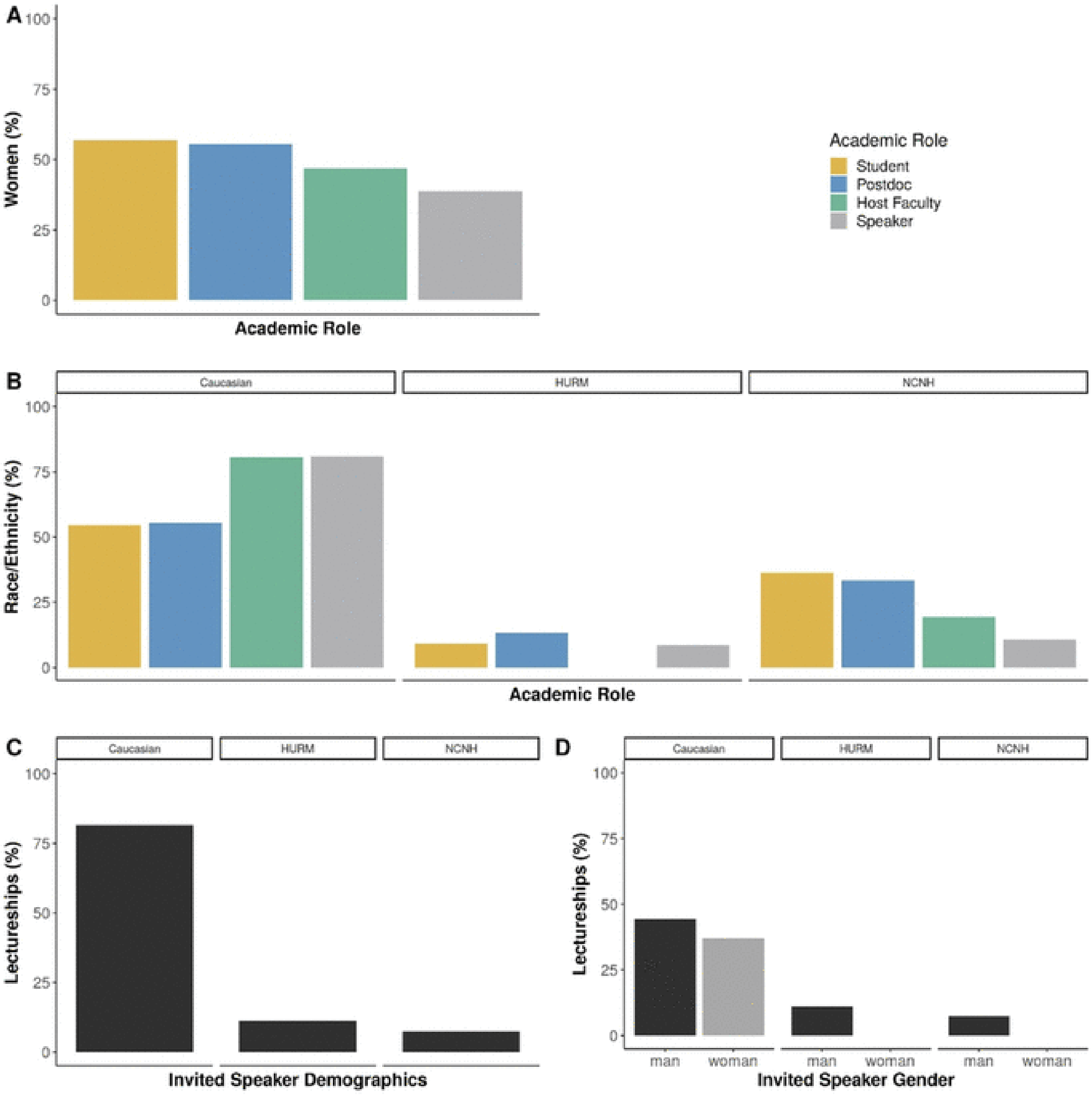

**Figure 1 from Hagan, *et al*.** The demographics of invited speakers, hosting faculty, and trainees. A) The proportion of women in each academic role. B) The proportion of each academic role represented by each race/ethnicity. C-D) The percentages of seminars awarded to individuals who are Caucasian, HURM, or NCNH.

#### Discussion Questions

1. What are the two most important points that this case informs us about? Do you agree or disagree?
2. In the past year, how much have the following factors impacted your decision to attend a seminar?

   a. The topic is directly relevant to my research.
   b. The speaker looks like me/has a similar background as me.
   c. Consider how frequently both are true and how it makes you feel.

3. How would you feel if speakers were selected from one of the following groups? Would you be more or less excited to attend the seminar?
   a. Postdocs/early-career faculty
   b. Industry scientists
   c. Faculty from predominantly teaching universities
   d. Elite or Public Ivy institutions

4. Imagine you are invited to join a committee for planning next year’s invited seminar schedule. Would you expect to encounter any obstacles when trying to include more scientists from the groups described in question 3? What obstacles would you expect to encounter, if any, in this committee service?

### Jigsaw Discussion | Article 4

Jimenez MF, Laverty TM, Bombaci SP, et al. Underrepresented faculty play a disproportionate role in advancing diversity and inclusion. *Nat Ecol Evol*. 2019;3:1030-1033. doi: 10.1038/s41559-019-0911-5

#### Article Summary

Faculty impact the advancement of scientists within their fields because of their roles in hiring, training and mentoring. However, when it involves ensuring success in STEM for people of all identities, these tasks are disproportionately placed on underrepresented faculty (the minority tax). This study explores barriers that prevent more broad faculty engagement in these activities, which include serving on committees, organizing and attending workshops, and recruiting students and faculty. Ecology researchers at Colorado State University conducted an online survey of faculty (n=469) associated with ecology and evolutionary biology doctoral programs in the United States, which showed that faculty who were non-white, non-male, and first-generation-college graduates contributed the most to these additional roles in student support efforts (see Figure 1 below). Based on these findings, the authors suggest that institutions should place greater value on compensating faculty who overperform in these areas of “service” to the university. For faculty, one important form of compensation is promotion to full tenure. Therefore, the article proposes incorporating measurements of these service efforts into tenure evaluations, to confirm the value of these activities.

Also access the original article and examine Figure 1.

#### Discussion Questions

1. What are the two most important points that this case informs us about? Do you agree or disagree, and why?
2. In the above study, when asked what limits their engagement in student support and outreach activities, many faculty reported “insufficient time and funding.” How does this agree/disagree with information available about disparities in NIH funding? Feel free to share any other information that agrees/disagrees.
3. Discuss what you understand about the importance of tenure and how tenure is awarded for faculty. Consider whether it is appropriate to include faculty contributions to service as part of their evaluation criteria for earning tenured positions.

### Jigsaw Discussion | Article 5

Tamir T. Being neurodivergent in academia: working with my brain and not against it. *eLife*. 2023;12:e95068. doi: 10.7554/eLife.95068

#### Article Summary

Dr. Tigist Tamir, an assistant professor at the University of North Carolina at Chapel Hill, is one of many scientists who have learned to navigate the unique challenges of being neurodivergent. Neurodiversity refers to the various ways individuals experience and interact with the world. People who exhibit a range of neurodiverse traits and behaviors have distinct strengths and challenges.

Dr. Tamir explains how her experience with attention deficit hyperactivity disorder (ADHD) has enabled her to excel in scientific research.

“Staring for hours through the confocal microscope, I felt nothing but utter joy. Research offered the constant novelty I had craved in lecture halls, each failed experiment an exciting intellectual puzzle. In the lab, my non-linear thinking process, my ability to hyperfocus, my need for novelty were assets and not flaws.”

However, ADHD also presents significant challenges, such as difficulties with organization and task management, chronic burnout, and depression. To manage the unique challenges of ADHD, Dr. Tamir has implemented several tools and strategies. These include participating in peer support groups, adopting new time management techniques that match her energy levels throughout the day, developing a consistent routine, and prioritizing rest. This article reflects the realities of many neurodivergent scientists (particularly those with multiple minoritized identities) and highlights the need to implement individualized strategies to support people across the neurodiversity spectrum.

#### Discussion Questions

1. What are the two most important points that this case informs us about? Do you agree or disagree, and why?
2. How might the culture/expectations of academic and research environment impact neurodivergent scientists?
3. Discuss ways in which the academic research environment can be improved to support researchers across the neurodivergent spectrum? Include interventions that could be incorporated at the institutional, departmental, and/or individual laboratory level.

### Jigsaw Discussion | Article 6

Shivaram D. Southeast Asians are underrepresented in STEM. The label 'Asian' boxes them out more. *National Public Radio*, December 12, 2021. https://www.npr.org/2021/12/12/1054933519/southeast-asian-representation-science. Accessed June 25, 2026.

#### Article Summary

In order to advance scientific progress and successful outcomes in STEM, granting agencies, such as the National Institute of Health (NIH), National Science Foundation (NSF), and Howard Hughes Medical Institute (HHMI), have previously awarded fellowships that are designed to increase participation, retention, and career success for early career scientists belonging to historically excluded groups. This includes identities such as Black or African American, Hispanic or Latino, American Indian or Alaska Native, Native Hawaiian and other Pacific Islanders.

Asian-Americans have not been considered an underrepresented group in STEM by US federal agencies, but the educational experiences of different sub-groups within this category can vary greatly. Aggregating the data by just one Asian-American label masks these statistics, as shown below:

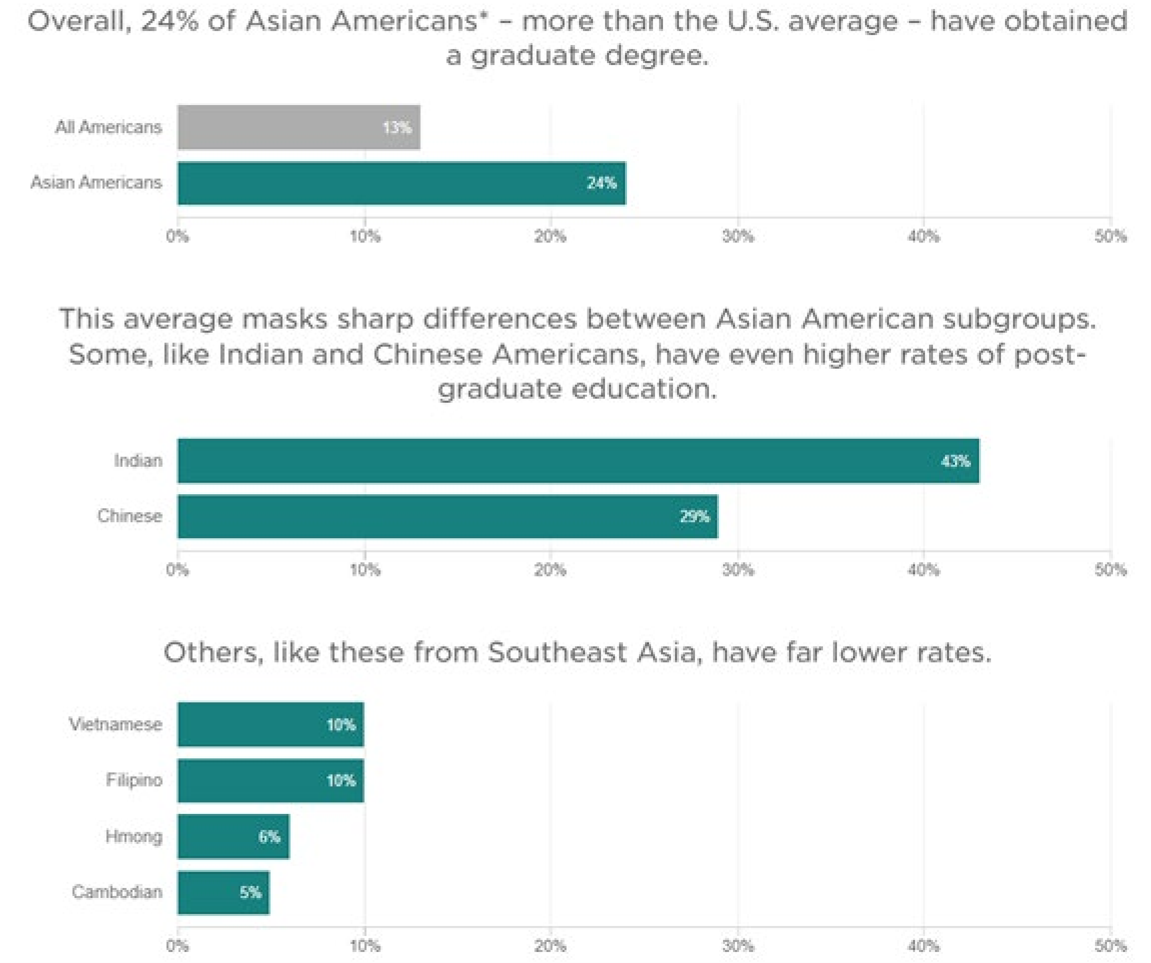

Aggregating ethnic data denies Southeast Asian-Americans their status as underrepresented in STEM and blocks the development of support resources. In 2021, this spurred a conversation about the HHMI Gilliam fellowship, as documented in the personal accounts of two graduate students.

- Kao Lee Yang is Hmong-American and was nominated by her university for the HHMI Gilliam Fellowship, but HHMI denied her eligibility. Yang said she was “blindsided” by this decision and responded: “I was dumbfounded. I did wonder how HHMI came to that determination when I have had such a hard time finding other Hmong American scientists and scientific spaces.”
- Brittany Boribong is Laotian-American and had a similar experience when she was nominated for the Gilliam Fellowship and was also denied due to eligibility. Boribong, the daughter of refugees and a first-generation college student, responded with feeling “like she was taking up an opportunity from someone else.” She also shared similar feelings of shock by HHMI’s underrepresented criteria: "I

just look around the room and it's like, where are the other Lao scientists? If I'm not considered a minority, then where are we?"

#### Discussion Questions

1. What are the two most important points that this case informs us about? Do you agree or disagree, and why?
2. In this article, are the definitions of underrepresented or historically marginalized groups used in a similar way to how you have seen them previously? Do you think definitions should be expanded?
3. According to the Department of Homeland Security’s Student and Exchange Visitor Program 2024 report, India accounts for the largest number of academic degree-seeking visas. Notably, there is a substantial gender imbalance in Indian visa holders, with approximately 62% issued to men and 38% to women. How might relying on broad race or national categories obscure intersectional patterns of underrepresentation, particularly along gender and socioeconomic lines?

### Jigsaw Discussion | Article 7

Davidson AO, McLaughlin JE, Layton RL, et al. Innovations in qualifying exams: toward student-centered doctoral training. *Front Educ*. 2024;9. doi: 10.3389/feduc.2024.1474572

#### Article Summary

The career paths of PhD scientists often deviate from their doctoral theses. As a result, the need to integrate student-centered career and professional development training is important to meet the needs of doctoral students. Qualifying exams (QEs) represent a significant milestone in progression toward graduation within most PhD Programs in the United States. These exams are commonly administered 2–3 years into a PhD program following the completion of coursework, with the primary objective of evaluating whether the candidate possesses the necessary knowledge and skills to progress with their dissertation research. To enhance the value of QEs and intentionally align them with the diverse career trajectories of our students, we explored the inclusion of student-centered assessments in a track with a Pharmaceutical Sciences PhD program. In this PhD program, one component of QEs is a series of monthly, written cumulative exams focused on recent scientific literature in the faculty and students’ discipline. To create a student-centered QE, the student and a faculty member collaborated to develop personalized assessments focused on career exploration and in alignment with individual student’s career goals. For example, “Faculty Member 1 met with students about 6 weeks before their exam to discuss their career aspirations.” Together, the faculty and student co-developed exam topics, based on their career goals (see Table 1).

**Table 1 from Davidson, *et al*.** Example alignment of QE topics with student career goals (supplied by Faculty Member 1).

| Student career aspirations | Pilot Model QE topic |
| --- | --- |
| Biotech leader of drug discovery | 5R analysis |
| Undergraduate professor | Develop a syllabus |
| Science communication and outreach | Built a website to facilitate use of scientific software |
| Entrepreneurism | Market analysis |
| Program manager in industry | Developed mentor training program |

Feedback was collected through surveys (n=8 PhD students), group discussions (n=5 PhD students) and faculty interviews (n=2). The student-centered Qualifying Exam “was perceived to be more aligned with student career aspirations and to have a high interest level and value for students without placing a substantial additional burden on participants. This suggests that it is a feasible mechanism for integrating student-centered assessment into QEs.”

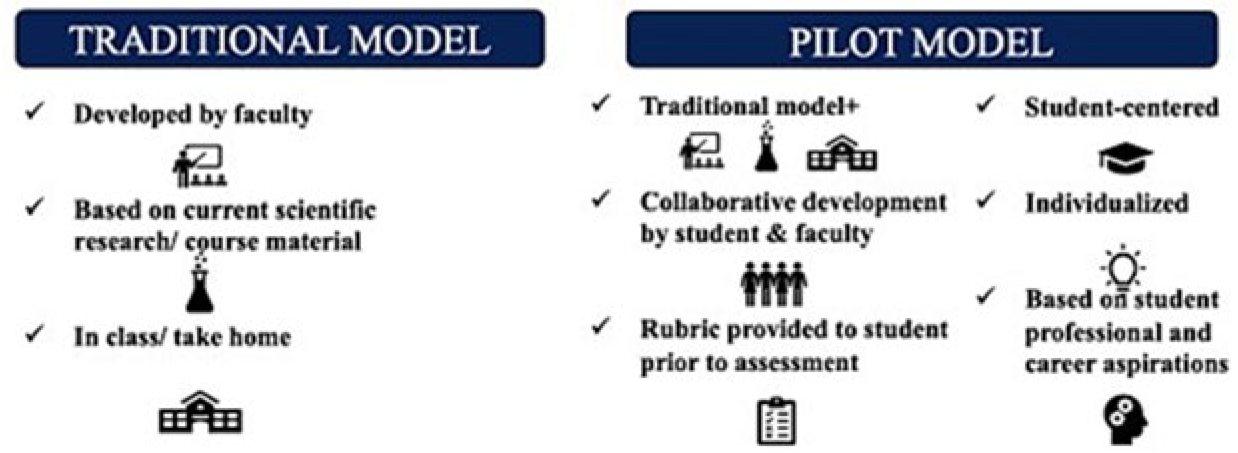

**Figure 1, modified from Davidson, *et al*.** Comparison between the traditional and student-centered QEs tested in this study.

#### Discussion Questions

1. What are the two most important points that this case informs us about? Do you agree or disagree, and why?
2. What do you currently know about the format of qualifying exams at UNC? In those cases, what are the main skills that are being assessed?
3. Could you suggest a few reasons why more personalized exam questions would benefit students with a variety of backgrounds and career aspirations?

### Jigsaw Discussion | Article 8

Tuma TT, Dolan EL. What makes a good match? predictors of quality mentorship among doctoral students. *CBE-Life Sciences Education*. 2024;23(2). doi: 10.1187/cbe.23-05-0070

#### Article Summary

**Research problem:** There is misalignment between STEM graduate training, students’ career interests, and the range of desirable jobs in the market. In addition, enrolled graduate students do not reflect the demographic distribution of the U.S. population. Effective mentorship provides a pathway to increase recruitment and retention in STEM careers.

**Summary of the study:** “Quality mentoring promotes graduate student success. Despite an abundance of practical advice, empirical evidence regarding how to match mentees and mentors to form quality mentoring relationships is lacking. Here, we examine the influence of variables theorized to predict mentorship support and quality in a national sample of 565 science doctoral students from 70 universities in 38 states.” Participants represented several types of institutions: 89.7% from R1 schools, 10.3% from R2, 69% from public universities, 31% private, and 10% from either a Hispanic-Serving Institution or a Historically Black College/University.

#### Discussion Questions

1. What are the two most important points that this case informs us about? Do you agree or disagree, and why?
2. **Before continuing to the next page, make a prediction:** How much do you expect each factor to influence mentoring relationships? Rate on scale of 1 (most important) to 5 (least important).
   a. Mentee capital: perceived potential for success (predicted by their mentor)
   b. Mentor and mentee demographics (i.e. race, gender)
   c. Mentor level of prestige & accomplishments
   d. Mentors displaying cultural awareness
   e. Mentors sharing similar attitudes, beliefs, values as mentees
   f. Professional rank of mentor (i.e. assistant professor, associate professor)
   g. Relationship initiation: how mentors are matched with mentees (i.e. direct admission, rotations)
3. **After reading the results below:** Which factors appear most important in developing high quality mentoring relationships? Were you surprised by any of the results?

**Table 4, adapted from Tuma and Dolan.** Effects of mentoring antecedents on mentorship quality. Standard Error of the Mean was used to examine the effects of hypothesized predictor variables on mentee reports of mentoring support (career and psychosocial) and relationship quality. To control the false discovery rate, the p values were corrected for multiple testing using the Benjamini–Hochberg procedure (see Methods). Significance is indicated with **bold font for $p < 0.005$**.

| Predictor | Career Support | Psychosocial Support | Relationship Quality |
| --- | --- | --- | --- |
| **Culturally aware mentoring** | **$p < 0.001$** | **$p < 0.001$** | **$p < 0.001$** |
| **Deep-level similarity** | **$p < 0.001$** | **$p < 0.001$** | **$p < 0.001$** |
| **Mentor rank** | $p = 0.16$ | $p = 0.55$ | $p = 0.35$ |
| **Mentee capital** | $p = 0.28$ | $p = 0.59$ | $p = 0.88$ |
| **Gender similarity** | $p = 0.21$ | $p = 0.36$ | $p = 0.66$ |
| **Racial & ethnic similarity** | $p = 0.24$ | $p = 0.06$ | $p = 0.01$ |
| **Relationship initiation** | $p = 0.04$ | $p = 0.67$ | $p = 0.93$ |

- Culturally aware mentoring = mentee’s rating of how their mentor’s behaviors reflected racial and ethnic cultural awareness
- Deep-level similarity = shared attitudes, perspectives, and values
- Mentor rank = assistant, associate, or full professor
- Mentee capital = self-ranking of social and economic status
- Relationship initiation = joined lab by direct admission, after rotations, or another scenario

### Jigsaw Discussion | Article Set 9

Cech EA, Waidzunas TJ. Systemic inequalities for LGBTQ professionals in STEM. *Sci Adv*. 2021;7(3):eabe0933. doi: 10.1126/sciadv.abe0933.

Baldwin-SoRelle C, McDonald DA. Experiences of LGBTQ+ graduate students in research-focused doctoral programs: a scoping review. *Front Educ*. 2024;9. doi: 10.3389/feduc.2024.1472113

#### Article Summary 1

Researchers have documented race and gender inequality in STEM for decades. Do lesbian, gay, bisexual, transgender, and queer (LGBTQ) professionals face parallel experiences of disadvantage in STEM? Using representative survey data from 21 STEM professional societies (N sample = 25,324; N LGBTQ = 1006), Cech, et al, presents multidimensional and methodologically robust documentation of 5 dimensions of LGBTQ inequality in STEM. Controlling for variation by demographic, discipline, and job factors, LGBTQ STEM professionals were more likely to experience career limitations, harassment, and professional devaluation than their non-LGBTQ peers. They also reported more frequent health difficulties and were more likely to intend to leave STEM. These trends were similar across STEM disciplines and employment sectors. We found no differences by LGBTQ status in education level, work effort, or job commitment. These findings reveal LGBTQ status as a clear axis of inequality in STEM and motivate further research into the mechanisms producing such outcomes.

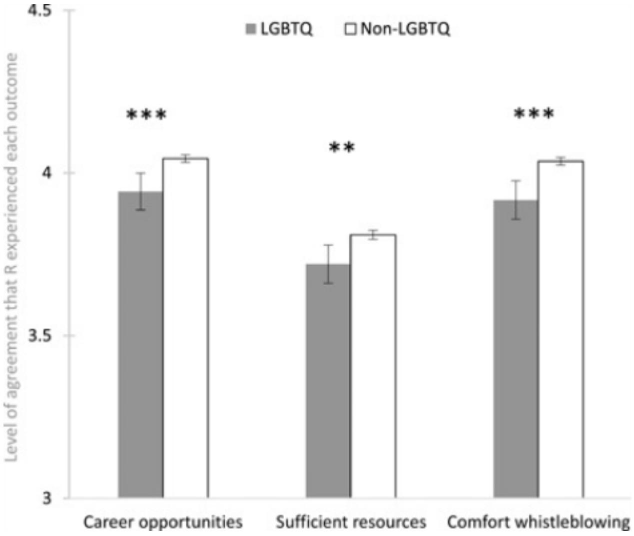

**Fig. 1 from Cech, et al.** Career opportunities and resources.

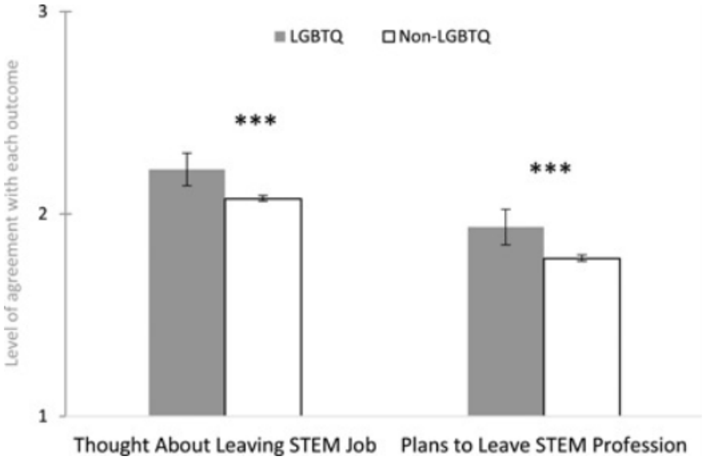

**Fig. 6 from Cech, et al.** Intentions to leave STEM.

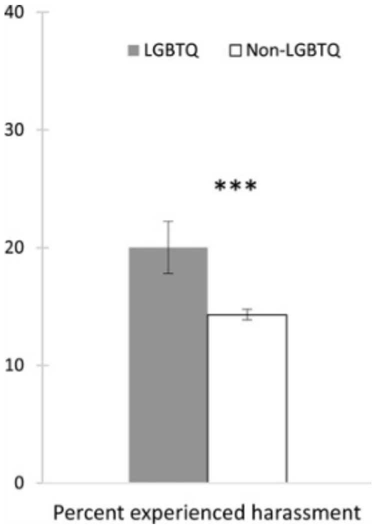

**Fig. 4 from Cech, et al.** Percent experiencing harassment.

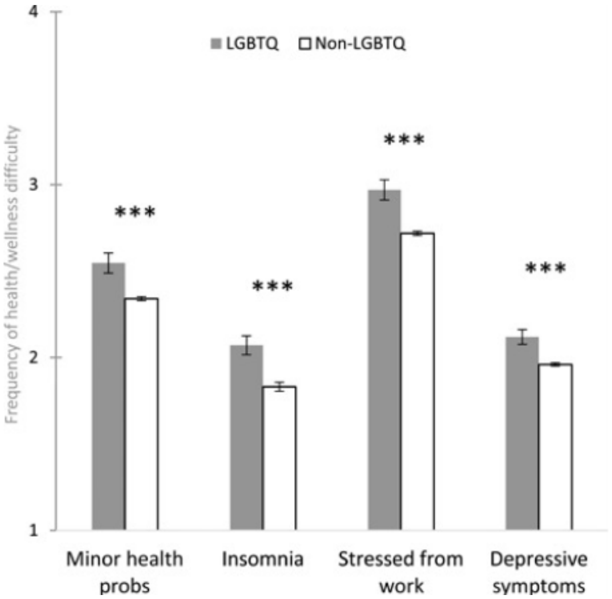

**Fig. 5 from Cech, et al.** Health and wellness difficulties.

#### Article Summary 2

Many consider the highest quality of research in graduate education to be intervention studies, examining how a new workshop, course, etc. impacts student learning or other outcomes. Only 4 of the texts in this scoping review (5%) were intervention studies. The methodology used most across the texts (in 41%) was personal reflection and opinion in which LGBTQ+ authors recalled their individual experiences in their doctoral programs.

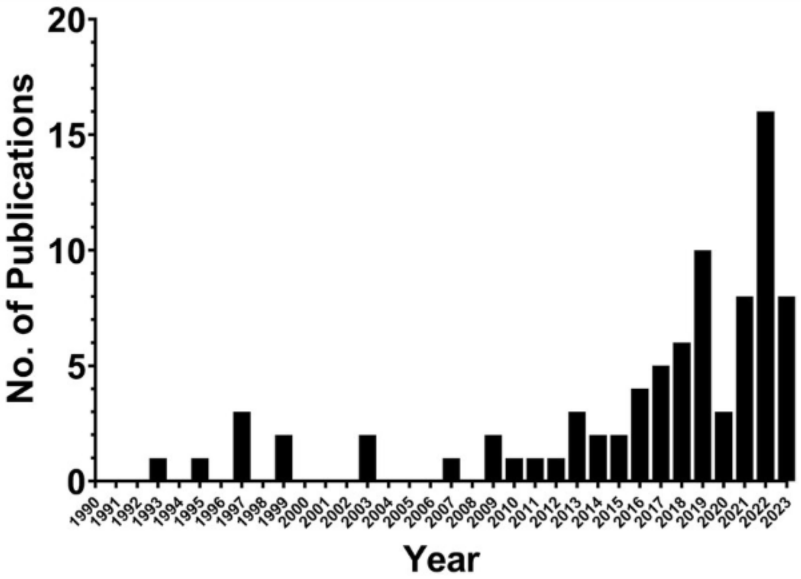

**Figure 2 from Baldwin-SoRelle and McDonald.** Publication frequency of articles about doctoral students with LGBTQ+ identities. Over 50% were published during or after 2019.

Interestingly, gay men and lesbian women attain high school diplomas, bachelor’s degrees, PhDs, and professional degrees at rates higher than their straight peers, but they don’t always receive the same financial benefit of these degrees (Mittleman 2022).

Philanthropic funding for educational research with LGBTQ+ individuals increased steadily between 2011 and 2022, but has since fallen. The NIH issued a Dear Colleague Letter in 2024 to invite more grant applications in support of LGBTQ+ populations, but that effort has been terminated.

#### Discussion Questions

1. What are the two most important points that these two cases inform us about? Do you agree or disagree, and why?

2. How might the data from Cech and Waidzunas (first study) vary across institutions? What may contribute to an institution that has lower disparities between these groups?

3. How does funding shape how people of specific social identity groups are viewed?
